# Novel reporter assay for LINE-1-mediated *trans*-mobilization of exogenous polyadenylated RNAs

**DOI:** 10.64898/2026.11.26.769583

**Authors:** Qi Liu, Liaoliao Gao, Liguo Zhang, Ziyu Zhou, Yanshu Shi, Tanja Kearns, Yannick Schmitz, Xinlei Gao, Yizhe Wu, Yi Liu, Gerald G. Schumann, Rudolf Jaenisch

## Abstract

LINE-1 (L1) activity can drive human diseases by causing insertional mutagenesis, genomic instability, chronic inflammation and aberrant gene expression. The episome-based L1 retrotransposition reporter assay has been developed as a powerful tool to discover functional mobile elements, define core replication mechanisms and identify cellular control mechanisms. To increase the number of rare L1-mediated *trans*-mobilization events, such as those derived from viral RNAs, we established a novel, RNA transfection-based reporter system in cultured cells that complements the episome-based reporter system and enables direct assaying retrotransposition of transfected polyA RNAs. Here we compare retrotransposition of L1, SARS-CoV-2 nucleocapsid (NC), GFP, and human β-globin mRNA as well as *Alu* and SVA RNA. All tested RNAs were retrotransposed by L1 proteins *in trans* through target-site primed reverse transcription in cultured L1-overexpressing cells. The 3’UTR of SARS-CoV-2 RNA enhanced *in trans* retrotransposition of all tested RNA species, suggesting that RNA sequence context affects L1-mediated retrotransposition efficiency. We identified a candidate stem-like motif within the 3’UTR whose deletion abolished retrotransposition enhancement. We also demonstrate that transfected RNA can be *trans*-mobilized in non-transgenic cells with elevated endogenous L1 expression levels. Our transfected RNA-based reporter assay provides an efficient alternative tool for studying L1-mediated *trans* mobilization of RNAs.

## Introduction

Non-LTR retrotransposons in human include the families of long interspersed nuclear element-1 (LINE-1/L1), short interspersed nuclear elements (SINEs) and SINE-VNTR-*Alu* (SVA) retrotransposons, and represent the only group of transposable elements (TEs) that is currently mobilized in the human genome^1^. The L1 subfamily is the only autonomous group of human non-LTR retrotransposons because members of this subfamily encode proteins that are essential for their own mobilization. The human reference genome is harboring about 80–100 retrotransposition-competent L1 elements^2^ coding for functional L1 proteins L1-ORF1p and L1-ORF2p that can act both *in cis*^3^ on its own mRNA molecules and *in trans* on RNAs encoded by non-autonomous *Alu*^4^ and *SVA*^5,6^ retrotransposons or mRNAs derived from genes transcribed by RNA polymerase II which leads to processed pseudogene formation^7^. Non-LTR retrotransposons propagate throughout the genome via an RNA intermediate involving a ‘copy-&-paste’ mechanism where the expressed retrotransposon RNA is reverse transcribed, and the resulting cDNA is integrated into the host genome as a *de novo* insertion^8,9^. The underlying molecular mechanism is termed ‘target-primed reverse transcription’ (TPRT) and leads to *de novo* insertions characterized by hallmarks of L1-mediated retrotransposition such as i) flanking target site duplications (TSDs), ii) a polyA-tract at the 3’end, and iii) a consensus target sequence (usually 5’-TTTT/AA-3’) at the integration site^10^.

Human germline retrotransposition events cause insertions that are polymorphic in the human population^11^, which can contribute to heritable genetic disorders^12^, and were estimated for functional L1, Alu and SVA retrotransposons as one retrotransposition event in 40 to 63 births^13^. In contrast, only one heritable *de novo* gene retrocopy (processed pseudogene) insertion was detected in every 6,256 births^14^. These findings suggest that in cells passing on genetic information to the next generation, the expressed L1 protein machinery uses its own mRNA about 100-fold more frequently as substrate for retrotransposition than protein-coding Pol II mRNA. L1 expression and subsequent reverse transcription can contribute to DNA damage^15,16^ and lead to cDNA generation and accumulation, which can induce an interferon response^15,17–19^. Activation of endogenous L1 expression has been shown to occur as a consequence of aging, is linked to age-associated (sterile) inflammation and cancer and can result from viral infection and other physiological insults^19–24^.

A major breakthrough in elucidating the mechanisms and consequences of L1-mediated retrotransposition was the development of the episomal plasmid-based cultured cell retrotransposition reporter assay about 30 years ago because it allowed the experimental study of L1 retrotransposition in ‘real time’^25^. The rationale of the assay built upon experimental strategies to examine retrotransposon mobility in yeast and mammalian cells^26–29^. This assay is based on a reporter cassette that was introduced into the L1 3’UTR in the opposite orientation of the L1 transcript^25^. This cassette consists of a reporter gene (e.g. coding for neomycin phosphotransferase) equipped with a heterologous promoter and polyadenylation signal. The reporter gene is interrupted by an intron that is in the same orientation as the L1 transcript. Thus, the reporter gene can only be expressed upon transcription of L1, proper splicing and removal of the intron from the reporter cassette, and reverse transcription of the L1 RNA to introduce a new L1 copy and the spliced reporter cassette into the genome^25^. Once integrated into the genome, cells harboring new retrotransposition events that are marked with an intact reporter gene can be identified by either selecting or screening for reporter gene expression. The number of colonies or cells expressing the reporter genes allows the quantification of the L1 retrotransposition efficiency. Alternative reporter cassettes used are for example the blasticidin-S-resistance reporter cassette (*mblastI*) and the enhanced green fluorescent protein reporter cassette (*mEGFPI*)^30,31^. The episome-based L1 retrotransposition reporter assay has been used in cultured cells of multiple human and other mammalian cell lines to study multiple aspects of L1 biology, such as i) molecular processes of retrotransposition *in cis* and *trans*, ii) sequence structures of *de novo* retrotransposon insertions, iii) identification of functional L1 *de novo* insertions and host factors involved in L1 retrotransposition, iv) regulation of L1 expression and retrotransposition, as well as v) generation and application of animal models for physiological studies^32,33^.

Despite the major accomplishments of the episome-based reporter assays, there are some caveats linked to this reporter system. Caution must be taken with some interpretations because an element containing an artificial intron, such as in the episomal retrotransposition constructs, may also be processed in a different manner than an endogenous intronless L1, *Alu* or *SVA* element or RNA-Pol II gene^32,34^. Transcript and/or mRNA levels of reporter genes resulting from expression of the transfected episome in cultured cells can vary due to complex RNA processing mechanisms and efficiencies within the cells resulting in differences in the lengths and modifications of 3’-end polyA tails and differences in the efficiencies in artificial intron removal. Differences in poly(A) tract lengths that cannot be controlled in an episome-based reporter assay were also reported to affect retrotransposition frequencies^35^. Also, when transfecting a plasmid-encoded L1 protein donor *in trans* to an episomal non-autonomous TE, such as SVA, recombination between both plasmids might result in a fusion construct and false positives in the assay^32^. These caveats that are linked to the transfection of episomal reporter constructs have the potential to affect efficiency of L1-mediated retrotransposition *in cis* and *trans*. Considering these potential caveats and the fact that only relatively few human *de novo* processed pseudogene insertions have been generated and investigated by applying the episome-based reporter assay to date^3,7^, we set ourselves the goal to establish a more sensitive reporter assay that avoids these potential caveats and results in significantly higher sensitivity of detecting *trans*-mobilization events derived from rare mRNAs such as non-retroviral RNA virus sequences as they have been discovered in the genomes of humans and other vertebrate species^36,37^, and exhibited hallmarks of L1-mediated retrotransposition.

We previously provided evidence that subgenomic sequences of the RNA virus SARS-CoV-2 can be reverse transcribed and integrated into the genome of virus-infected cells by L1-mediated retrotransposition *in trans*^38,39^. These studies focused primarily on retrotransposition of the SARS-CoV-2 nucleocapsid (NC) subgenomic RNA because it is the most abundant polyadenylated viral mRNA synthesized in SARS-CoV-2 infected cells^40–43^. Retrotransposition of the viral NC RNA was estimated to occur in about 1 in 1,000 to 10,000 L1 overexpressing HEK293T cells^38^. Due to SARS-CoV-2-mediated cell death occurring within a few days after infection^44^, we had been unable to isolate cells carrying potential *de novo* retrotransposition events derived from viral sequences to further study cellular mechanisms affecting the insertion process and its biological consequences. A recent study applying 54x depth Oxford Nanopore Technologies (ONT) whole-genome sequencing (WGS) to the genome of SARS-CoV-2-infected 293T cells did not uncover SARS-CoV-2 sequences integrated into the genome^45^ and therefore did not support our findings. It was suggested that retrotransposition of SARS-CoV-2 RNA is mechanistically plausible but likely rare as for other polyadenylated, protein-coding mRNAs.

Here, we present an alternative retrotransposition reporter assay utilizing direct transfection of defined amounts of polyadenylated RNA in order to evade the caveats of the transfected episomal reporter plasmid DNA and to generate meaningful and significantly higher numbers of *de novo* insertions of mRNA-derived processed pseudogenes with the aim to quantify and characterize these rare L1-mediated *trans*-mobilization events in greater detail. We validated the reporter assay i) by comparing the retrotransposition frequencies of functional L1 mRNA *in cis* with those of mRNAs encoded by SARS-CoV-2 NC, green fluorescent protein (GFP) and human β-globin (HBB), and of *Alu* and *SVA* RNA retrotransposed *in trans*, ii) by comparing the efficiencies of episome-based with RNA-based reporter assays, and iii) by characterizing structures of genomic *de novo* insertions generated by L1-mediated retrotransposition of transfected mRNAs, *Alu* and *SVA* RNAs. This novel reporter assay uncovered that the presence of the 3’UTR sequence that is part of all SARS-CoV-2 viral RNA species increased *trans-*mobilization frequencies of all three mRNA species tested when fused downstream of the respective gene of interest. Our data suggest that the sequence context of an mRNA can affect its specific L1-mediated *trans-*mobilization frequency. The RNA-transfection-based reporter assay in 293T cells is complementing and providing additional method to the traditional, episome-based reporter assay and facilitates efficient enrichment of *de novo* retrotransposition events, particularly of those generated *in trans* and expands the toolbox to study the biology of L1-mediated retrotransposition.

## Results

### An mRNA transfection-based retrotransposition reporter system in cultured cells

We previously demonstrated that SARS-CoV-2 subgenomic NC sequences can be integrated into the genome by L1-mediated retrotransposition^38,39^. Individual viral RNA-derived retrotransposition events were detected by sequence analysis of genomic DNA isolated from viral-infected cells. SARS-CoV-2 infection can cause cell death in infected cells^44^, which precluded isolation and propagation of cell clones carrying retrotransposed viral sequences for further investigation after viral infection. To overcome this limitation, we developed an mRNA transfection-based retrotransposition reporter assay in cell culture in order to isolate cell clones that had undergone retrotransposition events that are derived from viral subgenomic sequences.

Given the relatively low efficiency of retrotransposition of cellular mRNA *in trans*, we optimized the *trans* mobilization frequency by functional L1 overexpression. To this end, we constructed a Dox-inducible L1 expression cell line, termed 293T-TetO-L1_RP_, by knocking the functional, codon-optimized L1_RP_^46^ expression cassette into the AAVS1 safe harbor locus in HEK293T cells (Figure S1A). We isolated two clones of this cell line (#1 and #23) and both 293T-TetO-L1_RP_ #1 and 293T-TetO-L1_RP_ #23 cells showed dose-dependent L1_RP_ expression when increasing Dox concentration (Figure 1B and Figure S1B). Consistent with previous reports^47,48^, immunofluorescence analysis demonstrated accumulation of overexpressed L1-ORF1p mostly in the cytoplasm (Figure S1B). *In vitro* transcription (IVT) technology allowed us to synthesize 5’-capped and 3’-polyadenylated RNAs, which were transfected into 293T-TetO-L1_RP_ cells to directly evaluate their retrotransposition activity. The reporter RNA contained the sequence of interest, and a minimal CMV promoter (mCMV)^49^-controlled Blasticidin-S deaminase (BSD) expression cassette fused at the 3’ end of this sequence in opposite orientation (Figure 1A). The BSD gene can only be stably expressed from its promoter after reverse transcription of the transfected RNA and integration of the resulting cDNA into the genome. We transfected the reporter RNA into 293T-TetO-L1_RP_ cells, which were treated with Dox to induce L1 expression at 24 h before transfection (Figure 1B). The transfection reagent lipofectamine MessengerMax (Invitrogen) was removed by media change at 12 h post-transfection, and Dox was withdrawn at 4 days post-transfection. Blasticidin was added ∼5-7 days after transfection, and blasticidin-resistant (blast^R^) colonies appeared ∼7 days later (Figure 1C and 1D).

**Figure 1:**
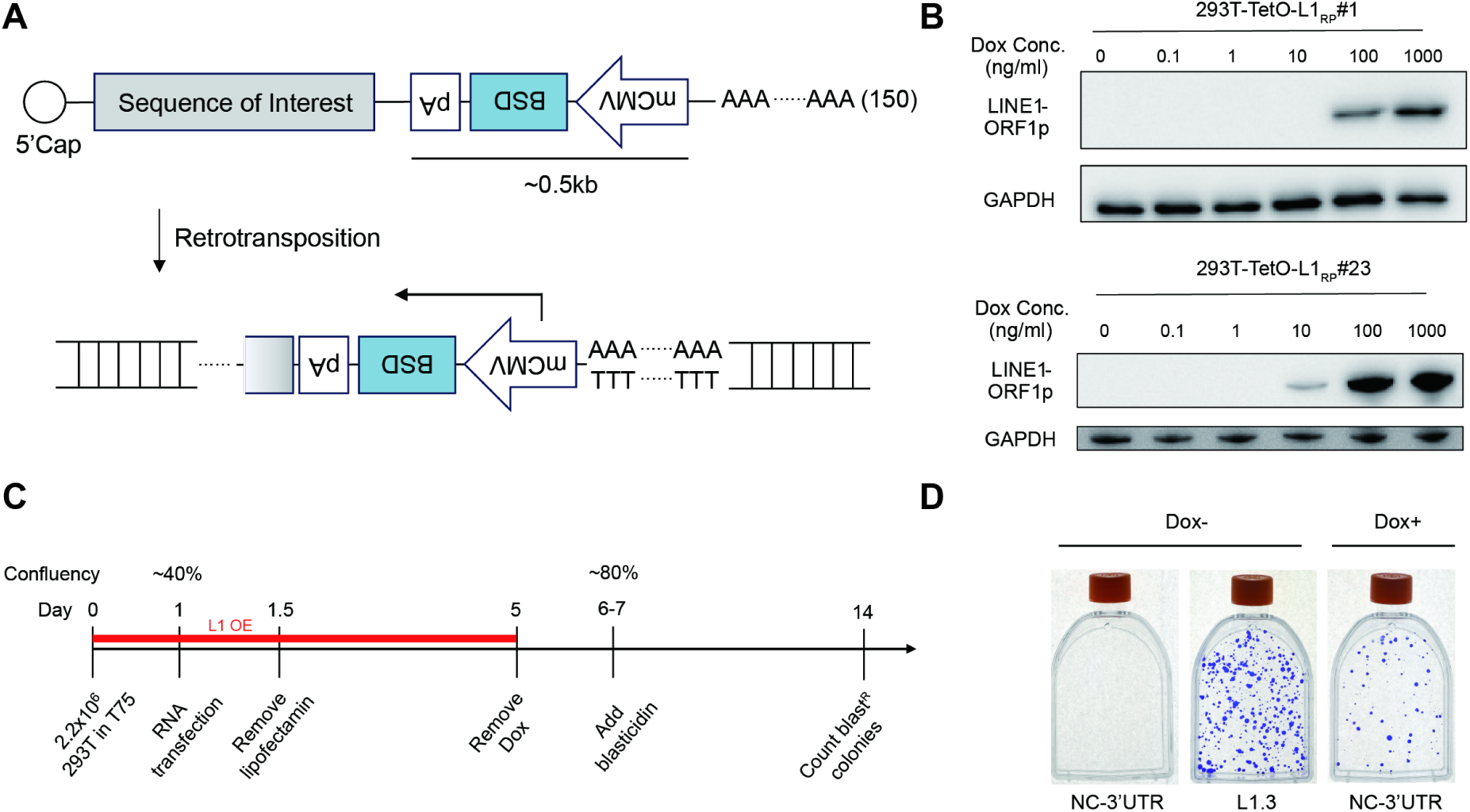
RNA transfection-based retrotransposition reporter system to generate and identify increased numbers of *trans* mobilization events. (A) Principle of the RNA transfection-based retrotransposition reporter system. BSD expression occurs only after the transfected RNA covering the BSD expression cassette in opposite orientation, was reverse transcribed by dox-induced L1_RP_-encoded RT (Fig. S1) and the resulting cDNA harboring the functional full-length BSD expression cassette was integrated into the genome involving the L1_RP_ -encoded protein machinery. mCMV, minimal human cytomegalovirus immediate -early promoter; (B) Western blot analysis of L1-ORF1p expression in cultured cells of 293T-TetO-L1 clone #23 and clone #1. Cells were treated with the indicated concentrations of Dox and lysed 24-hours post-induction to analyze L1 ORF1p expression. (C) Experimental workflow of the RNA transfection-based retrotransposition reporter assay in cultured cells. 2.2 × 10^6^ 293T-TetO-L1_RP_ cells were transfected with 20 µg of polyadenylated RNA in T75 flasks. L1 OE, Dox-induced L1 overexpression. (D) Crystal violet stained blast^R^ colonies obtained after transfection of BSD-marked L1.3 RNA and NC-3’UTR RNA into 293T-TetO-L1_RP_ #1 cells in presence or absence of Dox-induced L1_RP_ expression. BSD-marked L1.3 reporter RNA (L1.3) was transfected to demonstrate and quantify L1.3 retrotransposition *in cis* which serves as positive control. BSD-marked NC-3’UTR reporter RNA (NC-3’UTR-BSD) was transfected to quantify *in trans* retrotransposition events after Dox-induced L1_RP_ overexpression (Dox+). As a negative control, BSD-marked NC-3’UTR reporter RNA was transfected into 293T-TetO-L1_RP_ cells cultivated in the absence of Dox (Dox-).

The BSD expression cassette was fused to the mRNA sequences encoding the functional human-specific L1.3^50^ (Δ5’UTR) element, SARS-CoV-2 NC (NC), GFP, and HBB (Figure 2A and Figure S9A). This allowed the comparison of L1.3 retrotransposition *in cis* with *in trans* retrotransposition of the different RNA species (i.e., NC, GFP, HBB). The SARS-CoV-2 3’UTR functions in viral mRNA packaging and stabilization and may be involved in viral-host interactions^51^. We assessed whether the SARS-CoV-2 3’UTR can enhance retrotransposition as this sequence is shared by SARS-CoV-2 subgenomic RNAs (transcripts)^52^, and first evidence indicated that in viral-infected cells, genomic SARS-CoV-2-derived sequence insertions are overrepresented relative to cellular mRNA-derived retrotransposition events^38,39^. The SARS-CoV-2 3’UTR sequence was inserted downstream of the protein-coding DNA sequences in the IVT templates expressing NC, GFP and HBB mRNA in order to compare *trans-*mobilization frequencies of the respective RNA species with and without the specific 3’UTR sequence (Figure 2A). In 293T-TetO-L1_RP_ #23 cells, frequencies of L1-mediated *trans-*mobilization of transfected BSD-marked SARS-CoV-2 NC, GFP, and HBB mRNAs were only about 5%, 4% and 17% of the *cis* retrotransposition frequency of the BSD-marked L1.3 mRNA, respectively (Table 1). In 293T-TetO-L1_RP_ #1 cells, L1-mediated *trans-*mobilization rates of NC, GFP, and HBB mRNA were higher with 24%, 10.5%, and 52% of the *cis* retrotransposition frequency of the BSD-marked L1.3 mRNA, respectively (Table 1). Consistent with previously published data, the observed relative *trans-*mobilization frequencies were significantly lower than L1 mRNA retrotransposition *in cis* but still 78 to 5200-fold higher than the previously published relative processed pseudogene formation rates^3,7^.

**Figure 2:**
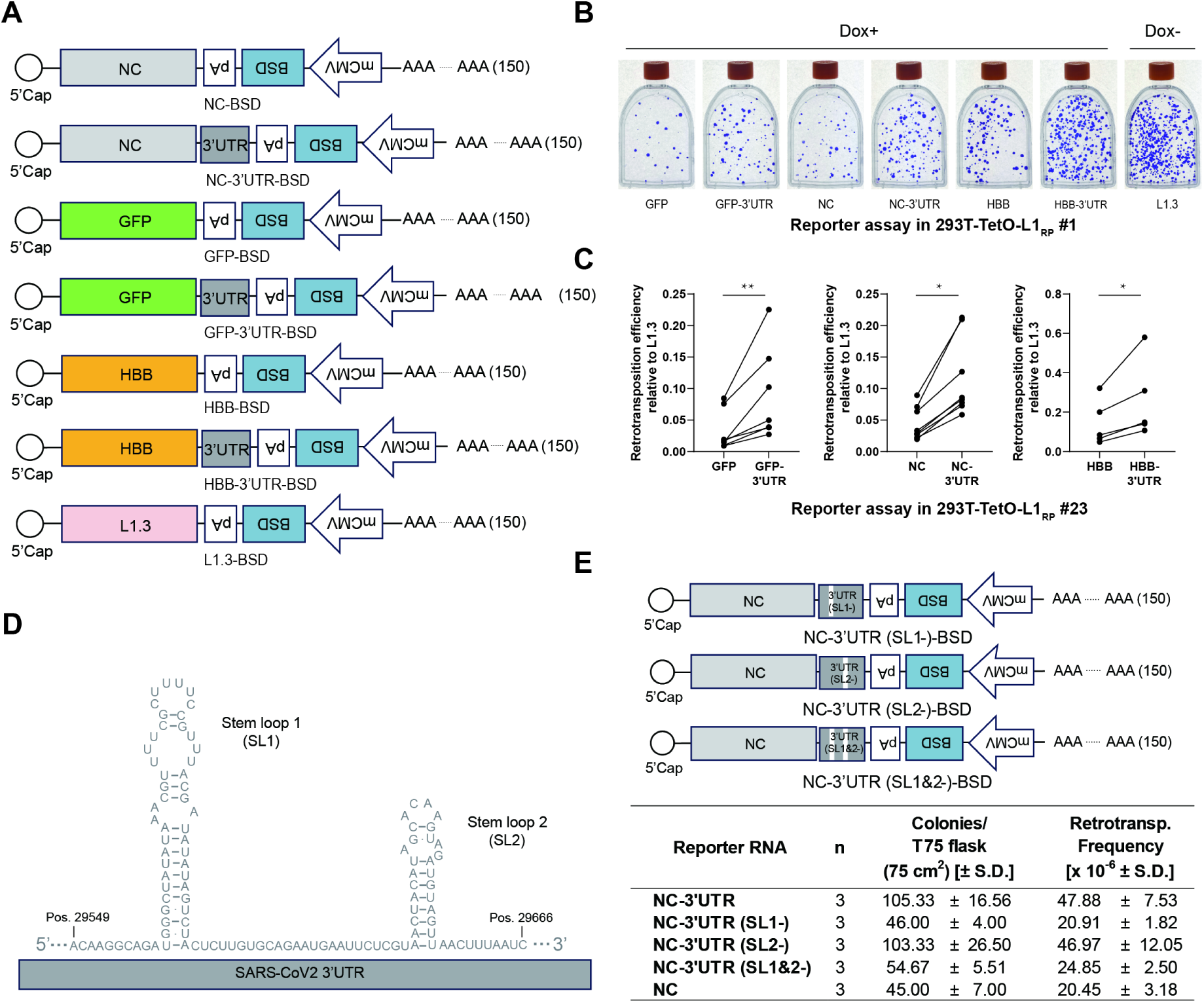
SARS-CoV2 3’UTR enhances L1-mediated retrotransposition *in trans*. (A) Organization of the polyadenylated RNA species tested in the transfected RNA-based reporter assay. The different RNA species are uniformly capped and end with polyA stretches of 150nts. NC-, GFP- and HBB RNA sequences with and without the SARS-CoV2 3’UTR sequence were employed. BSD-marked L1.3 RNA serves as positive control for retrotransposition *in cis*. (B) Crystal violet stained blast^R^ 293T-TetO-L1_RP_ #1 colonies resulting from the RNA transfection-based reporter assay. (C) Quantification of retrotransposition frequencies of the BSD-marked RNA species by applying the RNA transfection-based reporter assay in 293T-TetO-L1_RP_ #23 cells. Reporter assays were carried out in independent batches, with the different BSD-marked RNA species (A) within a batch processed together in parallel. For each batch, the number of blast^R^ colonies resulting from *trans-*mobilization of the respective RNA was normalized to the number of blast^R^ colonies obtained from retrotransposition of L1.3-BSD RNA *in cis* (positive control). Each pair of connected dots represents data from the same experimental batch (paired measurements). The number of replicates (n) for each mRNA species is presented in Table 1. Statistical significance was assessed by paired Student’s t-test (*p < 0.05, **p < 0.01). (D) Partial nucleotide sequence with predicted secondary structure of the SARS-CoV-2 3’UTR (positions 29,549–29,666 of NC_045512.2, NCBI RefSeq). The stem-loop located closer to the 5’end of the 3’UTR is denoted as ‘stem-loop 1’ (SL1). The other stem-loop is designated ‘stem-loop 2’ (SL2). Watson-Crick base pairs are shown with horizontal lines, while non-Watson–Crick base pairs are represented by dots. (E) RNA transfection-based reporter assays using the NC-3’UTR RNA harboring deletions of SL1 (SL1-), SL2 (SL2-), or both (SL1&2-) in 293T-TetO-L1_RP_ #1 cells. Structures of the RNAs harbouring SL1 and/or SL2 deletions in the 3’UTR (upper panel) and the corresponding retrotransposition frequencies (bottom panel) are presented. Data represent arithmetic means ± S.D. of blast^R^ colony counts from three independent reporter assays, normalized to 1 × 10⁶ cells (calculated from 2.2 × 10⁶ starting cells).

**Table 1.**
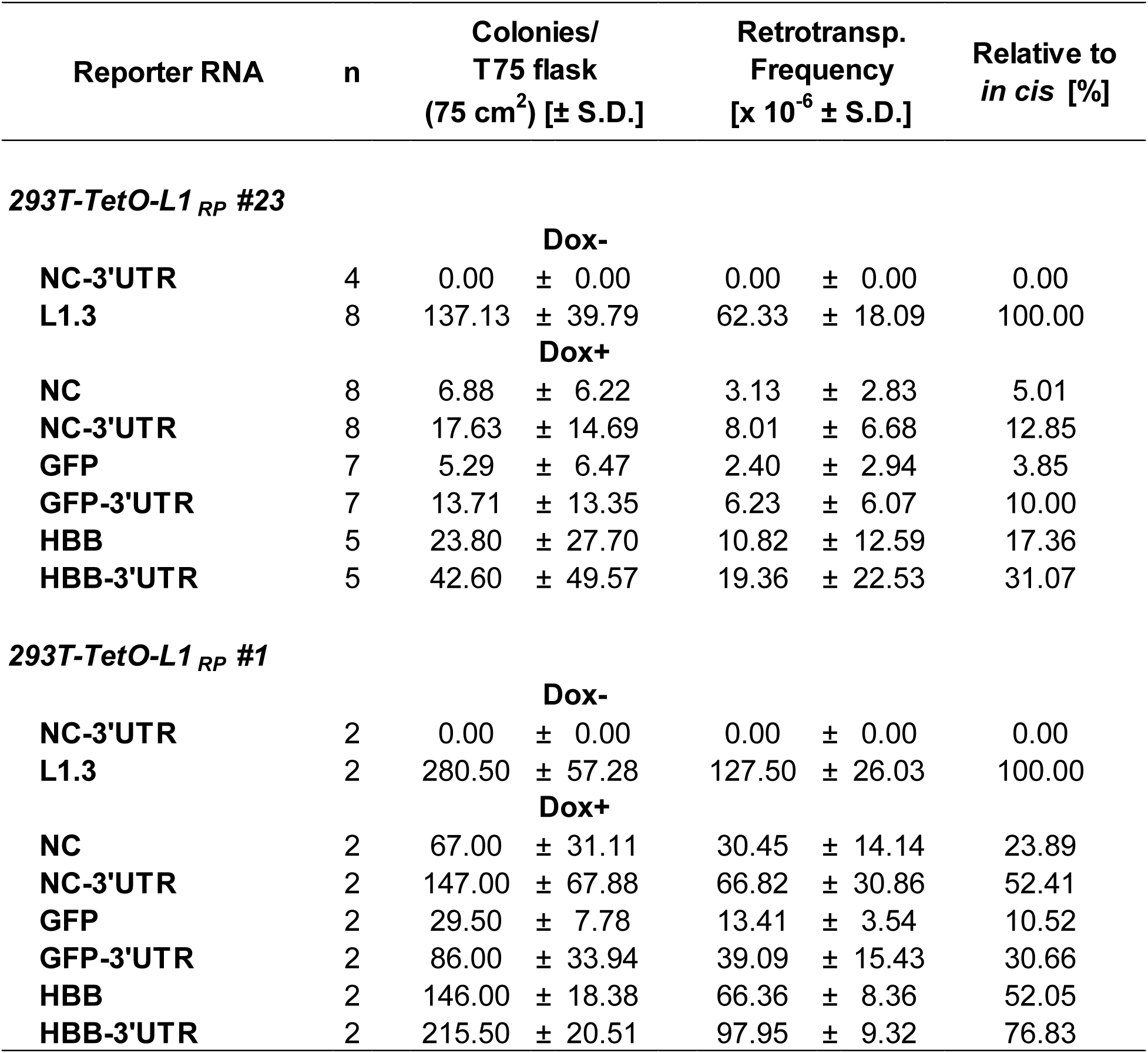
Retrotransposition frequencies of transfected BSD-marked mRNAs in 293T-TetO-L1RP #23 and 293T-TetO-L1RP #1 cells. Blast^R^ colonies were counted after 7 days of blasticidin selection. Presented data represent arithmetic means ± S.D. of colony counts from *n* independent reporter assays. Data normalized to 1 × 10⁶ cells (calculated from 2.2 × 10⁶ starting cells) are also shown. L1.3 *in cis* retrotransposition frequency was set as 100%.

| **Reporter RNA** | **n** | **Colonies/ T75 flask (75 cm<sup>2</sup>) [± S.D.]** | **Retrotransp. Frequency [x 10<sup>-6</sup> ± S.D.]** | **Relative to *in cis* [%]** |
|---|---|---|---|---|
| ***293T-TetO-L1<sub>RP</sub> #23*** |  |  |  |  |
| **Dox-** |  |  |  |  |
| **NC-3'UTR** | 4 | 0.00 ± 0.00 | 0.00 ± 0.00 | 0.00 |
| **L1.3** | 8 | 137.13 ± 39.79 | 62.33 ± 18.09 | 100.00 |
| **Dox+** |  |  |  |  |
| **NC** | 8 | 6.88 ± 6.22 | 3.13 ± 2.83 | 5.01 |
| **NC-3'UTR** | 8 | 17.63 ± 14.69 | 8.01 ± 6.68 | 12.85 |
| **GFP** | 7 | 5.29 ± 6.47 | 2.40 ± 2.94 | 3.85 |
| **GFP-3'UTR** | 7 | 13.71 ± 13.35 | 6.23 ± 6.07 | 10.00 |
| **HBB** | 5 | 23.80 ± 27.70 | 10.82 ± 12.59 | 17.36 |
| **HBB-3'UTR** | 5 | 42.60 ± 49.57 | 19.36 ± 22.53 | 31.07 |
| ***293T-TetO-L1<sub>RP</sub> #1*** |  |  |  |  |
| **Dox-** |  |  |  |  |
| **NC-3'UTR** | 2 | 0.00 ± 0.00 | 0.00 ± 0.00 | 0.00 |
| **L1.3** | 2 | 280.50 ± 57.28 | 127.50 ± 26.03 | 100.00 |
| **Dox+** |  |  |  |  |
| **NC** | 2 | 67.00 ± 31.11 | 30.45 ± 14.14 | 23.89 |
| **NC-3'UTR** | 2 | 147.00 ± 67.88 | 66.82 ± 30.86 | 52.41 |
| **GFP** | 2 | 29.50 ± 7.78 | 13.41 ± 3.54 | 10.52 |
| **GFP-3'UTR** | 2 | 86.00 ± 33.94 | 39.09 ± 15.43 | 30.66 |
| **HBB** | 2 | 146.00 ± 18.38 | 66.36 ± 8.36 | 52.05 |
| **HBB-3'UTR** | 2 | 215.50 ± 20.51 | 97.95 ± 9.32 | 76.83 |

While *in cis* retrotransposition of transfected BSD-marked L1.3 mRNA in 293T-TetO-L1_RP_ #23 cells does not require L1_RP_ transgene expression, L1_RP_ overexpression is essential for *in trans* retrotransposition of transfected RNA in these cells as blast^R^ colonies arise only in the presence of Dox (Figure 1D). Inhibition of L1 reverse transcriptase (RT) activity in the presence of RT inhibitors Abacavir hemisulfate (ABC, 10 µM) and Azidothymidine (AZT, 100 µM)^53^ caused a 4-6-fold lower number of blast^R^ colonies resulting from both L1 (*in cis*) and NC-3’UTR (*in trans*) retrotransposition events (Figure S2A). Co-transfection of a functional L1_RP_ protein donor plasmid (pGS-CMV-L1_RP_-tdTomato-PGK; see methods) with BSD-marked NC-3’UTR or HBB-3’UTR RNAs into non-transgenic HEK293T cells resulted in blast^R^ colonies indicating *trans* mobilization events (Figure S2B and S2C). In contrast, co-transfection of an L1.3 double mutant expression construct (pGS-L1.3_EN^-^RT^-^-tdTomato-PGK; see methods) harboring mutations in both endonuclease (EN) and RT coding inactivating both enzymatic activities (EN^-^RT^-^)^54^, failed to lead to any blast^R^ colonies (Figure S2B and S2C). The significantly reduced or abolished rise of blast^R^ colonies upon RT inhibition or L1 ORF2 mutation, respectively, further validated that the blast^R^ colonies in our assays were generated by L1-mediated retrotransposition and that a functional L1 ORF2 was required.

### A sequence-dependent mechanism mediated by the SARS-CoV-2 3’UTR enhances retrotransposition *in trans*

In order to assess if embedding the 3’UTR sequence in the 3’end region of any given mRNA affects the *trans-*mobilization frequency of this mRNA, we transfected equal masses of NC-BSD, GFP-BSD and HBB-BSD mRNA with and without embedded 3’UTR sequence (Figure 2A) into 293T-TetO-L1_RP_ cells in the presence of Dox-induced L1 expression. We found that the presence of the SARS-CoV-2 3’UTR sequences significantly increased the *in trans* retrotransposition frequencies of all three RNA species by two to five-fold (Figure 2B and 2C, and Table 1). To exclude the possibility that the observed increase in retrotransposition frequency was a consequence of increased amounts of transfected mRNA, we compared the intracellular levels of BSD-marked RNAs with and without the 3’UTR after RNA transfection. Quantification of intracellular levels of BSD-marked mRNAs by qRT-PCR after transfection of comparable mRNA masses, showed that the molar amounts of mRNAs harboring 3’UTR sequences consistently fell below those of transfected mRNAs without 3’UTR sequences (Figure S3A). These differences in molar amounts of transfected, intracellular mRNA could be due to the increase of molecular weight by adding the 3’UTR (Figure S3A) that leads to lower molecular amounts of the 3’UTR-harbouring mRNA species when transfecting the same mass of RNA, as compared to the RNA species without 3’UTR. There was no evidence for an increased level of mRNA species harboring the 3’UTR relative to the respective mRNA species lacking the 3’UTR. Although for each gene of interest, more mRNA molecules without 3’UTR sequence were transfected than the ones with 3’UTR, the observed retrotransposition frequencies were higher if the 3’UTR was present. We also verified that the Dox-induced L1_RP_ protein level was comparable in the six different 293T-TetO-L1_RP_ cultures after transfection with the different mRNA species (Figure S3B). To assess whether the embedded SARS-CoV-2 3’UTR might extend the half-life of the RNA, qPCR was used to quantify the intracellular amounts of the respective mRNAs (with and without 3’UTR) at different time points after transfection. The data presented in Figure S3C show that including the 3’UTR sequence in a given mRNA did not affect the stability of the RNA within the observed time window of 48 h post transfection. Thus, the *trans*-mobilization enhancing effect of SARS-CoV-2 3’UTR sequences was not likely caused by an increased level of RNA harboring the 3’UTR but more likely by a 3’UTR sequence-dependent mechanism. This finding reminds of previous studies in zebrafish and eel which argued that stem-loop structures at the 3’-end of a target RNA serving as substrate for LINE ORF2p might be important for efficient retrotransposition^55–57^. By applying RNAfold^58^ predictions, we identified two consistently stable stem-loop structures across all three sequence contexts in the 3’UTR regions of NC-3’UTR, GFP-3’UTR, and HBB-3’UTR, which we refer to as stem-loop 1 (SL1) and stem-loop 2 (SL2) (Figure 2D). These correspond to the bulged stem-loop and stem-loop 1 structure previously resolved in the SARS-CoV-2 3’UTR by DMS-MaPseq^59^. Deletion of SL1, but not SL2, abolished the retrotransposition-enhancing effect of the SARS-CoV-2 3’UTR, reducing *trans-*mobilization frequencies to levels similar to that of the respective RNA species lacking the 3’UTR (Figure 2E and Figure S9B). This suggests a possible role of SL1 in enhancing retrotransposition *in trans*, which might be involved in retrotransposition events reported previously in SARS-CoV-2 infected cells^38,39^.

### Genomic sequencing confirms L1-mediated retrotranspositions

To verify that the blast^R^ colonies resulting from the transfected RNA-based reporter assays were the consequence of *bona fide* L1-mediated retrotransposition events, we first used ONT long-read WGS to detect complete insertions flanked by TSDs as part of a single read and identify hallmarks of L1-mediated retrotransposition (Figure 3A). Seven TSD-flanked *de novo* insertions confirmed by 8 independent reads were detected at a 26.6 × genome-wide sequencing depth (two flow cells) in a pool of the blast^R^-selected clones. The seven sequenced *de novo* insertions (Figure 3B-D; Figure S4A-D) showed the hallmarks of L1-mediated retrotransposition including 14-16 bp TSDs, a 22 to 60-bp poly A tract at the 3’ end, and a T-rich L1-EN recognition motif (e.g., 5’-TTTT/A-3’) at the genomic integration sites (Figure 3B-D; Figure S4A-D). Notably, all *de novo* insertions representing cDNA copies of full-length sequences of transfected RNAs start with three or more guanosines at their 5’ends, corresponding to the site where T7 RNA polymerase initiates *in vitro* transcription (IVT) on the DNA template (Figure 3C and 3D; Figure S4A–C). The variable lengths of these 5’ guanosine oligomers are consistent with the known 5’-end heterogeneity associated with T7 polymerase-driven transcription^60^. Of note, the NC-3’UTR insertion shown in Figure S4D includes only a partial BSD sequence. As this integration itself cannot confer blasticidin resistance to the cells, we hypothesize that it occurred in a cell harboring at least one additional *de novo* insertion that maintained a full-length BSD sequence providing drug resistance. All BSD-marked *de-novo* insertions presented in Figures 3 and S4 are characterized by all hallmarks of TPRT and, therefore, clearly result from L1-mediated retrotransposition of BSD-marked NC, NC-3’UTR, HBB-3’UTR, and L1.3 mRNA.

**Figure 3.**
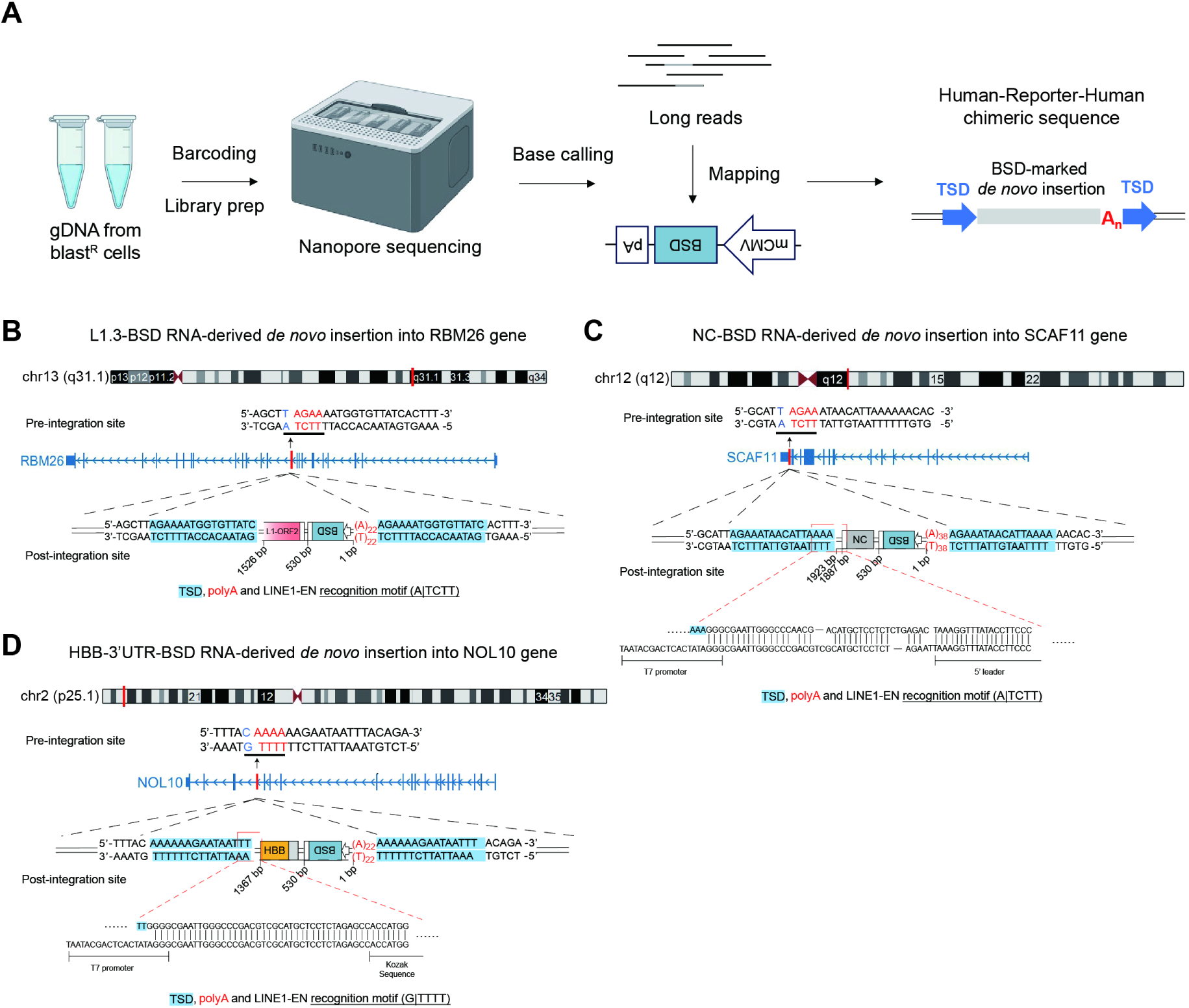
BSD-marked RNA transfection-derived *de novo* insertions detected by ONT long-read WGS exhibit all hallmarks of L1-mediated retrotransposition. (A) Schematic workflow using ONT long-read sequencing to capture individual *de novo* retrotransposition events from bulk gDNA isolated from blast^R^ 293T-TetO-L1_RP_ cells. Genomic DNA from blast^R^ cells was subjected to ONT long-read WGS. Reads were aligned to the BSD expression cassette to identify BSD-marked integration events. Hallmarks of L1-mediated retrotransposition, including TSDs, 3’ end poly(A) tracts, and the L1-EN recognition motif were verified manually. (B-D) Structures of genomic *de novo* retrotransposition events derived from L1.3-BSD RNA (B), NC-BSD RNA (C), and HBB-3’UTR-BSD RNA (D) transfected into 293T-TetO-L1_RP_ #23 cells and identified as chimeric reads. Genomic pre- and post-integration sites are presented. Insertions-flanking TSDs are highlighted in light blue. PolyA tracts are indicated by red lettering. L1-EN target sequences in the pre-integration sites are underlined. Vertical arrows below L1-EN target sequences indicate L1-EN cleavage sites. The highest bp-number below each insertion indicates the length of the de novo insertion, covering the sequence between the TSDs without the repective poly(A) tail. (B) Structure of a 5’-truncated BSD-marked 1526-bp L1.3 *de novo* retrotransposition event that integrated into an intron of the RBM26 gene on chr13. (C) Organization of a full-length 1923-bp BSD-marked NC mRNA-derived *in trans* retrotransposition event that inserted into an intron of the SCAF11 gene on chr12. (D) Structure of a full-length, 1367-bp BSD-marked HBB-3’UTR RNA-derived *in trans* retrotransposition event that inserted into an intron of the NOL10 gene on chr2. A grey rectangle between the HBB- and BSD-coding region indicates the 3’UTR sequence.

Although ONT WGS allows us to capture L1-mediated retrotransposition events with precise flanking features, the sequencing depth of the ONT long-read sequencing method limits the number of genomes/cells that can be analyzed^38^: For this reason, sequences corresponding to only ∼10 complete human diploid genomes (10 cells) can be recovered based on a WGS depth of 20-fold, although 1-2 μg of input gDNA (corresponding to about 200,000 cell genomes) were used to construct the ONT sequencing library. Given the large number of BSD-resistant colonies identified in our transfected RNA-based reporter assays (Table 1) that had to be analyzed, an alternative, low-cost, high cell-number coverage sequencing method was needed to characterize integration sites and structures of the individual *de novo* retrotransposition events.

TagMap is an integration enrichment method to detect retrotransposed sequences^61^ using Tn5 tagmentation to fragment genomic DNA (gDNA) and tag it with an adaptor sequence. The combination of one primer binding the adaptor sequence and another primer binding the BSD gene in the opposite orientation is used to PCR amplify the genomic junctions of *de novo* insertions for Illumina paired-end sequencing (Figure 4A). This method can interrogate up to 20,000 cells and, therefore, provides much more cell coverage than ONT long-read WGS, as extensively discussed in *Zhang et al., 2023*^38^. We first applied TagMap to identify the 3’-flanking human reference genome sequence because the 3’-ends of *de novo* retrotransposition events are generally defined (as opposed to undefined 5’-ends due to potential 5’-truncations). The RNA-transfection-based reporter system allows isolation and expansion of blast^R^ cell clones harboring numerous individual retrotransposition events. This provided sufficient amounts of gDNA harboring numerous *de novo* insertions and enabled us to capture both 3’ and 5’-junctions of each clonal integration event through subsequent PCR following TagMap.

**Figure 4.**
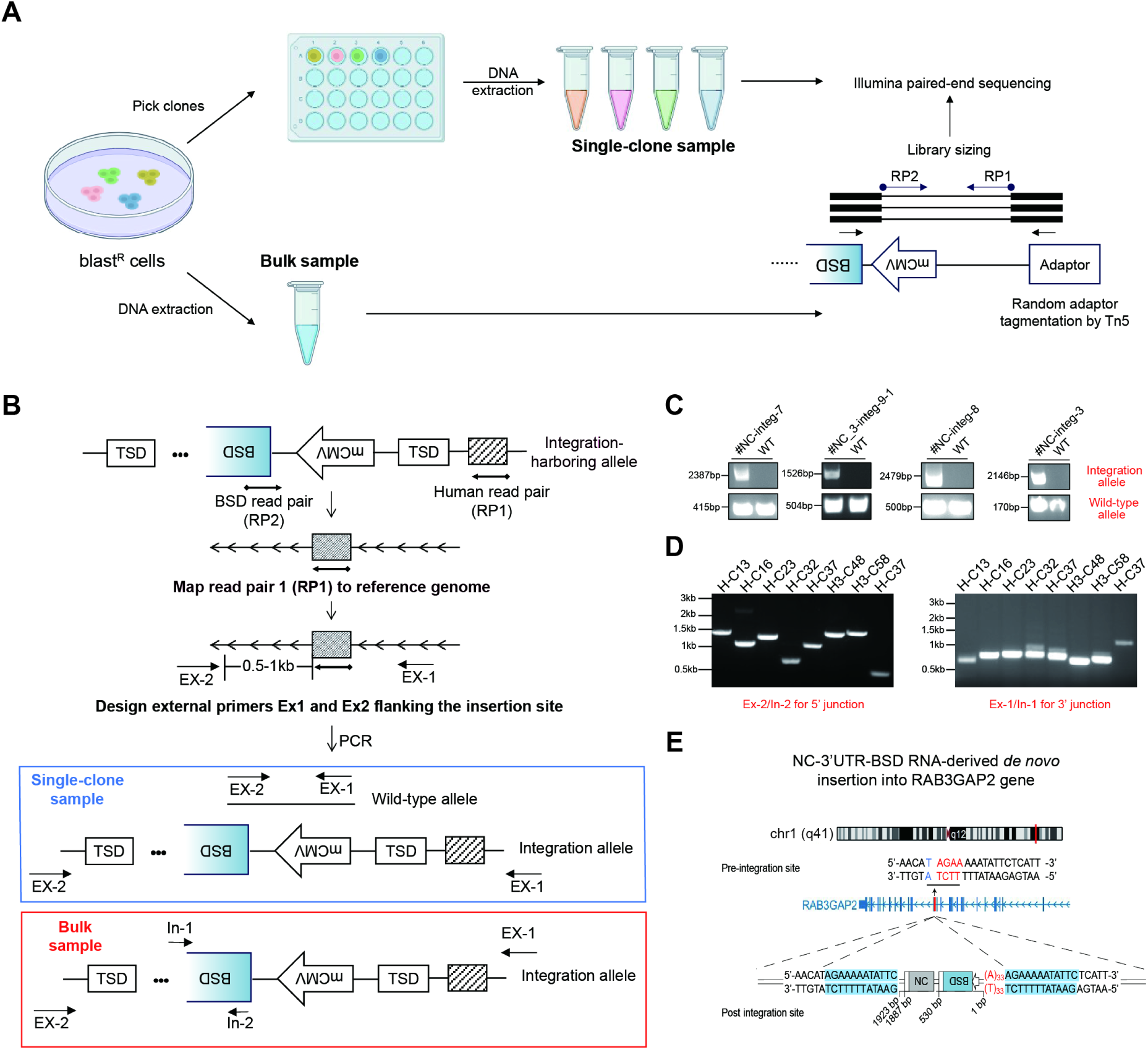
TagMap sequencing in combination with PCR enables isolation and characterization of individual BSD-marked retrotransposition events. (A) Schematics showing the principle of TagMap sequencing of single-clones or bulk samples obtained from blast^R^ cells. (B) Schematics showing PCR strategies to capture genomic 5’- and 3’-junctions of BSD-marked *de novo* insertions in single-clone samples and bulk samples. In the TagMap paired-end sequencing approach, read pair 1 (RP1) was aligned to the human reference genome while read pair 2 (RP2) was aligned to the BSD gene that was part of the *de novo* insertion. External primer 1 (Ex-1) was designed to bind one genomic flank of the RP1 region. External primer 2 (Ex-2) was designed to bind specifically 0.5-1kb away from Ex-1, in direction of the integration site. If RP1 maps to the chromosomal positive strand, Ex-2 is located downstream of Ex-1. If RP1 maps to the chromosomal negative strand, Ex-2 is located upstream of Ex-1. Ex-1 and Ex-2 were used for PCR. For the bulk sample, two internal primers (In-1 and In-2) were designed that specifically bind to the BSD gene, because using the two external primers directly causes allelic drop-off. Primer In-1 pairs with Ex-1 to capture the 3’ flank, while primer In-2 pairs with Ex-2 to capture the 5’ flank. (C) Examples for obtained PCR products generated with external primers Ex-1 and Ex-2 (Figure 4B) to capture the entire *de novo* insertions #NC-Integ-7, #NC-Integ-9-1, #NC-Integ-8 and #NC-Integ-3 of single-clone samples. As consequence of a *de novo* retrotransposition event (left lane of each panel), PCR results in one longer amplicon including the insertion (left lane top panel) and a shorter amplicon (left lane bottom panel) derived from the wild-type allele. In cells lacking a BSD-marked *de novo* insertion (right lane of each panel), only a single short amplicon appears (wild-type alleles). (D) Examples of PCR products capturing genomic 5’- and 3’ junctions of BSD-marked *de novo* retrotransposition events from a bulk sample. Presented are PCR products generated with primer combinations Ex-2 and In-2 (left panel) and Ex-1 and In-1 (right panel) to capture 5’-junctions and 3’-junctions, respectively (see panel B). H-, HBB-RNA derived insertion; H3-, HBB-3’UTR RNA derived insertion; C13 -C58 refers to clusters corresponding to designations in Table 2. (E) Organization of the exemplary *de novo* retrotransposition event NC#3 (Table 2) with genomic 5’- and 3’ junctions captured by TagMap and PCR. The insertion occurred into an intron of the RAB3GAP2 gene on chr1. TSDs are highlighted in blue. PolyA tract is in red lettering. The genomic L1-EN recognition motif is underlined. Vertical arrow, L1-EN cleavage site. The highest bp-number below the de novo insertion indicates its length of covering the sequence between the TSDs without the respective poly(A) tail.

**Table 2.**
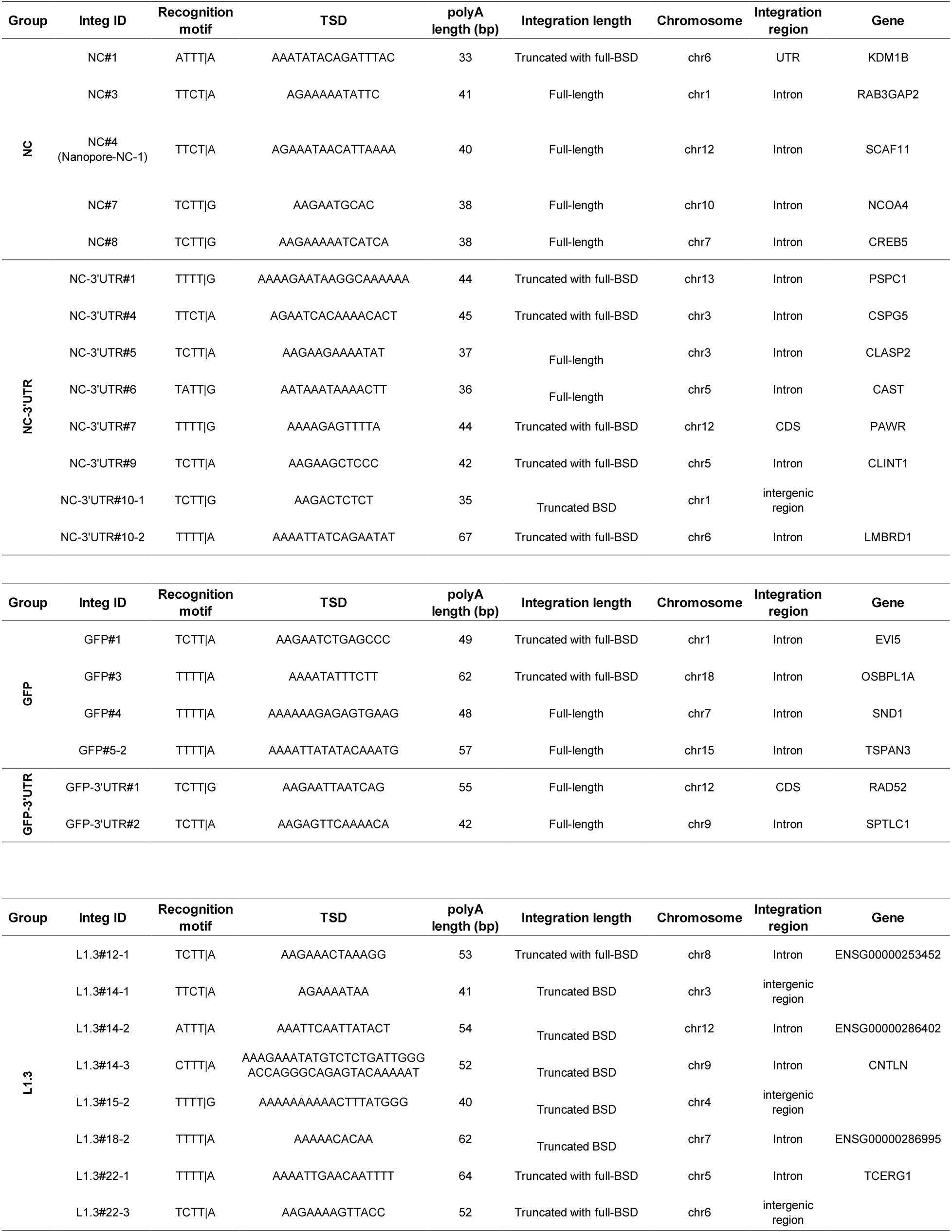
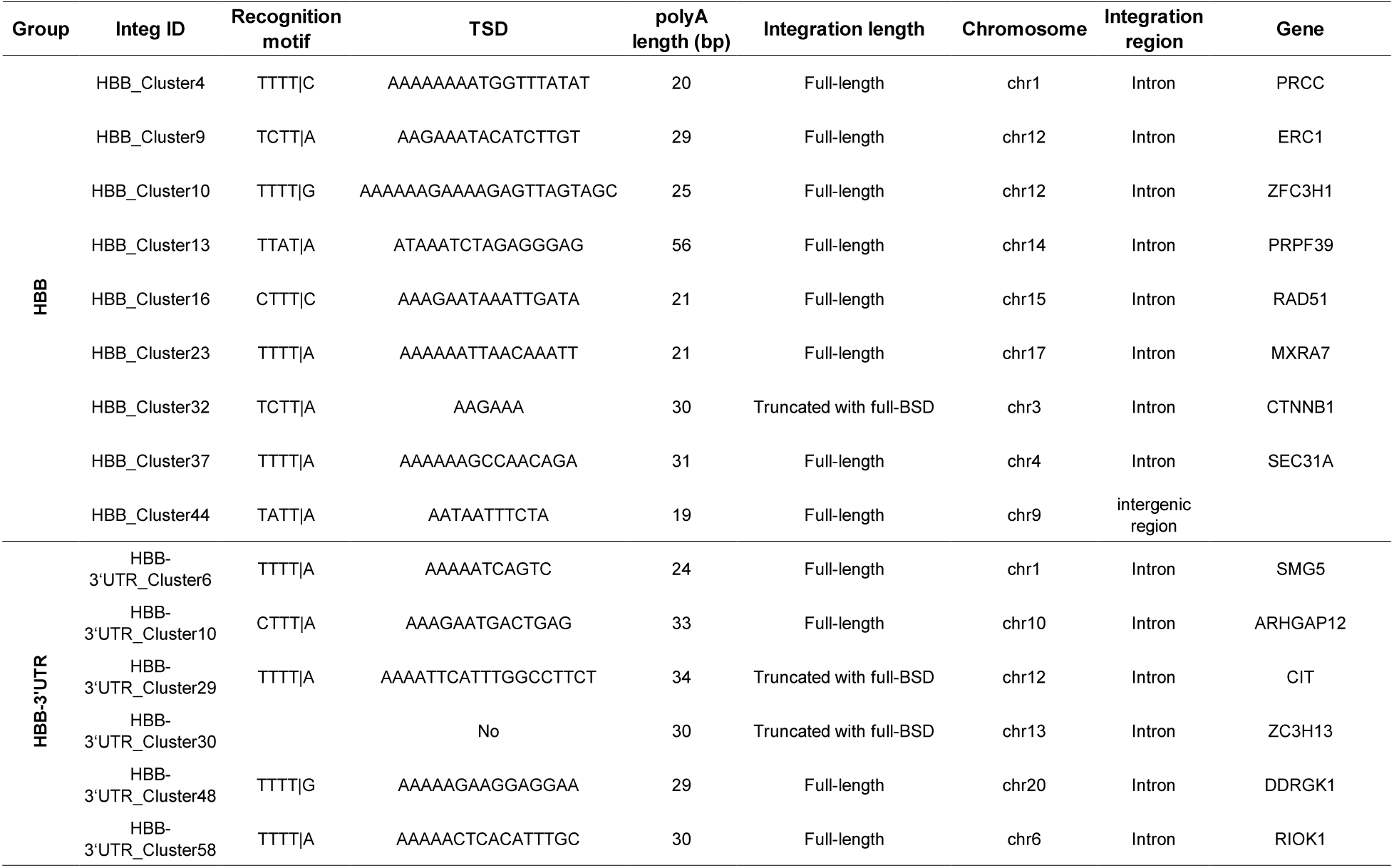
List of all BSD-marked *de novo* retrotransposition events with genomic flanks captured by TagMap-PCR. 42 identified de novo insertions are grouped according to the seven RNA species they derived from. An individual Integ_ID was assigned to each de novo insertion marked with BSD sequences. Genomic DNAs isolated from a subset of blast^R^ clones contained multiple *de novo* retrotransposition events in one individual clone such as three independent L1.3 de novo insertions harbouring truncated BSD sequences in clone L1.3#14: Integ_IDs L1.3#14-1, L1.3#14-2 and L1.3#14-3; TSDs, L1-EN recognition motif, and length of the 3’ end poly A tail (polyA length) are presented. Endonucleolytic cleavage within the respective recognition motif is indicated by “|”. Presented lengths of de novo insertion are defined as number of nucleotides flanked by both TSDs and therefore include the poly A tails. FL, full-length insertion; 5’-tr., 5’-truncated but covering the full-length BSD expression cassette; 5’-tr. BSD, 5’-truncated within BSD sequence; n.d., not defined; Genomic regions in which *de novo* insertions occurred are categorized into untranslated regions (UTR), coding sequences (CDS), introns, and intergenic regions. *De novo* retrotransposition events derived from NC, NC-3’UTR, GFP, GFP-3’UTR, and L1 RNA were isolated from single-clone samples, while those insertions derived from HBB and HBB-3’UTR RNA were isolated from bulk samples.

We designed one primer Ex-1 targeting the genomic region surrounding the mapped read pair 1 (RP1) identified by TagMap sequencing (Figure 4B). Primer Ex-2 (Figure 4B) was designed to target a genomic sequence that is located 0.5-1 kb away from the Ex-1 binding site so that the integration site is located between Ex-1 and Ex-2 primer binding sites (Figure 4B). PCR products generated with both primers were separated on agarose gels. For each *de-novo* retrotransposition event, PCR generated a shorter amplicon resulting from the allele without *de-novo* insertion and a longer amplicon caused by the allele harboring the *de-novo* insertion (Figure 4C). The larger amplicons were extracted from the gel and subjected to Nanopore Amplicon sequencing. Since picking, expanding, and subsequent analyses of single clones individually is time-consuming and labor-intensive, we designed a strategy with the objective of capturing both genomic flanks of all BSD-marked *de-novo* insertions in blast^R^ bulk samples (Figure 4A and 4B). Compared to the single-clone samples, where each cell harbors at least one clonal BSD-marked *de-novo* retrotransposition event, the amount of DNA of a specific *de-novo* insertion in bulk samples is highly diluted. Due to preferential PCR amplification of shorter amplicons, using external primer pairs binding in the insertion-flanking host genome for the amplification of *de-novo* insertions in bulk samples usually caused allelic drop-out^62^ of the *de-novo* insertion-containing allele. As a consequence, the PCR ended up with only the short amplicon of the wild-type allele. Therefore, we designed two internal primers (In1, In2) specific for the intact BSD gene and paired each internal primer with one external primer (Ex-1 and Ex-2, respectively; Figure 4B) allowing to capture both flanks of a *de-novo* insertion individually by performing two separate PCRs (Figure 4D). Hallmarks of L1-mediated TPRT, insertion length, and chromosomal localization of all sequenced L1-mediated *cis-* and *trans*-retrotransposition events are listed in Table 2. Except for one individual insertion (Integ_ID: HBB-3’UTR_Cluster30), the 41 captured *de-novo* insertions are characterized by TSDs ranging from 6-44 bp, polyA tracts at their 3’ ends covering 19-67bp, and T-rich genomic integration sites (Table 2, Figure S5) tesembling the consensus target sequence of preexisting human non-LTR retrotransposons^5,63^. These data further validate that the identified *de-novo* insertions are derived from the transfected reporter RNAs and were generated by L1-mediated retrotransposition *in cis* and *in trans,* respectively.

### The RNA transfection-based reporter assay can detect retrotransposition events driven by endogenous L1 expression

Transfected RNA-derived retrotransposition *in trans* presented above depended on the unphysiological over-expression of a transgenic L1_RP_ element and served as proof-of-principle to demonstrate that this novel reporter assay is a sensitive tool to generate, detect and validate *bona fide trans-*mobilization events. To assess whether endogenous L1 expression could also support *trans-*mobilization of transfected RNA, we applied the RNA-transfection-based reporter assay in cells expressing functional genomic L1 elements. Since human induced pluripotent stem cells (hiPSCs) have been reported to express elevated levels of functional endogenous L1 gene products and support L1-mediated retrotransposition^48,64^, we chose the human foreskin fibroblast-derived pluripotent stem cell line hiPS-SB4^48,65^ as a cell model for our studies. We showed that the endogenous L1 protein expression level is significantly increased in hiPS-SB4 cells relative to 293T cells but 20 to 30-fold lower compared to Dox-treated 293T-TetO-L1_RP_ cells (Figure 5A). To accomplish optimal transfection efficiency and cell viability, iPSCs were transfected with lipid nanoparticle-encapsulated RNAs (LNP-mRNA) in a 10-cm dish at ∼70% confluency. Encapsulated L1.3-BSD RNA was used to demonstrate retrotransposition *in cis* and served as a positive control for the functioning of the reporter assay, while HBB-3’UTR-BSD RNA was transfected to test for the generation of *in trans* mobilization by endogenous L1-encoded proteins. Following transfection, cells were transferred into a T175 flask for recovery and subsequent blasticidin selection (Figure 5B). Eight blast^R^ colonies were obtained from transfection of L1.3-BSD RNA that could include both, *cis-* and *trans-*retrotransposition events. ONT long-read WGS of gDNA isolated from one of them uncovered a 5’-truncated, BSD-marked L1.3 retrotransposition event that occurred into an intron of the CUL1 gene (Figure 5C).

**Figure 5.**
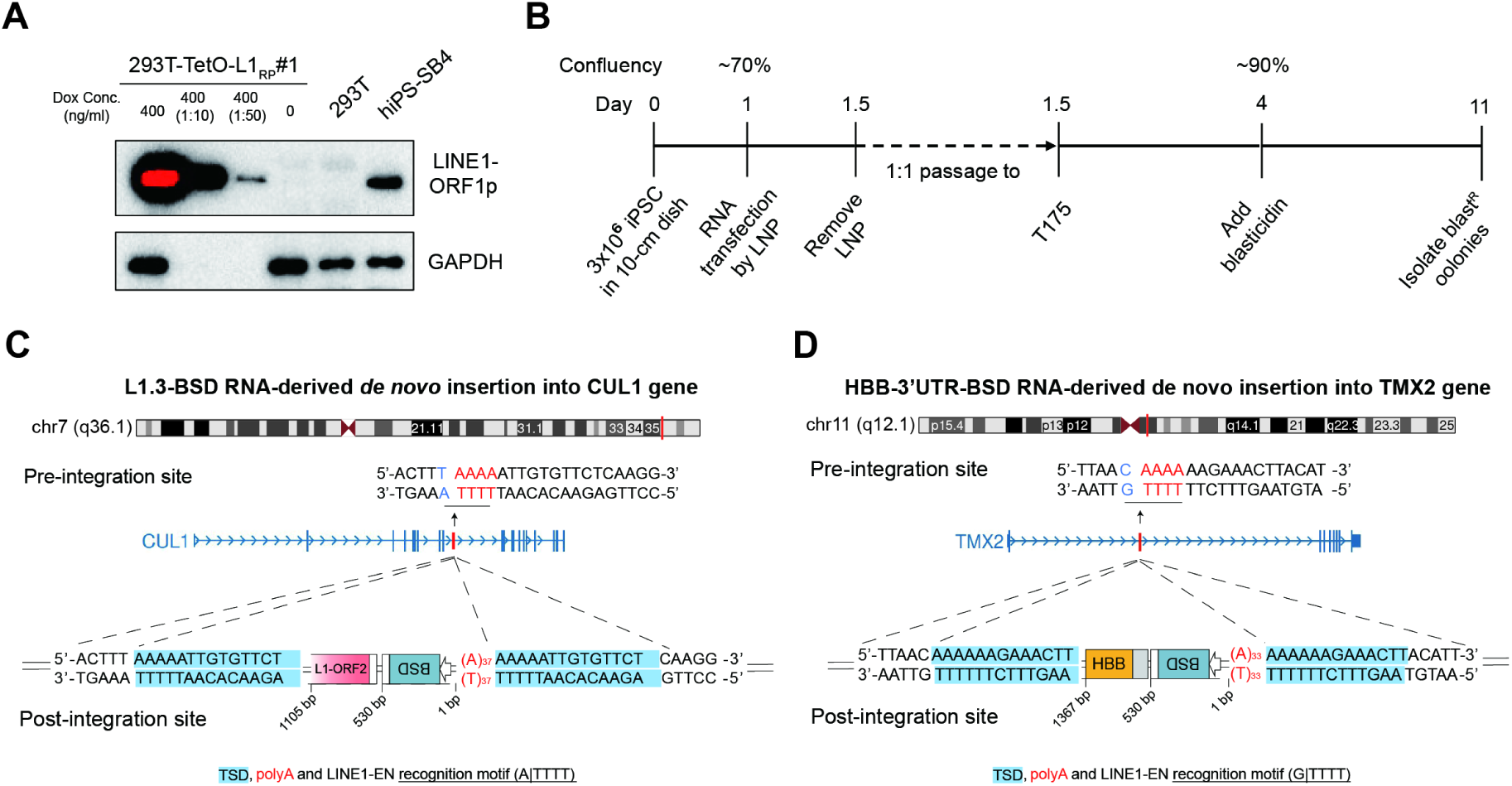
Detection of *cis* and *trans* mobilization events in hiPS cells characterized by endogenous functional L1 expression. (A) Western blot analysis of L1-ORF1p expression in hiPS-SB4 and 293T cells. Identical amounts of protein lysate isolated from Dox-treated 293T-TetO-L1_RP_ #1 cells, HEK 293T cells and hiPS-SB4 cells were loaded on lanes 1, 4, 5 and 6. Different dilutions (undiluted, 1:10, 1:50) of cell lysate isolated from Dox-treated 293T-TetO-L1_RP_ #1 cells were used as positive control for L1-ORF1p expression. The red signal represent overexposure. (B) Experimental workflow of the RNA reporter assay in iPSCs. (C and D) Structures of genomic *de novo* retrotransposition events derived from L1.3-BSD RNA (C) and HBB-3’UTR-BSD RNA (D) in hiPS-SB4 cells. Genomic pre- and post-integration sites are presented. TSDs are highlighted in light blue. PolyA tracts are indicated by red lettering. L1-EN target sequences in the pre-integration sites are underlined. Vertical arrows below pre-integration site indicate L1-EN cleavage sites. The highest bp-number below each insertion indicates the length of the de novo insertion, covering the sequence between the TSDs without the poly(A) tail. (C) Structure of a 5’-truncated, BSD-marked *in cis* L1.3 *de novo* retrotransposition event covering 1105 bp. The insertion occurred into an intron of the CUL1 gene and was captured by ONT WGS sequencing. (D) Structure of a full-length, BSD-marked HBB-3’UTR RNA-derived *in trans* retrotransposition event that inserted into an intron of the TMX2 gene. The insertion covers 1367 bp and was captured by TagMap and PCR. 3’UTR is indicated by a grey rectangle between HBB and BSD.

Transfection of encapsulated HBB-3’UTR-BSD RNA into hiPSCs resulted in the rise of one blast^R^ colony. TagMap-PCR was performed to recover genomic 3’and 5’ junctions of this BSD-marked *trans-*mobilization event that inserted into an intron of the TMX2 gene (Figure 5D). Both *de novo* retrotransposition events isolated from hiPSCs exhibited the hallmarks of L1-mediated retrotransposition, including TSDs, a poly(A) tail at their 3’ ends, and a genomic integration site with a T-rich L1-EN recognition motif (Figure 5C and 5D). The identification of an HBB-3’UTR RNA-derived *trans-*mobilization event that was clearly generated by the protein machinery encoded by functional endogenous L1 loci of the hiPSC genome, underscores the usefulness of the novel RNA-transfection-based retrotransposition reporter system for the enrichment of rare retrotransposition events *in trans*, even in retrotransposition-supporting cell types with endogenous L1 expression levels.

### *Trans-*mobilization of non-autonomous *Alu* and SVA retrotransposons applying the RNA transfection-based reporter system

Given the high efficiency of the RNA transfection-based reporter assay, we compared this system to *in cis* retrotransposition frequencies of the functional human-specific L1 (L1Hs) variants L1.3 and L1_RP_ and *trans* mobilization frequencies of *Alu* and *SVA* retrotransposons with processed pseudogene formation rates of the BSD-marked RNAs presented in Figure 2A. Since identical masses of RNAs were transfected into 293T-TetO-L1_RP_ #1 cells in all reporter assays outlined in Figure S6, intracellular abundance of transfected RNAs varies across the different RNA species due to differences in RNA length. To take this into account, retrotransposition frequencies were compared within the following three groups of marked RNA species characterized by similar RNA lengths: Members of the ‘short’ group range from 700-1314 nts and include BSD-marked RNAs coding for HBB-3’UTR, *Alu*Y^66^, *Alu*Ya5^67^ and ‘Blank’ encoding exclusively the BSD reporter cassette in opposite orientation. ‘Medium’ and ‘long’ groups include BSD-marked RNAs that encode NC-3’UTR and SVA_E^5^ covering 2260-2621 nts, and BSD-marked L1_RP_ (Δ5’UTR)^68^ and L1.3 (Δ5’UTR) mRNA covering 5781 nts, respectively (Figure S6A and Figure S9C).

While plasmid-based reporter assays demonstrated previously that L1_RP_ retrotransposition frequencies exceed L1.3 in HeLa cells by about two-fold^68^, our results obtained from the RNA-transfection-based reporter assay in 293T-TetO-L1_RP_ #1 cells revealed very similar retrotransposition frequencies for L1.3-BSD RNA and L1_RP_-BSD RNA (Figure S6B and C). This finding is consistent with earlier reports demonstrating variability of L1 retrotransposition frequencies between different cell lines^69^ and in different clonal populations of the same cell line^70^. Episome-based retrotransposition reporter assays in HeLa-HA cells showed that *SVA trans-*mobilization rates can exceed processed pseudogene formation frequencies by ∼1 to 300-fold, and that *Alu*Y can be *trans-*mobilized ∼30-fold more efficiently than specific *SVA_F_* elements^3,5,6^.

In contrast, the transfected RNA-based reporter assays in 293T-TetO-L1_RP_ #1 cells indicate that both *Alu*Y and *Alu*Ya5 retrotransposition frequencies are in the same range as HBB-3’UTR *trans*-mobilization rates (Figure S6B) and the difference between retrotransposition frequencies between HBB-3’UTR and *Alu*Y or *Alu*Ya5 is not significant (Figure S6C). This comparability of *trans* mobilization frequencies between the tested *AluY* sequences and the HBB-3’UTR RNA could be due to (1) the retrotransposition-enhancing effect of the 3’UTR when fused to HBB (Figure 2), (2) the reduced retrotransposition efficiency of Pol II-transcribed *Alu* elements compared to those transcribed by Pol III^66^ and/or (3) differences in the ability of the cell types used (HeLa-HA vs. 293T-derived cells) to support *Alu* or mRNA retrotransposition. The *trans-*mobilization frequency of SVA_E RNA was moderately but statistically significantly increased by 1.4-fold compared to NC-3’UTR RNA (Figure S6B and S6C). Blank-BSD control RNA exhibited minimal retrotransposition activity, which was significantly lower than that observed for all other RNAs tested (Figure S6B and S6C).

### Comparison of episome-based versus RNA transfection-based retrotransposition reporter assay in cultured cells

We compared L1-mediated retrotransposition frequencies obtained from the RNA transfection-based reporter assays with those observed using the traditional episome-based reporter assays in 293T-TetO-L1_RP_ #1 cells (Figure 1A and S7B). The CMV promoter-controlled L1.3 (Δ5’UTR)-, L1.3 (Δ5’UTR) EN^−^RT^−^-, HBB-3’UTR-, and GFP-retrotransposition cassettes was inserted into the episomal pCEP4 expression plasmid (Figure S7B) and an mCMV promoter-driven BSD gene interrupted by the γ-globin intron was inserted in opposite orientation at the 3’ end of the coding regions of the respective four sequences-of-interest at the same position as reported for the BSD expression cassette in IVT constructs expressing the corresponding transfected RNAs (Figures S7A and 1A). The functional BSD gene can be stably expressed only if the mRNA of interest is transcribed from its upstream CMV promoter, the intron is spliced out, the BSD-marked mRNA is reverse transcribed and the resulting cDNA including the mCMV-controlled BSD gene is inserted into the genome by the L1 protein machinery (Figure S7A). Equal masses of the different retrotransposition reporter plasmids were transfected into 293T-TetO-L1_RP_ #1 cells, and the cells were processed following the optimized protocol that is similar to the one used for the RNA transfection-based reporter assay (Figure S7C). Among the three plasmid transfection conditions tested, transfection with 8 μg of plasmid DNA using Lipofectamine^TM^ 3000 was found to result in the highest number of retrotransposition events (Figure S7D). Consistent with the *cis*-preference of L1-encoded proteins, the L1.3 reporter encoded by pCEP4-L1.3-mCMV retrotransposed 21 to 770-fold more frequently than the *trans*-mobilized GFP- and HBB-3’UTR sequences expressed from the respective episomal reporter plasmids in 293T-TetO-L1_RP_ #1 cells (Figure S7D and E). *Trans*-mobilization events of HBB-3’UTR-BSD RNA in the RNA transfection-based reporter assay resulted in a ∼344-fold increase when compared to the number of events detected in the episome-based reporter assay using pCEP4-HBB-3’UTR-mCMV under optimized transfection conditions (62+/-63.2 vs 0.18+/-0.4 colonies). The RNA transfection-based reporter assay led also to a ∼2.2-fold increase of the *in cis* L1.3 retrotransposition rate as compared to the episome-based assay (Figure S7D and E). These results indicate that the RNA reporter assay enriches *trans*-mobilization events much more efficiently than the episome-based reporter assay in 293T-TetO-L1_RP_ #1 cells.

To investigate whether the observed differences in retrotransposition efficiencies between the two reporter systems were due to differences in RNA levels serving as substrate for the L1 protein machinery, we performed qPCR to compare the intracellular RNA levels of transfected BSD-marked GFP RNA in the RNA transfection-based reporter assay with the mature, spliced BSD-marked GFP RNA in the episomal reporter assay (Figure S7F). After RNA transfection, the maximum GFP RNA levels were observed at six hours post-transfection but they dropped overtime with a minimum at 72 h post-transfection. In contrast, GFP RNA levels expressed from an episomal plasmid were not detectable before 12 h post-transfection but significantly increased at later times (Fig. S7F). The RNA expressed from the transfected episomes was correctly spliced (Fig. S7G). Thus, although GFP RNA levels expressed from the episomal plasmid exceeded the transfected RNA levels over time (Fig. S7F), the *trans*-mobilization frequencies of the transfected RNAs significantly exceeded the frequencies of the episomally expressed RNAs (Fig. S7D, E; pCEP4-HBB-3’UTR vs HBB-3’UTR RNA: 0.18 vs 82 colonies/flask; pCEP4-NC-3’UTR vs NC-3’UTR RNA: 0 vs 16,5 colonies/flask). Our data suggests a significantly lower processed pseudogene formation frequency after transfection of the episomal reporter plasmids as compared to the RNA transfection-based assay (Fig. S7D, E).

Different cell lines can vary quite significantly in their efficiency for producing L1-mediated retrotransposition events^69^. Since traditionally the majority of episome-based reporter assays were performed in HeLa cells, we compared more rigorously the efficiencies of the conventional retrotransposition assay that uses co-transfection with an L1 plasmid with the retrotransposition assay in transgenic cells carrying a Dox inducible L1 expression cassette. We intended to compare the episome-based retrotransposition *in cis* vs *trans* with RNA-transfection based retrotransposition in *cis* vs *trans* in HA-HeLa cells and in cells of the HeLa-HA-TetO-L1_RP_ #9 cell line harbouring the same dox-inducible L1_RP_ expression cassette as transgene as 293T-TetO-L1_RP_ #1 cells (see methods). As a first step, we assessed whether transfection of the episomal reporter plasmid and/or of the reporter RNA caused toxic effects in the presence (100ng/ml) or absence of Dox. Transfection of BSD-marked RNA into HeLa-HA-TetO-L1_RP_ #9 cells in the presence and absence of Dox caused major toxicity (Data not shown) arguing that ‘*RNA cis vs. trans’* experiments would lead to results that are not meaningful. In contrast, no toxicity was seen in episomal plasmid-based retrotransposition reporter assays in HA-HeLa and transgenic HeLa-HA-TetO-L1_RP_ #9 cells (Fig. S8A) which allowed clarifying which of both cell lines supported retrotransposition *in cis* and *in trans* more efficiently.

To generate episomal retrotransposition reporter constructs demonstrating *trans*-mobilization in HA-HeLa and transgenic HA-HeLa-TetO-L1_RP_ #9 cells, we first generated pCEP4-NC-3’UTR-SV40, pCEP4-HBB-3’UTR-SV40, and pCEP4-GFP-SV40 by replacing the mCMV-BSD expression cassette in the corresponding episomal reporter construct presented in Fig. S7B by the SV40 promoter-driven BSD expression cassette (SV40-BSD) encoded by pJJ101/L1.3^33^ (Figure S8B). We used the SV40 promoter instead of the mCMV promoter because the mCMV promoter exhibited poor expression activity in HeLa-HA cells whereas the SV40 promoter was active in HeLa-HA cells but partially silenced in 293T cells and its derivatives (data not shown). As controls for L1.3 mobilization *in cis*, we used pJJ101/L1.3 and the negative control construct TAMH230A/D702A/L1.3^54^ coding for a retrotransposition-incompetent L1.3 element with mutations in the EN and RT domains of L1 ORF2p (designated as pTAM102/L1.3_EN^−^RT^−^; Figure S8B). To assess if there are differences in the frequencies of L1-mediated retrotransposition *in cis* or *in trans* between HeLa-HA cells and dox-inducible HeLa-HA-TetO-L1_RP_ #9 cells, equal amounts of each of the five episomal reporter constructs were transfected into identical numbers of cells of both cell lines. 4 µg L1 donor plasmid pJM101/L1_RP_Δneo were added to the respective *trans*-mobilization reporter plasmids (Figure S8B) and co-transfected into HeLa-HA cells (Figure S8C). Immunoblot analysis of L1 ORF1p levels in HeLa-HA cells co-transfected with the L1 protein donor plasmid pJM101/L1_RP_Δneo and pCEP4-NC-3’UTR-SV40, pCEP4-HBB-3’UTR-SV40, or pCEP4-GFP-SV40 showed that L1 ORF1p levels were always comparable and that differences in the numbers of blast^R^ colonies between co-transfected reporter constructs were not due to varying levels of overexpressed L1 proteins (Fig. S8D). Dox treatment induced L1 ORF1p expression in HA-HeLa-TetO-L1_RP_ #9 and resulted in significantly increased levels when compared to the co-transfected HeLa-HA cells (Fig. S8D and E). Diagnostic PCRs demonstrated correct splicing of the RNAs expressed from the retrotransposition reporter plasmids (Figure S8F). We found that L1.3 *cis*-retrotransposition frequencies observed in the dual-plasmid transfection system were only 63% of those obtained in the Dox-inducible system (Figure S8G and H). Similarly, *trans*-mobilization frequencies obtained from transfection of the episomal reporter constructs pCEP4-NC-3’UTR-SV40, pCEP4-HBB-3’UTR-SV40, pCEP4-GFP-SV40 and pTAM102-L1.3_EN^-^RT^-^ into HA-HeLa cells were always about 72-78% lower than those observed after transfection into Dox-induced HA-HeLa-TetO-L1_RP_ #9 cells (Fig. S8G and H). To verify that observed differences in retrotransposition rates between different transfection experiments were not resulting from discrepancies in the amounts of BSD-marked RNA in the differently transfected cells, we confirmed the presence of comparable amounts of spliced, BSD-marked RNA in both transfected cell lines by qRT-PCR (data not shown). Because the experimental conditions used for the dual-plasmid transfection-based reporter assay in HeLa-HA cells were consistent with those of a recently published protocol used to demonstrate *trans*-mobilization of SVA retrotransposons and processed pseudogene formation^5^, these data indicate that the Dox-induced HeLa-HA-TetO-L1_RP_ #9 system supports substantially higher *trans*-mobilization frequencies for each of the episomal reporter constructs (Figure S8H), likely due to the uniform L1 expression in the Dox inducible transgenic cells.

In summary, our data show that the RNA transfection-based reporter assay results in increased numbers of *trans*-mobilization events in specific human cell lines and can complement the well-established episome-based reporter assay.

## Discussion

This work reports the development and application of a novel L1-mediated retrotransposition reporter assay in cultured HEK293T cells with the goal to increase the efficiency of detecting rare L1-mediated retrotransposition events including those derived from non-retroviral RNA virus RNAs and avoid potential caveats associated with the episome-based reporter assay. The assay also enables the study of SARS-CoV-2 RNA-derived retrotransposition events by circumventing the toxicity of SARS-CoV-2 infection of cultured cells. The retrotransposition reporter system is based on the transfection of 293T cells transgenic for a Dox-inducible, codon-optimized L1_RP_ element that serves as L1 protein donor, with the 5’ capped and 3’ polyadenylated RNA of interest harboring a BSD expression cassette at its 3′ end in opposite orientation. Blasticidin-resistant cells can only arise if the BSD expression cassette is reverse transcribed into cDNA by L1-encoded proteins and the cDNA is integrated into the host cell genome. In contrast to the traditional episome-encoded reporter cassettes harboring resistance genes controlled by the SV40 promoter that is highly active in HeLa-HA cells, we replaced the promoter with the shorter minimal CMV (mCMV) promoter that is more active in 293T cells with the resulting BSD expression cassette encompassing only 530 bp as compared to the 695-bp BSD resistance gene controlled by the SV40 promoter. A shorter BSD expression cassette should ensure an increase of the number of blast^R^ colonies due to the gain of the number of *de novo* integration events harboring intact and expressed BSD genes. We compared *cis*-retrotransposition frequencies of L1.3 and L1_RP_ mRNAs with the *trans-*mobilization rates of RNAs encoding SARS-CoV-2 NC, GFP, and human β-globin, and the non-autonomous *Alu* and SVA retrotransposons. Consistent with published results obtained with the traditional episomal plasmid-based reporter assay in HeLa-HA cells, the retrotransposition rate of L1 RNA *in cis* was substantially higher than *in trans* mobilization rates of NC, GFP, and β-globin RNA in the same transgenic 293T cell line. Transfected NC, GFP, or β-globin RNAs retrotransposed in cell lines 293T-TetO-L1_RP_ #23 and 293T-TetO-L1_RP_ #1 at frequencies of 2-11 and 13-66 events per 10^6^ transfected cells, respectively (Table 1). L1.3 retrotransposition *in cis* occurred in the same transgenic cell lines at frequencies of 62 and 128 events per 10^6^ transfected cells. We expect that the retrotransposition frequencies that are based on the number of blast^R^ colonies are an underestimate of the actual number of retrotransposition events for the following reasons: i) given the relatively weak mCMV promoter driving BSD expression, only a subset of genomic *de novo* insertions may provide sufficient transcription levels to ensure antibiotic resistance; ii) given the overrepresentation of 5’-truncated L1-mediated retrotransposition events, a relevant number of *de novo* insertions might only include a non-functional 5’-truncated reporter cassette and can therefore not express functional BSD.

The retrotransposition rates of all tested RNA species increased if the SARS-CoV-2 3’UTR sequence was part of the RNA, suggesting that this region contains functional elements supporting retrotransposition *in trans*. We identified a predicted stem loop motif within the 3’UTR sequence as a potential candidate sequence enhancing the interaction of the RNA with the L1 machinery as its deletion decreased retrotransposition frequencies. These findings are consistent with earlier reports demonstrating that in addition to the requirement of a polyA sequence for retrotransposition^35,71^, specific sequence motifs, such as those found in U6 snRNA^72^ and *Alu* elements^66^, enhance the retrotransposition potential of target RNAs. Our data suggest that the SARS-CoV-2 3’UTR makes SARS-CoV-2 subgenomic mRNAs a preferred target for the L1 protein machinery, resulting in increased *trans-*mobilization compared to host-encoded cellular mRNAs lacking this 3’UTR sequence. Since we have used the same subgenomic NC RNA to assess its *trans-*mobilization potential as is found in virus-infected human cells, these results validate our conclusions reported earlier ^38,39^: SARS-CoV-2 subgenomic sequences can integrate into the genome of infected cells by L1-mediated retrotransposition if these cells express sufficient levels of functional L1 proteins to support L1-mediated retrotransposition *in trans* and the cellular environment supports L1-mediated retrotransposition.

Since in our initial experiments, *trans-*mobilization events were only detected in transgenic 293T cells expressing unphysiologically high L1 protein levels from a Dox induced, codon -optimized L1_RP_ transgene, we assessed whether the RNA transfection-based assay could also detect *trans-*mobilizations events in non-transgenic cells expressing exclusively endogenous functional L1 copies. We transfected HBB-3’UTR-BSD RNA into the non-transgenic hiPSC line hiPS-SB4 that expresses endogenous L1 protein levels at a ∼20-to-30-fold lower level than the Dox-induced L1_RP_ level in 293T-TetO-L1_RP_ cells (Fig. 5A) and was reported earlier to support endogenous L1-mediated retrotransposition^48^. Sequence analysis of gDNA isolated from a blast^R^ colony resulting from this transfection experiment identified a *de novo* retrotransposition event that exhibited all hallmarks of L1-mediated retrotransposition (Figure 5). We have also identified an HBB retrotransposition event in non-transgenic MCF7 cells that express low levels of endogenous L1 (unpublished observation). This indicates that the RNA transfection-based retrotransposition reporter system is sensitive enough to detect BSD-marked *trans-*mobilization events not only in genetically modified cells overexpressing unphysiologically high L1 protein levels from a transgene but also in non-transgenic cells expressing proteins from functional endogenous L1 loci.

Our reporter assay enabled clonal expansion of cells harboring BSD-marked *de novo* retrotransposition events for downstream sequencing analysis and validation. Transfected RNA-derived *de novo* retrotransposition events were characterized by ONT WGS of genomic DNA isolated from blast^R^ cells. Isolation of gDNA from blast^R^ selected cells greatly increased WGS sensitivity to detect de novo insertions compared to sequencing of gDNA from bulk samples. The WGS data were extended by the optimized TagMap method with PCR that can capture both flanks of integrants as further validation.

The identified, transfected RNA-derived *de novo* insertions were defined as L1-mediated retrotransposition events based on the following criteria: (i) genomic de novo insertions derived from exogenous transfected RNA were only detected if functional L1s were expressed which is consistent with our previous results^38^; Numbers of blast^R^ *de novo* insertions were reduced by the presence of L1 RT inhibitiors or abolished if the RNA was co-transfected with an L1 protein donor plasmid expressing enzymatically inactive L1 mutant proteins in non-transgenic 293T cells (Figure S2); (ii) sequencing revealed TSDs flanking the de novo insertion, the presence of a poly-A sequence at the insertions 3’ end, and integration into an L1 endonuclease consensus target sequence^73^.

The classical episome-based L1 retrotransposition reporter assay, originally described by Moran and colleagues^25^, is employed to date to study L1 retrotransposition *in cis*^50,68^ and formed the basis for investigating L1-mediated *trans*-mobilization of *Alu*^4,48,66,70^ and *SVA* elements^5,6^. However, only few studies have applied the episome-based retrotransposition reporter system to investigate L1-mediated *trans*-mobilization of RNA-Pol II genes leading to processed pseudogene formation: A systematic study by *Wei et al.2001*^3^ addressed processed pseudogene formation frequencies in HeLa cells using the dual plasmid-based retrotransposition reporter assay. In these assays, 6×10^6^ HeLa cells were plated per T175 flask and transfected with a total amount of 30 µg plasmid DNA. Three episomal reporter plasmids encoded sequences of the plasminogen activator inhibitor 1 (PAI1) gene. Each of the three sequences was marked with a neomycin resistance expression cassette (*mneoI*). In this experimental setting, the different PAI1 sequences were *trans*-mobilized at frequencies of 1 to 6 x10^-6^ (8-35 neo^R^ colonies/T175 flask). In more recent studies applying the dual episome-based reporter assay the *mneoI*-tagged EGFP gene was *trans-*mobilized in HA-HeLa cells at frequencies of 1.2 x10^-6^ (2.3 neo^R^ colonies /T75 flask)^6^ and 4 x10^-6^ (1 neo^R^ colony/well of 6-well plate)^66,69^, respectively.

The RNA transfection-based reporter system produced in 293T-TetO-L1_RP_ cells *trans*-mobilization rates of the BSD-marked NC-, GFP- and HBB RNAs ranged from 13.4 to 66.36 x10^-6^ (29.5 to 146 blast^R^ colonies/T75 flask). The inclusion of the SARS-CoV-2 3’UTR sequence further increased *trans-*mobilization frequencies to 39 - 98 x10^-6^ (Table 1). Although it is challenging to compare *trans-*mobilization efficiencies resulting from both experimental settings that differ in several parameters (e.g RNA PolII genes tested, antibiotic resistance gene, amounts of transfected nucleic acids etc.), the experimental setting in 293T-TetO-L1_RP_ #1 cells used for the RNA transfection-based reporter assay resulted in retrotransposition frequencies of RNA-Pol II genes that exceeded those reported for the dual episome-based reporter assay in HeLa cells reported previously^3,69^. The observed higher *trans*-mobilization frequencies after RNA transfection are likely attributable to two factors: (1) increase of overall L1 expression in L1_RP_-transgenic 293T and/or HeLa-HA cells relative to co-transfected non-transgenic HeLa-HA cells (Figure S8D); and (2) the limited fraction of cells co-transfected with both L1 protein donor and reporter plasmids, resulting in functional L1 expression in only a subset of cells and greater cell-to-cell heterogeneity in L1 expression. This assumption is supported by our studies comparing the episomal retrotransposition reporter assay with reporter constructs pCEP4-NC-3’UTR-SV40, pCEP4-HBB-3’UTR-SV40, and pCEP4-GFP-SV40 in both HA-HeLa cells and transgenic HeLa-HA-TetO-L1_RP_ #9 cells characterized by dox-induced L1_RP_ overexpression. HeLa-HA cells expressing the L1_RP_ transgene showed an about 4-fold increase in *trans*-mobilization rates when compared to non-transgenic HeLa-HA cells co-transfected with the L1_RP_ protein donor plasmid (Figure S8). The Dox-inducible cell lines 293T-TetO-L1_RP_ #1 and HeLa-HA-TetO-L1_RP_ #9 were developed to overcome the limitations of the episomal reporter assays and provide a useful alternative and complementing resources for L1 retrotransposition reporter assays. The transfected RNA-based reporter system using the mCMV-BSD reporter cassette is compatible with 293T cells (the mCMV promoter is functional in this cell type but non-functional in HeLa cells) whereas the episome-based reporter system using the SV40-BSD reporter cassette is compatible with HeLa cells (SV40 promoter is functional in HeLa cells but not in 293T cells). Thus, the RNA transfection-based reporter assay in 293T cells expands the spectrum of cell types facilitating the efficient detection of *trans-*mobilization events.

The episome-based retrotransposition reporter assay requires that the RNAs of interest are transcribed from the transfected plasmids, properly spliced, exported to the cytosol, and capped and polyadenylated before the RNA becomes a substrate for retrotransposition by the L1 machinery. Each of these steps is essential and can introduce potential variability, underscoring the complexity of using episomal reporter constructs to study L1 retrotransposition in cultured cells. For instance, differences in the polyadenylation between different mRNA species which is difficult to control applying the episome-based reporter assays, can directly affect their retrotransposition frequencies^35,71,74^. In contrast, the RNA generated in the RNA transfection-based reporter assay is uniformly capped, contains a uniform polyA tail (150 nt in this work), and is directly delivered into the cytosol via the endosome escape pathway. This facilitates the study of retrotransposition of strictly defined RNA molecules and the effect of specific RNA features and modifications on L1-mediated retrotransposition by applying this novel straightforward assay. Dox-inducible L1 expression cell lines, such as 293T-TetO-L1_RP_ #1 and HeLa-HA-TetO-L1_RP_ #9, were developed to overcome the transient and heterogeneous plasmid-encoded L1 expression of the traditional dual-plasmid-transfection-based reporter assay and to achieve higher *trans-mobilization* frequencies. Ongoing studies in our laboratory have further demonstrated the application of this RNA-based reporter assay in Dox-inducible L1-expressing PC9 and PA-1 cells, suggesting that this assay can be adapted to additional cell types (Data not shown). Using these transgenic cell lines in the context of both the RNA transfection-based reporter assay or the episomal plasmid-based reporter assay will provide a useful alternative, complementing and expanding the toolbox for the study of L1-mediated *trans*-mobilization events.

The RNA transfection-based retrotransposition reporter system described in this work represents an efficient assay to generate and study *trans-*mobilization of any polyadenylated RNA, including both endogenous cellular RNA and exogenous RNA, and provides an additional method to study L1 biology and the role of L1-mediated retrotransposition in the development of human disease.

## Method

### Plasmid cloning

To construct the homology repair template for the knock-in of the Dox-inducible L1 expression cassette, the pUCM-AAVS1-TO-hNGN2 (Addgene #105840) donor construct was digested with NotI-HF (NEB R3189S) and PacI (NEB R0547S) to excise the hNGN2-coding fragment tand replace it by a codon-optimized L1_RP_ sequence^46^ which was PCR-amplified from pBS-L1PA1-CH-mneo (Addgene plasmid #51288; gift from Astrid Roy-Engel, Tulane University Health Sciences Center, New Orleans, LA). The linearized pUCM-AAVS1-TO backbone and the L1 fragment were assembled through Gibson assembly to finally construct pUCM-AAVS1-TetO-L1_RP_.

To generate the DNA templates for *in vitro* transcription (IVT), the 2.6 kb expression vector pGS-IVT was synthesized (Genewiz Germany GmbH). pGS-IVT was linearized by digestion with restriction enzymes Esp3I (NEB, R0734S) and AscI (NEB, R0558S). Subsequently, a T7-NC-3’UTR-BSD-mCMV-coding fragment was generated by PCR and assembled with the linearized plasmid using Gibson assembly to create the pGS-T7-NC-3’UTR-BSD-mCMV expression plasmid expressing NC-3’UTR-BSD-mCMV RNA. To generate the different IVT templates for the synthesis of NC-BSD-, GFP-BSD-, GFP-3’UTR-BSD, HBB-BSD-, HBB-3’UTR-BSD- and L1.3-BSD RNA (Figure 2) and of AluYa5-BSD- AluY-BSD, SVA_E-BSD and L1_RP_-BSD RNA (Figure S6), the DNA fragments of the respective sequences-of-interest were PCR-amplified. After removal of the NC-3’UTR fragment from pGS-T7-NC-3’UTR-BSD-mCMV by digestion with XbaI (NEB, R0145S) and SmaI (NEB, R0141S), the different PCR products coding for the different RNAs of interest were ligated into the XbaI/SmaI-digested backbone using Gibson assembly resulting in the IVT constructs generating the RNAs shown in Figure 2 and Figure S6. pT7-Blank-BSD-mCMV expressing Blank-BSD RNA (Figure S6) was constructed by removing the AluY-coding fragment from pT7-*Alu*Y-BSD-mCMV by PspOMI (NEB, R0653S) digestion followed by gel extraction and T4 ligation (NEB, M0202S).

As a first step to generate L1 protein donor plasmids pGS-CMV-L1_RP_-tdTom-PGK and pGS-CMV-L1.3_EN^-^RT^-^-tdTom-PGK, pGS-IVT was digested using SapI (NEB, R0569S) and Esp3I (NEB, R0734S) to preserve only pUC ori and AmpR sequences. Subsequently, the codon-optimized L1_RP_ element^46^ (derived from pUCM-AAVS1-TetO-L1_RP_) and the L1.3 double mutant (L1.3_EN^-^RT^-^, derived from pTAM102/L1.3_EN^-^RT^-54^) that are both controlled by the CMV promoter were PCR-amplified and PCR products were inserted into SapI/ESP3I-digested pGS-IVT using Gibson assembly. Both resulting plasmids were then digested with HpaI (NEB, R0105S) cleaving downstream of the respective CMV-L1 expression cassette, and a PGK-tdTomato expression cassette generated by PCR was inserted in the opposite orientation relative to the CMV-L1 cassette leading to the pGS-CMV-L1_RP_-tdTom-PGK and pGS-CMV-L1.3_EN^-^RT^-^-tdTom-PGK plasmids.

To generate episomal retrotransposition reporter constructs that are functional in 293T-TetO-L1_RP_ cells, pJJ101/L1.3^75^ was digested with XbaI to remove the BSD-marked L1.3 retrotransposition reporter cassette (L1.3-BSD [interrupted by ɣ-globin intron]-SV40p-SV40_poly(A)) and replaced with reporter cassettes consisting of the following modules: sequence of interest-BSD (interrupted by ɣ-globin intron)-mCMV-β globin_poly(A). Sequences of interest include L1.3 (Δ5’UTR), L1.3_EN^-^RT^-54^ (Δ5’UTR), HBB-3’UTR, NC-3’UTR and GFP. The resulting episomal constructs are termed pCEP4-L1.3-mCMV, pCEP4-L1.3-EN^-^RT^-^-mCMV, pCEP4-HBB-3’UTR-mCMV and pCEP4-GFP-mCMV. To generate episomal retrotransposition reporter constructs that are functional in HeLa-HA-TetO-L1_RP_ #9 cells, L1.3 sequence was excised from pJJ101/L1.3 by digestion with NotI and BstZ17I and replaced by the NC-3’UTR, HBB-3’UTR and GFP coding sequences, respectively. The resulting plasmids were termed pCEP4-NC-3’UTR-SV40, pCEP4-HBB-3’UTR-SV40 and pCEP4-GFP-SV40.The described Gibson assemblies were performed using NEBuilder HiFi DNA Master Mix (NEB E2621S), and PCRs were performed using Q5 High-Fidelity DNA Polymerase (NEB, M0492L).

### Cell line construction and cultivation

293T cells were acquired from ATCC (CRL-3216) and cultured in DMEM supplemented with 10% Cosmic Calf Serum (HyClone, SH30087.04), penicillin-streptomycin (Gibco, 15140) and 2 mM L-glutamine (MP Biomedicals, IC10180683). Transgenic 293T cell lines carrying the doxycycline-inducible L1_RP_ expression cassette in the AAVS1 locus were generated using a previously established protocol^76^. Briefly, 0.5 × 10^6^ 293T cells were seeded on a 10-cm dish. One day after seeding, cells were co-transfected with 4 μg pUCM-AAVS1-TetO-L1_RP_ donor construct and 2 μg pX330-sgAAVS1 vector (Addgene plasmid # 85802) using Lipofectamine™ 3000 Transfection Reagent (Invitrogen, L3000001) according to the manufacturer’s instructions. Cells were sorted at 48 h post-transfection for the expression of mCherry to isolate ∼100 single cells that were seeded in 96-well plates. This population was cultured in the presence of 1 µg/ml puromycin (Sigma P7255) until cell colonies appeared. QuickExtract Kit (Biosearch, Technologies QE09050) was used according to manufacturer’s instructions to prepare genomic DNA for PCR analysis testing for the presence of the genomic transgene of interest. Genomic DNA of at least thirty colonies were screened for successful targeting using PCR genotyping to confirm the insertion of the codon-optimized L1_RP_ element in the AAVS1 locus. Finally, clone 293T-TetO-L1_RP_ #1 and clone 293T-TetO-L1_RP_ #23 were selected to be used in this study.

HeLa-HA cells (provided by John V. Moran, University of Michigan Medical School) were cultured in DMEM supplemented with 10% fetal calf serum, penicillin-streptomycin (Gibco, 15140) and 2 mM L-glutamine (MP Biomedicals, IC10180683). A HeLa-HA cell line carrying doxycycline-inducible L1_RP_ expression cassette as a transgene in the AAVS1 locus was generated using a protocol similar to the one used to construct cell lines 293T-TetO-L1_RP_ #1 and 293T-TetO-L1_RP_ #23. Briefly, 1 × 10^5^ HeLa-HA cells were seeded per well of a 12-well plate and co-transfected with 0.7 μg pUCM-AAVS1-TetO-L1_RP_ donor construct and 0.3 μg pX330-sgAAVS1 vector DNA (Addgene plasmid # 85802) one day after seeding using Lipofectamine™ 3000 Transfection Reagent (Invitrogen, L3000001) according to the manufacturer’s instructions. Cotransfected cells of each well were passaged into a 10-cm dish at 48 h post-transfection and allowed to recover for 4 days. Cells were then subjected to puromycin selection for an additional 7 days by changing the media into puromycin-containing (1 µg/ml; Sigma, P7255) HeLa-HA cultivation medium. Then, ∼100 single puromycin resistant cells were sorted and isolated by transferring them into individual wells of 96-well plates. QuickExtract Kit (Biosearch, Technologies QE09050) was used to prepare genomic DNA for PCR analysis testing for the presence of the genomic transgene of interest. gDNAs of at least 30 individual colonies were screened for successful targeting by PCR genotyping to confirm the insertion of the L1 _RP_ sequence in the AAVS1 locus. The screening resulted in the identification of clone HeLa-HA-TetO-L1_RP_ #9 that was used in this study.

hiPS-SB4 cells^48^ were cultured in mTeSR™ Plus (StemCell Technologies, 100-0276) with penicillin-streptomycin (Gibco 15140) on Matrigel (Corning 354234)-coated plates. Briefly, cultured cells are first washed with DPBS, followed by incubation with Versene for 3 minutes to facilitate detachment. After digestion, Versene is removed, and the cells are gently dislodged by washing with culture medium. The cell suspension was then transferred to a new culture plate. To perform the RNA transfection-based retrotransposition reporter assay, cells were dissociated into a single-cell suspension using TrypLE (Gibco, 12604039) according to the manufacturer’s instructions. The subcultured cells were maintained in standard hiPS-SB4 medium supplemented with ROCK inhibitor (Tocris, 1254), which was withdrawn 24 h after passaging.

### In vitro transcription (IVT)

The linear DNA templates for IVT were generated by PCR amplification from the respective plasmid templates using Q5 High-Fidelity DNA Polymerase (NEB, M0492L). PCR primers used were primer IVT-F (ARCA) for ARCA IVT and IVT-F (CleanCap-AG) for CleanCap IVT targeting the 5’ end of the T7 promoter, and primer IVT-R targeting the 3’ end of the BSD reporter cassette with overhangs of 150 Ts. To get rid of the circular plasmid templates in the final PCR product, which have the potential to cause abnormally long RNAs during IVT, the PCR product was column-purified (Omega, D6492-02) and subjected to 2 h DpnI (NEB, R0176S) digestion, which removes methylated plasmid DNA while maintaining the unmethylated PCR product intact. Then, the products were treated with Proteinase K (NEB, P8107S) for 30 min at 40 °C, and Proteinase K was inactivated at 75 °C for 20 min. Finally, the PCR products were column-purified again and verified by agarose gel electrophoresis.

In vitro transcribed mRNAs were synthesized by mMESSAGE mMACHINE™ T7 ARCA cap Kit (Invitrogen; AM1345) for experiments performed in 293T-TetO-L1_RP_ #23 cells and mMESSAGE mMACHINE™ T7 CleanCap AG kit (Invitrogen; A57620) for those performed in 293T-TetO-L1_RP_ #1 cells using manufacturer’s protocol. The incubation time was extended to 2 h to maximize the yield. Subsequently, the mRNA preparations were treated with DNase (provided in the same kit) for 30 min at 37 °C. 1 µl of each RNA product was mixed with RNA loading dye (NEB, B0363S) following the manufacturer’s protocol and separated on a 1.5% TBE agarose gel by electrophoresis to validate the expected RNA lengths (Figure S9). Subsequently, the RNA preparations were finally recovered by column purification (NEB, T2040L).

### Western blot analysis

To optimize and verify the doxycycline (Dox) inducible L1_RP_ expression, 1.4 x 10^5^ 293T-TetO-L1_RP_ #1 or #23 cells (Figure 1), or 5.5x 10^4^ HeLa-HA-TetO-L1_RP_ #9 cells (Figure S8E) were seeded per well of a 24-well plate supplemented with the indicated Dox concentrations. 24 h later, 120 µl 2x Laemmli buffer (Bio-Rad, #1610737) with β-mercaptoethanol was used to lyse the cells, and the lysate was heated at 95 °C for 20 min. Subsequently, samples were centrifuged at 16,000 g for 7 min, and 10 µl supernatant was separated by SDS-PAGE on a gel (Bio-Rad, #456-1094 or #456-1096). After gel electrophoresis, separated proteins were transferred to a PVDF membrane (Bio-Rad, #1704272) using the Trans-Blot® Turbo™ Transfer System (Bio-Rad, #1704150). Subsequently, the membrane was blocked with 5% milk in TBST and stained with anti-L1-ORF1p antibody (MilliporeSigma, MABC1152) at 1:1000 dilution or anti-GAPDH antibody (GeneTex, GTX627408) at 1:1000 dilution. Goat anti-mouse antibody (Calbiochem, #401253) was used as secondary antibody at 1:10000 dilution. The membrane was finally incubated with ECL substrate (Bio-Rad, #1705060) and imaged with ChemiDoc Imaging System (Bio-Rad, #12003153).

### RNA transfection-based retrotransposition reporter assays

To conduct the RNA-transfection-based retrotransposition reporter assay in transgenic 293T-TetO-L1_RP_ cells, 2.2 × 10^6^ cells were seeded in a T75 flask and cultured in P/S-free medium supplemented with 400 ng/ml Dox (P/S-Dox+ media). One day later, 20 µg of the respective RNA species were transfected using the Lipofectamine MessengerMAX (Invitrogen, LMRNA008) following the manufacturer’s instructions. 12 h post-transfection, lipofectamine was removed and cells were cultivated again in P/S-Dox+ medium. Dox was withdrawn 4 days after transfection by incubating cells in P/S+Dox- (normal) medium. Transfected cells were cultured in the normal medium to recover for 1-2 days to reach 80% confluency if necessary. Then, the cells were subjected to blasticidin selection. The selection started with 2 µg/ml blasticidin for the first day and 4 µg/ml blasticidin for the following days. The medium was replaced every 2 to 3 days during blasticidin selection. Approximately 14 days post-transfection, blast^R^ cell colonies appeared and grew to a visible size, and the number of colonies was counted under a microscope. To assess *in cis* retrotransposition rates, L1-BSD RNA and L1_RP_ -BSD RNA were transfected in the absence of Dox. As a negative control for L1-mediated retrotransposition *in trans*, identical amounts of NC-3’UTR-BSD RNA were transfected into transgenic 293T-TetO-L1_RP_ cells cultivated in the absence of Dox, while all other cultivation conditions remained the same.

To perform transient co-transfection experiments in 293T cells (Figure S2B), 1.8 × 10^6^ cells were seeded in a T25 flask in P/S- medium. One day later, 6.7 µg L1 protein donor plasmids pGS-CMV-L1_RP_-tdTom-PGK or pGS-CMV-L1.3_EN^-^RT^-^-tdTom-PGK were transfected using 20 µl Fugene X-tremeGENE™ 9 lipofectamine (Roche, XTG9-RO) according to the manufacturer’s protocol. One day later, 2.2 × 10^6^ transfected cells were trypsinized and seeded in T75 flasks to perform RNA transfection-based reporter assays following the same protocol as described above.

The RNA transfection-based reporter assays in hiPS-SB4 cells were conducted by transfecting mRNAs encapsulated in lipid nanoparticles (LNPs). Briefly, all IVT-generated mRNA samples were stored at -80 °C and thawed on ice prior to use. LNPs encapsulating mRNA were formulated using a simple hand-mixing method by adding the aqueous phase to the ethanol phase, followed by vortexing for 30 seconds. The organic phase was prepared by dissolving a proprietary lipid mixture (formulation pending patent). The aqueous phase consisted of mRNA in 10 mM citrate buffer (pH 3.0, Fisher Scientific). The ethanol-to-aqueous phase volume ratio was 3:1, and the lipid-to-mRNA weight ratio was maintained at 10:1. For transfection, mRNA-LNPs were directly applied to cells without additional dialysis.

To conduct RNA transfection-based reporter assays in hiPS-SB4 cells, 3 × 10^6^ cells were seeded onto a 10-cm dish in medium (without P/S) supplemented with ROCK inhibitor. After 24 h, 45 µg of LNP-packaged RNA was transfected into the cells. 12 h post-transfection, the cells were dissociated using TrypLE and all reseeded into a T175 flask in medium containing ROCK inhibitor and P/S. Next day, the medium was replaced to remove the ROCK inhibitor, and cells were maintained in standard culture medium for four additional days, with medium changes every 48 h. Subsequently, blasticidin (4 µg/ml) was added for selection, which was carried out over one week. Finally, the genomic DNA of the blast^R^ clones were extracted for ONT WGS or TagMap sequencing.

### Nucleic acid extraction

The method for extraction of genomic DNA is adapted from a previous publication^77^. Firstly, 3 × 10^6^ cells at maximum were resuspended in 50 µl PBS. Then, 500 µl PK lysis buffer (50 mM Tris pH 8.0, 0.1 M EDTA, 0.1 M NaCl, 1% SDS) with Proteinase K (Promega, V302B) were added to the cell suspension and the lysate was vortexed for 5 s to homogenize. Cells were lysed overnight at 55 °C. On the next day, 3 µl RNase cocktail (Invitrogen, AM2286) was added and mixed well by vortexing for 5 s. The lysate was incubated at 37 °C for 2 h to degrade RNAs in the sample. Subsequently, 250 µl saturated NaCl was added, and the sample was vortexed for 5 s, followed by chilling on ice for 10 min. The mixture was then centrifuged at 16,000 g for 10 min. After centrifugation, the supernatant was carefully decanted into an Eppendorf tube containing 600 µl isopropanol. By inverting the tube to mix, the DNA formed a string-like precipitate. Next, precipitated DNA was centrifuged down at 16,000 g for 2 min. The supernatant was discarded, and 1 ml 70% ethanol was added to wash the DNA. Subsequently, the DNA was spun down again at 16,000 g for 2 min, followed by discarding the supernatant and opening the cap to air dry the DNA pellet. Finally, the DNA was dissolved in H_2_O and stored at -20 °C.

Extraction of cellular RNA was achieved by using Trizol (Invitrogen, 15596026) following the manufacturer’s instructions. Extracted RNA was stored at -80 °C.

### Nanopore DNA sequencing and analysis

1 µg of high-molecular genomic DNA isolated from blast^R^ cells derived from transfection of each of the seven different RNA species (Groups, Table 2) was used for ligation-based library construction and barcoding (ONT, SQK-NBD114). Then, the library was loaded on R10 PromethION Flow Cell (FLO-PRO114M) and sequenced on PromethION 24 sequencer for 72 h. The raw data was run on MinKnow (v24.02) for initial analysis like base-calling. The raw reads of Nanopore sequencing were first mapped to the corresponding BSD-mCMV template sequence without the 150 polyA using Minimap2^78^ with parameters “-p 0.8 -ax map-ont”. The reads that mapped to the BSD-mCMV template sequence were extracted and then aligned to the human reference genome version GRCh38 (hg38) by the University of California, Santa Cruz (UCSC) BLAT tool^79^ to further verify. The TSD, polyA tract, and L1-EN recognition motif were manually analyzed in SnapGene software (www.snapgene.com). The detailed codes can be found at https://github.com/QiLiu-WI/RNA_reporter.

### TagMap library construction and sequencing analysis

The method of TagMap (Tagmentation-based mapping) library construction was adapted from previous publications^39,61,80^. The transposome was first assembled by mixing equimolar amounts of Tn5 (Diagenode, C01070010) and annealed adaptor oligos (Adaptor A in the Illumina Nextera system) together, followed by incubation at 37 °C for 30 min. Then, the transposome was diluted to 1.3 µM using protein stocking buffer (10 mM Tris-HCl pH=8 and 50% (v/v) glycerol). For genomic DNA tagmentation, 0.5 µl of 1.3 µM transposome was used for 200 ng DNA in a 20 µl system. The reaction was conducted at 55 °C for 10 min followed by adding 4 µl 0.2% (w/v) SDS to strip off the Tn5 from DNA. To enrich the integration junctions, we performed 15-20 cycles of PCR1 using primer BSD-TagMap-F targeting the 3’ sequence of the BSD expression cassette with overhangs of the Illumina Nextera Adaptor B sequence and primer A-i5-idx targeting the Adaptor A sequence with i5-index as overhangs. Then, the product of PCR1 was amplified by doing 15-20 cycles of PCR2 using primer FC2 targeting the i5 end and primer B-i7-idx targeting the Adaptor B sequence with i7-index as overhangs. The PCR2 product was then beads-purified by using 0.8x AMPure XP Beads (Beckman, A63880) subjected to another two cycles of PCR using Illumina p5 and p7 primers to tease out small concatemers. Then, the product was cleaned up again using AMPure beads (0.8x) and loaded on a 1.5% agarose gel for sizing 0.5-1 kb fragments using PippinHT (Sage Science; HTP0001). A final AMPure beads purification step was conducted, and the library was subjected to NovaSeqSP for 50 bp × 50 bp (for single clone samples) and 270 bp × 50 bp (for bulk samples) paired-end sequencing. KAPA HiFi HotStart MasterMix was used (KAPA, KK2602) for all the PCRs mentioned above.

To conduct TagMap sequencing analysis, read pair 2 (BSD read) from the paired-end FASTQ files was trimmed at the 5’end to remove the first 18 base pairs due to consistently low sequencing quality in that region. This is caused by the low complexity, as all reads start with the same primer sequence. We next mapped read pair 2 to the part of the IVT template sequence downstream of the BSD primer binding site without polyA using Bowtie^81^. The names of the successfully mapped read pair 2 were then captured, and the corresponding read pair 1 (human read) were extracted from the read pair 1 FASTQ file. Subsequently, these read pair 1 sequences were mapped to the human GRCh38 genome using Burrows-Wheeler Aligner (BWA)^82^. Alignments with a MAPQ score greater than 20 were retained, and only primary alignments were included by filtering out unmapped and secondary alignments. The final filtered SAM files were subjected to clustering, where all reads within 500 bp of each other are grouped as originating from a single integration. This is because the library was sized for a 0.5 kb to 1 kb range, so the distance between reads from the same integration should not exceed 500 bp. The read closest to the integration site was chosen as the representative read, and their mapping positions on the genome were output as a BED file. Finally, the BED file was intersected with the human genome GTF file to annotate the genomic context of each potential integration site. For the detailed scripts, please visit https://github.com/QiLiu-WI/RNA_reporter.

### PCR to capture the 5’ junctions of *de novo* retrotransposition events

To capture the 5’flanks of BSD-marked *de novo* insertions based on TagMap sequencing data, external primer 1 (Ex-1) was designed at the read pair 1 (read on human end) region, and external primer 2 (Ex-2) was designed 0.5-1 kb upstream (or downstream) of the read pair 1 if the integration occurred on the positive (or negative) strand. In the case of single clone samples, Ex-1 and Ex-2 were used for amplifying the entire *de novo* insertion. The AccuPrime™ Taq DNA Polymerase System (Invitrogen, 12346086) was used for PCR in this scenario. For bulk sample, another two internal primers in BSD regions were designed (Internal primer1 and 2, In1 and In2). Ex-1 was paired with In1 for capturing the 3’ flank of the integration, while Ex-2 was paired with In2 for capturing the 5’ flank of the insertion. Phusion High-Fidelity DNA Polymerase (Thermo Scientific, F565) was used for the PCR in bulk samples (Figure 4B).

### Cell staining

The procedure of Immunofluorescence (IF) staining for L1-ORF1p expression was described previously^38^. To stain the blast^R^ 293T-TetO-L1_RP_ cells, cells were fixed with neutral buffered formalin for 30 min at room temperature. The cells were then washed with tap water and stained with 0.1% (w/v) crystal violet (MilliporeSigma, HT90132) for 30 min at room temperature. Finally, the cells were rinsed with water and air-dried.

## Data Availability

All ONT WGS sequencing data and TagMap sequencing data have been deposited in the Sequence Read Archive (SRA) under accession number <u>PRJNA1389816</u>. Detailed metadata descriptions for these sequencing files are also provided in the supplementary files.

## Author contributions

Project design by Q.L., L.Z., and R.J.; experiment execution and data analysis by Q.L., L.G., L.Z., Z.Z., Y.S., T.K., Y.S., X.G., Y.W, Y.L., G.G.S. and R.J.; project supervision and funding acquisition by R.J.; manuscript preparation by Q.L., L.Z., G.G.S., and R.J. with suggestions from other co-authors.

## Supporting information

Integrations captured by Nanopore

Integration full assembly captured by PCR

## Acknowledgments

We thank Daniel Griffith Anderson from MIT for his support of this work and for allowing his student Yanshu Shi to contribute to the experiments. We thank all members of R.J.’s laboratory for their support. We are also grateful to George Bell from BaRC at the Whitehead Institute for his suggestions on the manuscript.

## Supplementary Methods

### Quantitative Reverse Transcription Polymerase Chain Reaction (RT-qPCR)

500 ng of Trizol-extracted total RNA were used for reverse transcription into complementary DNA (cDNA) using the 5X RT Master Mix (Quantabio, 95047) according to the manufacturer’s protocol. The cDNA was subjected to 2×SYBR Green Pro Taq HS Premix (Thermo Fisher, 4385618) for qPCR. The reactions were conducted on a CFX384 Touch Real-Time PCR Detection System (BioRad). Each qPCR reaction was performed in three replicates to ensure the reproducibility and accuracy of the results. The amplification conditions were as follows: an initial denaturation at 95 °C for 3 minutes, followed by 40 cycles of 95 °C for 10 seconds and 60 °C for 30 seconds. BSD-specific primers (BSD-F/R) were used to quantify the RNA entrance level, while the human tubulin gene (TUBB, TUBB-F/R) was used as the internal reference gene, and relative expression levels were calculated using the 2^-ΔCt^ method.

### Western blot analysis to characterize transient L1 protein donor expression

The following procedure was performed to compare L1-ORF1p expression levels in HeLa-HA cells after co-transfection of the L1 protein donor construct pJM101/L1_RP_Δneo with retrotransposition reporter plasmids pCEP4-GFP-SV40, pCEP4-HBB-3’UTR-SV40, or pCEP4-NC-3’UTR-SV40 (Figure S8D). One day after plating of 7.5 x 10^5^ HeLa-HA cells per T75 flask, 4 µg L1 protein donor plasmid pJM101/L1_RP_Δneo were separately transiently co-transfected with 4 µg of each of the three retrotransposition reporter plasmids. In a parallel approach, 4 µg pJJ101/L1.3 were co-transfected with 4 µg pCEP4. Cells were harvested two days after co-transfection. 7.5 x 10^5^ HeLa-HA-TetO-L1_RP_ #9 cells were also plated per flask, dox (100ng/ml)-induced at 24 h after plating the cells, and cells were harvested after 2 days of dox-induction. Cells of each T75 flask were harvested by trypsinization at 2 days after cotransfection, lysed with RIPA lysis buffer (25mM Tris, pH 8, 137mM NaCl, 1% glycerol, 0.5% sodium deoxycholate, 1% Nonidet P-40, 2mM EDTA, pH 8, 0.1% SDS, and protease inhibitors), and lysates were cleared by centrifugation. Except for cell lysate from Dox-induced HeLa-HA-TetO-L1_RP_ #9 cells, 20 μg of each protein lysate were boiled in Laemmli buffer, loaded on 12 % polyacrylamide gels, subjected to SDS-PAGE, and electroblotted onto nitrocellulose membranes. In the case of HeLa-HA-TetO-L1_RP_ #9 cells, only 1 μg of lysate was loaded per lane. After protein transfer, membranes were blocked for two hours at room temperature in a 10% solution of non-fat milk powder in 1x PBS-T (137 mM NaCl, 3mM KCl, 16.5 mM Na_2_HPO_4_, 1.5 mM KH_2_PO_4_, 0.05 % Tween 20 (Sigma)), washed in 1xPBS-T, and incubated overnight with the respective primary antibody at 4°C. To detect L1 ORF1p, the polyclonal rabbit-anti-L1ORF1p antibody #984^5^ was used in a 1:2000 dilution in 1xPBS-T containing 5% milk powder. Membranes were washed thrice in 1xPBS-T and incubated with an HRP-conjugated, secondary anti-rabbit IgG antibody (Amersham Biosciences) at a dilution of 1:30,000 in 1xPBS-T/5% milk powder for 2 hours. Subsequently, the membrane was washed 3 times for 10 min in 1xPBS-T. ß-actin expression was detected using a monoclonal anti-ß-actin antibody (clone AC-74, Sigma-Aldrich) as primary antibody at a dilution of 1:30,000. Anti-mouse HRP-linked species-specific antibody (from sheep) at a dilution of 1:10,000 served as anti-ß-actin-specific secondary antibody. Immunocomplexes were visualized using lumino-based ECL immunoblot reagent (Amersham Biosciences).

### Episome-based cultured retrotransposition reporter assays

To perform episomal DNA-based retrotransposition reporter assay in 293T-TetO-L1_RP_ #1 cells (Figure S7), 2.2 × 10^6^ cells were seeded per T75 flask and cultured in P/S-free medium supplemented with 400 ng/ml doxycycline (P/S^-^Dox⁺ medium). One day later, either 16 µg of plasmid DNA were transfected using X-tremeGENE™ 9 (Roche, XTG9-RO) transfection reagent, or 8 or 16 µg of plasmid DNA were transfected using Lipofectamine™ 3000 Transfection Reagent (Invitrogen, L3000001), following the manufacturers’ protocols. 12 h post-transfection, the transfection reagent was removed by replacing the medium with fresh P/S^-^Dox⁺ medium. Cells were then processed following the same protocol and timeline as outlined for RNA transfection-based reporter assays in 293T-TetO-L1_RP_ cells.

To conduct episome-based retrotransposition reporter assays in HeLa-HA^83^ cells, 7.5 × 10^5^ cells were seeded per T75 flask in HeLa-HA cultivation medium. 24 h later, cells were transiently cotransfected with 4 µg of the L1 protein donor plasmid pJM101/L1_RP_Δneo and 4 µg of the retrotransposition reporter plasmids (pCEP4-GFP-SV40, pCEP4-HBB-3’UTR-SV40, pCEP4-NC-3’UTR-SV40 or pTAM102/L1.3_EN^-^RT^-^) using Fugene HD (Promega) according to manufacturer’s instructions. To quantify the *cis* retrotransposition frequencies, 4 µg of pJJ101/L1.3 were cotransfected with 4 µg of pCEP4. 24 h after transfection, medium was replaced by 12 ml HeLa medium per flask. Medium was replaced again after another 5 days and after subsequent 2 days. 2 days later, medium was replaced by 12 ml HeLa-HA medium + 4 µg/ml blasticidin. Blasticidin-supplemented medium was replaced every 2 days and cells were cultured in the presence of blasticidin for 9-12 days until Blast^R^-colonies arose which were fixed and stained with Giemsa. Transfection efficiencies were determined by cotransfection of 2 µg of pEGFP-N1 (Clontech) and 2 µg of pCEP4-NC-3’UTR-SV40 or pCEP4-HBB-3’UTR-SV40 with 4 µg of the L1 protein donor plasmid pJM101/L1_RP_Δneo into 7.5 × 10^5^ cells using Fugene. EGFP expressing cells were counted 24 h post-transfection by flow cytometry. The percentage of green-fluorescent cells was used to determine the transfection efficiency of each sample. Quantification of EGFP-expressing cells demonstrated comparable co-transfection efficiencies.

To conduct episome-based retrotransposition reporter assays in HeLa-HA-TetO-L1_RP_ #9 cells, 7.5 × 10^5^ cells were seeded per T75 flask in HeLa-HA medium with 100 ng/ml Dox. 24 h later, 4 µg of each of the retrotransposition reporter plasmids pCEP4-GFP-SV40, pCEP4-HBB-3’UTR-SV40, pCEP4-NC-3’UTR-SV40 and pTAM102/L1.3_EN^-^RT^-^ were separately cotransfected with 4 µg of the empty filler plasmid pCEP4 into the plated cells using Fugene HD (Promega) according to manufacturer’s instructions. To quantify the *cis* retrotransposition frequencies, 4 µg of pJJ101/L1.3 were cotransfected with 4 µg of pCEP4 in the absence of Dox. 24 h after transfection, medium was replaced by 12 ml HeLa-HA medium (with 100 ng/ml Dox) per flask, and cells were incubated at 37 °C for four days. Subsequently, the Dox-containing medium was replaced by 12 ml HeLa-HA medium without Dox. When cells reached 60-80% confluency after 2 days, medium was replaced by 12 ml blasticidin-containing (4 µg/ml) HeLa-HA medium. Blasticidin-containing medium was replaced every other day for 10-12 days until blast^R^ colonies arose that were fixed and Giemsa stained. Transfection efficiencies in HeLa-HA-TetO-L1_RP_ #9 cells were determined by cotransfecting 2 µg of pEGFPN-1 (Clontech) and 2 µg of pCEP4-NC-3’UTR-SV40 or pCEP4-HBB-3’UTR-SV40 with 4 µg pCEP4 into 7.5 × 10^5^ cells using Fugene. EGFP expressing cells were counted 24 h post-transfection by flow cytometry. Quantification of EGFP-expressing cells demonstrated that cotransfection efficiencies are comparable to those observed in co-tranfection experiments in HeLa-HA cells described above

**Figure S1.**
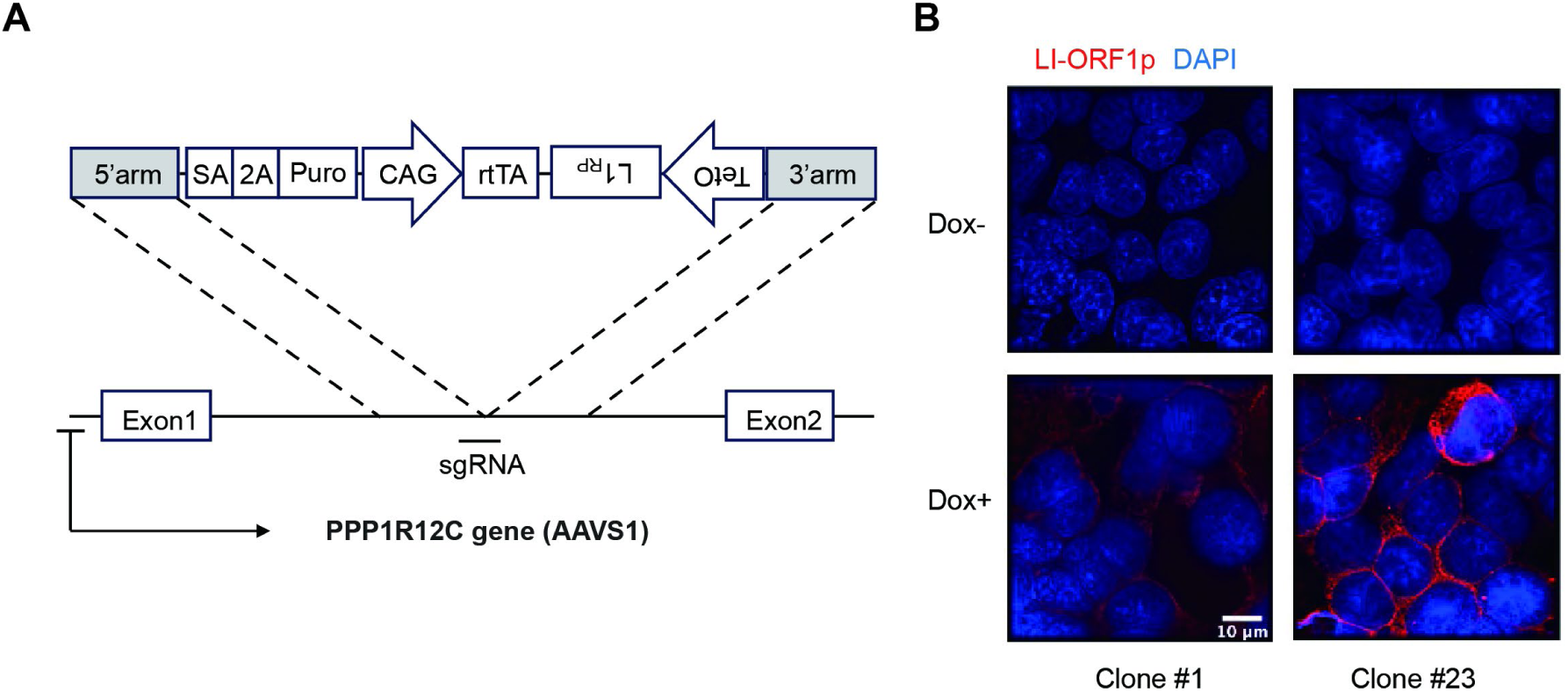
Dox-inducible L1_RP_ expression in 293T-TetO-L1_RP_ cells. (A) Organization of the Dox-inducible L1_RP_ expression cassette knocked into the AAVS1 locus of 293T cells. AAVS1, adeno-associated virus integration site 1 on Chr. 19; 5’arm/3’arm, AAVS1-specifc homology arms flanking the insertion for knock-in; SA, splice acceptor; 2A, coding for self-cleaving peptide; Puro, puromycin-resistance cassette; CAG promoter, CMV enhancer fused to the chicken beta-actin promoter; rtTA, reverse tetracycline-controlled transactivator; TetO, tetracycline operator; sgRNA, single guide RNA. (B) Immunofluorescence analysis verifying Dox-induced L1-ORF1p expression in transgenic 293T-TetO-L1_RP_ clones #1 and #23.

**Figure S2.**
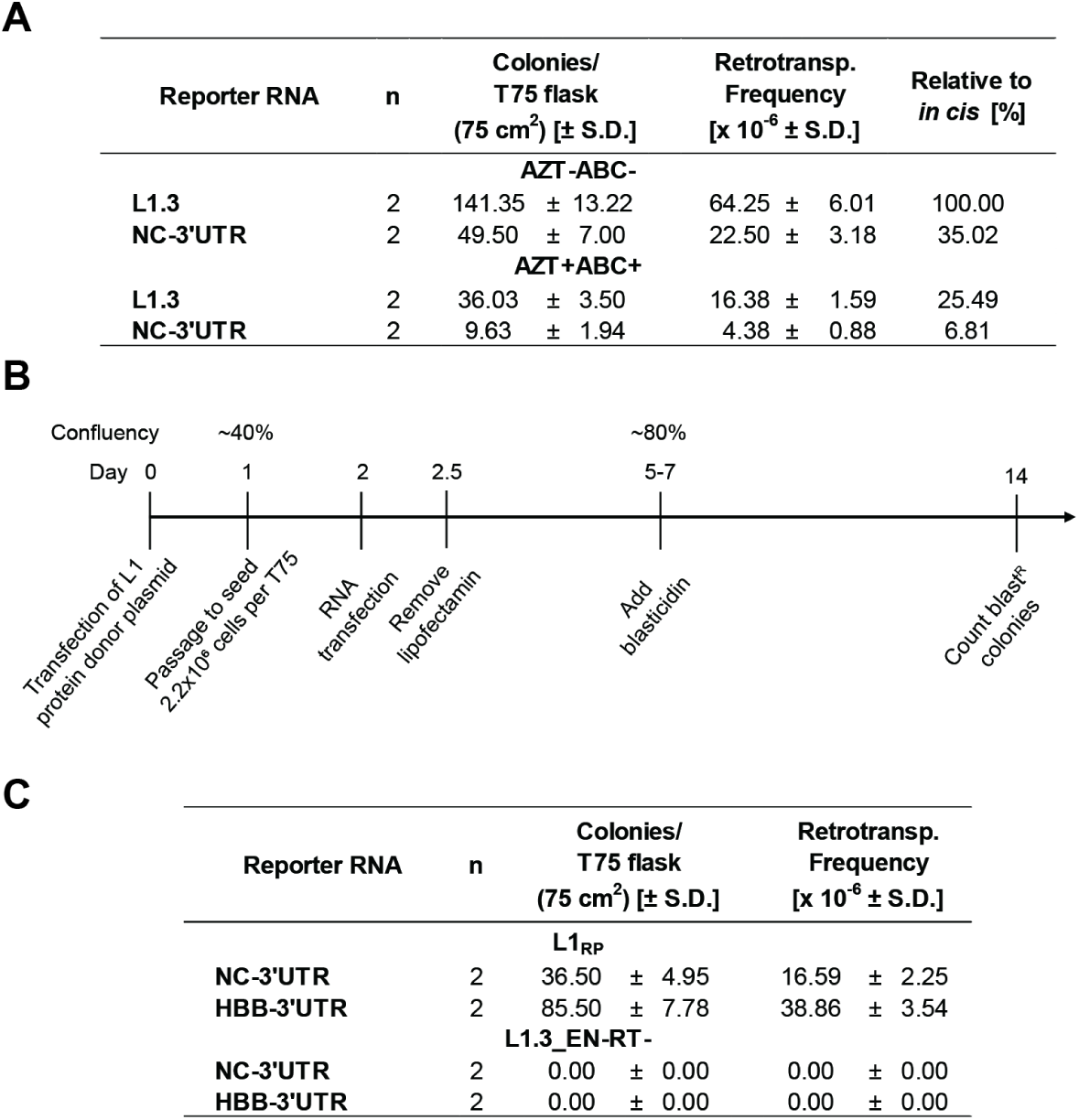
L1_RP_ expression in the presence of RT inhibitors and transient expression of L1.3 ORF2 mutant proteins reduce and abolish L1-mediated retrotransposition of transfected RNAs, respectively. (A) RNA transfection-based reporter assay to demonstrate retrotransposition of both L1.3 RNA *in cis* and NC-3’UTR RNA *in trans* in presence and absence of RT inhibitors AZT or ABC in 293T-TetO-L1_RP_ #1 cells. Data represent mean ± S.D. of blast^R^ colony counts from two independent reporter assays, normalized to 1 × 10⁶ transfected cells (calculated from 2.2 × 10⁶ starting cells). The frequency of L1.3 mRNA retrotransposition *in cis* was set as 100%. (B) Experimental workflow of the *trans*-mobilization reporter assay after transfection of 293T cells with L1 protein donor plasmids pGS-CMV-L1_RP_-tdTomato-PGK (L1_RP_) encoding functional L1_RP_ proteins and pGS-L1.3_EN^-^RT^-^-tdTomato-PGK (L1.3_EN^-^RT^-^) encoding nonfunctional L1.3 ORF2 proteins harboring inactivating His230Ala and Asp702Ala mutations_54_. (C) Quantification of the retrotransposition frequencies resulting from the reporter assay outlined in (B). BSD-marked NC-3’UTR and HBB-3’UTR RNAs were co-transfected with the respective expression plasmid. Presented data represent arithmetic means ± S.D. of blast^R^ colony counts from *n* independent reporter assays. Data normalized to 1 × 10⁶ cells (calculated from 2.2 × 10⁶ starting cells) are also shown.

**Figure S3.**
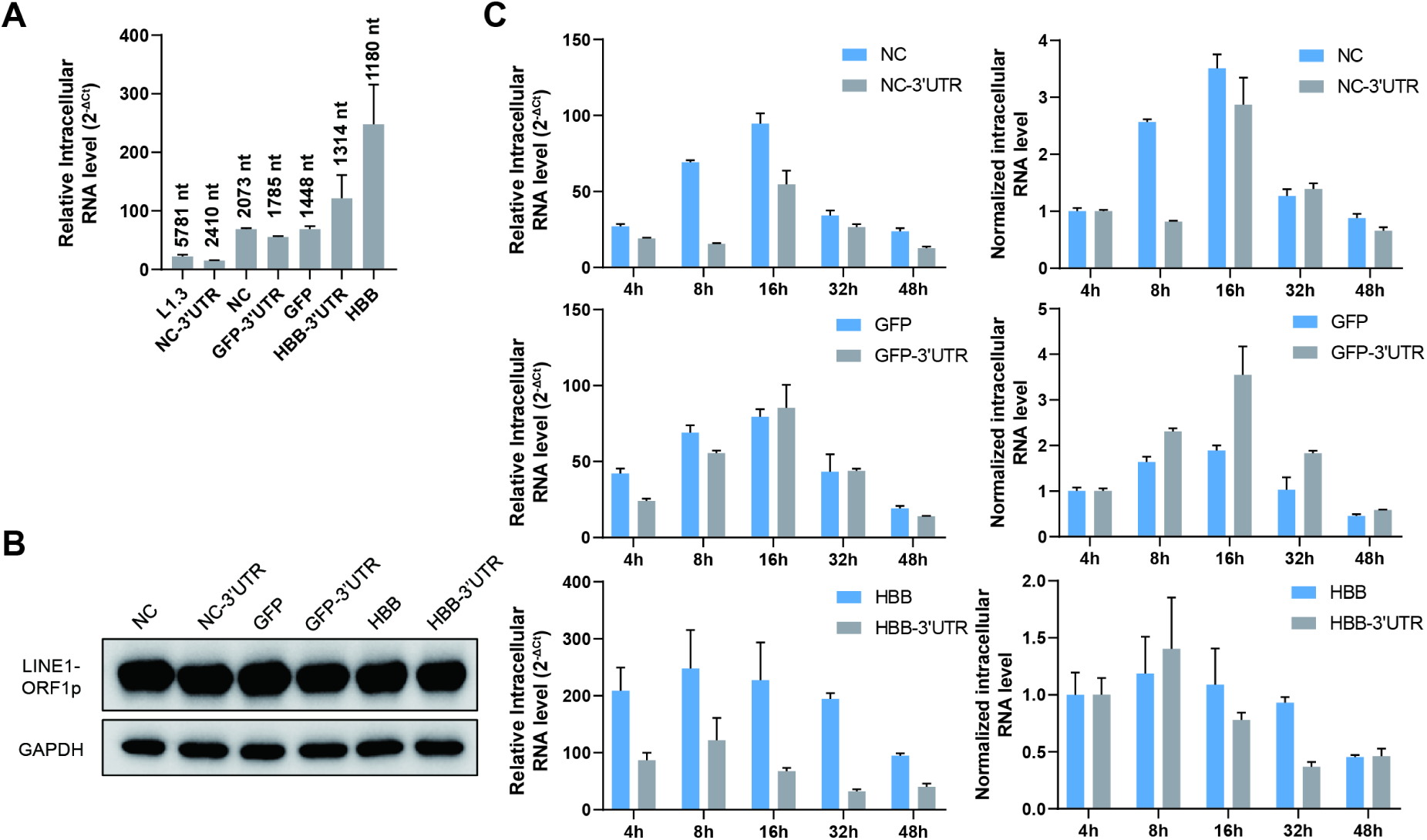
The enhancement of retrotransposition efficiency by the SARS-CoV-2 3’UTR is not due to differences in the amounts of transfected RNA or RNA half-life. (A) Relative quantification of intracellular BSD-marked mRNA species (L1.3, NC-3’UTR, NC, GFP-3’UTR, GFP, HBB-3’UTR and HBB) isolated at eight hours post-transfection by RT-qPCR. The intracellular level of each transfected RNA species was normalized to the endogenous human tubulin (TUBB) RNA level (Relative Intracellular RNA levels in % calculated by 2^-ΔCt^). The length of the IVT-derived RNA (including polyA stretch) in nucleotides is indicated above each bar. Given that always 20 µg of RNA were transfected in each experiment and the RNA harbouring the 3’UTR is longer than the corresponding RNA without the 3’UTR, the transfected RNA with 3’UTR has a lower concentration. The data is presented as arithmetic mean ± SEM (n=3). (B) Western blot analysis of L1 ORF1p expression after transfection of the indicated RNA species into 293T-TetO-L1_RP_ #1 cells. 400 ng/ml Dox was applied during cell seeding and followed by RNA transfection after 24 h. Cells were harvested 24 h post-transfection. (C) Relative quantification of intracellular levels of each transfected RNA species with or without 3’UTR (left panels) by RT-qPCR, and normalization of RNA levels at different time points for each transfected RNA (with or without 3’UTR) to their corresponding RNA levels at 4 h post-transfection (right panels). Data are presented as mean ± SEM (n=3).

**Figure S4.**
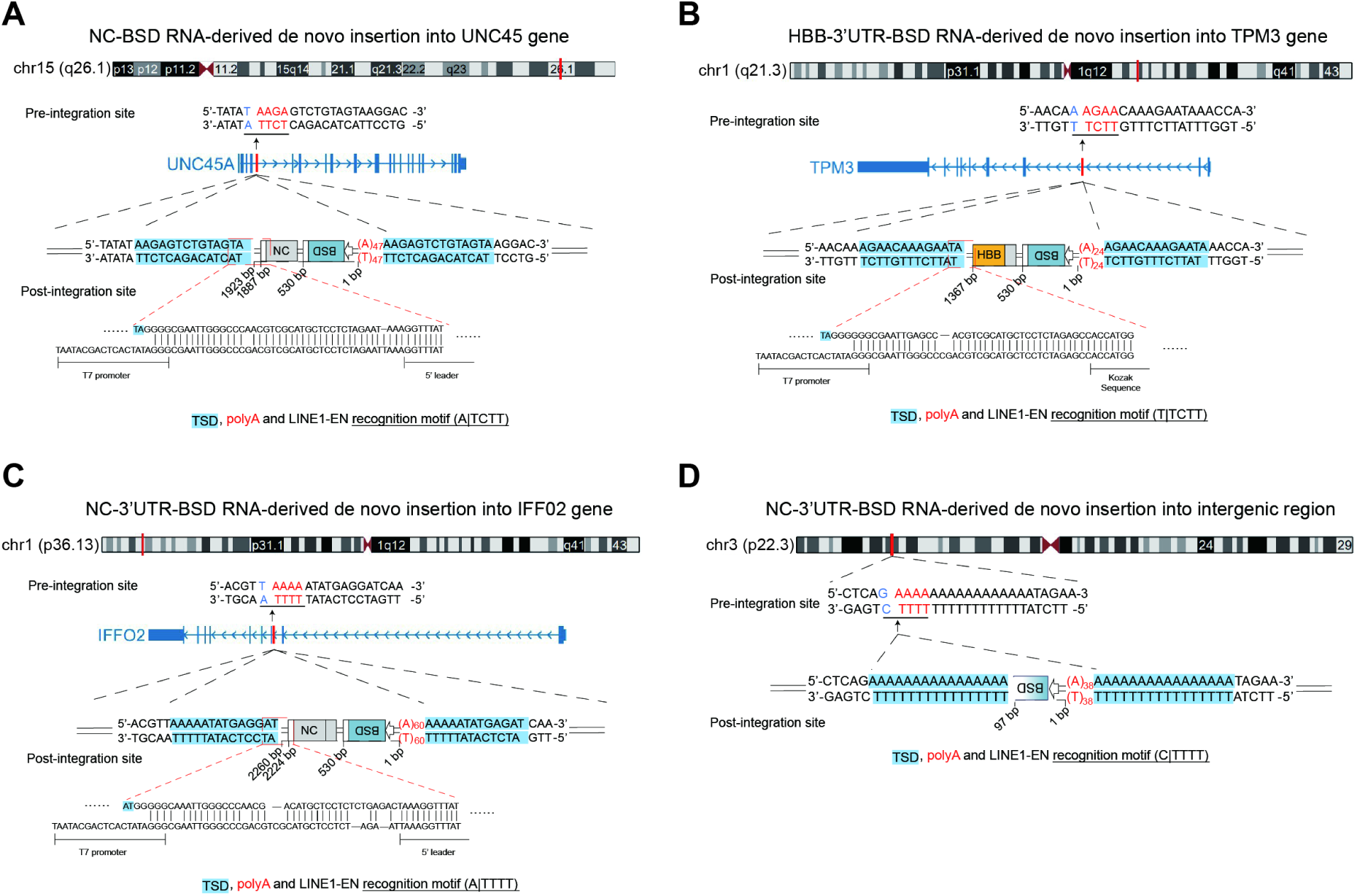
*De novo* Integration events detected by ONT long-read WGS. Structures of genomic *de novo* retrotransposition events in 293T-TetO-L1_RP_ #23 cells are presented and were identified by chimeric reads. Genomic pre- and post-integration sites are shown. Insertions-flanking TSDs are highlighted in light blue. PolyA tracts are indicated by red lettering. L1-EN target sequences in the preintegration sites are underlined. Vertical arrows in pre-integration sites indicate L1-EN cleavage sites. The highest bp-number below each insertion indicates the length of the respective de novo insertion, covering the sequence between the TSDs without the poly(A) tail. (A) Full-length BSD-marked NC RNA-derived *trans*-mobilization event that occurred into an intron of the UNC45A gene on chr15. (B) Full-length BSD-marked HBB-3’UTR RNA-derived *trans*-mobilization event that integrated into an intron of the TPM3 gene on chr1. (C) Full-length BSD-marked NC-3’UTR RNA-derived *trans*-mobilization event inserted into an intron of the IFFO2 gene on chr1. Small grey rectangles in (B) and (C) indicate the 3’UTR sequence. (D) 5’-truncated BSD-marked NC-3’UTR RNA-derived *trans*-mobilization event inserted into an intergenic region of chr3. The 5’-truncation in the middle of the BSD cassette and did not allow expression of a functional cassette. This strongly suggests that at least one additional *de novo* retrotransposition event including a functional and expressed BSD cassette occurred in the same clone.

**Figure S5.**
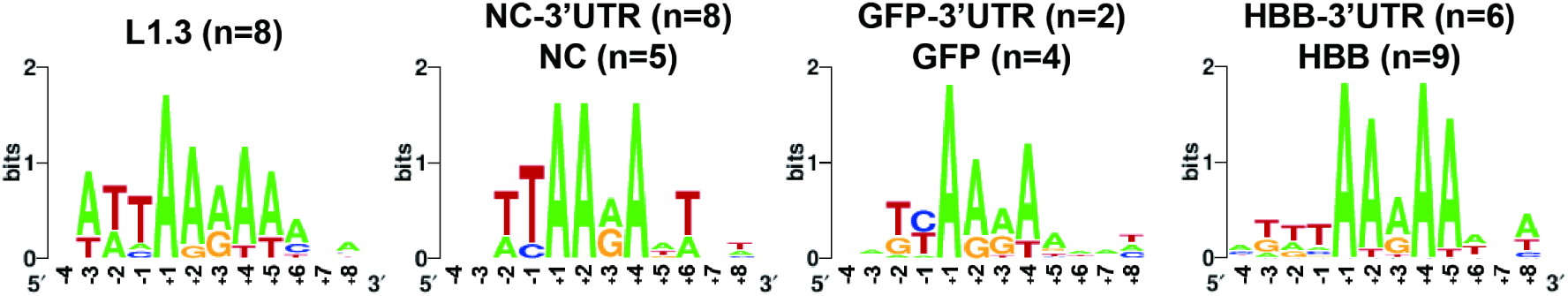
Nucleotide profiles of *de novo* insertion sites of transfected RNA-derived *cis-* and *trans-*retrotransposition events. Target sequence logos were generated by multiple sequence alignment of genomic integration sites of insertions derived from L1.3-, NC-, NC-3’UTR-, HBB-, HBB-3’UTR-, GFP-, and GFP-3’UTR-RNA listed in Table 2. Integration sites derived from RNA-species that differ exclusively in presence/absence of the 3’UTR sequence were pooled resulting in the four sequence logos ‘L1.3’, ‘NC’, ‘GFP’, and ‘HBB’. Numbers on the X-axis denote nucleotide positions relative to the EN nicking site. Sequence logos were generated by WebLogo_84_.

**Figure S6.**
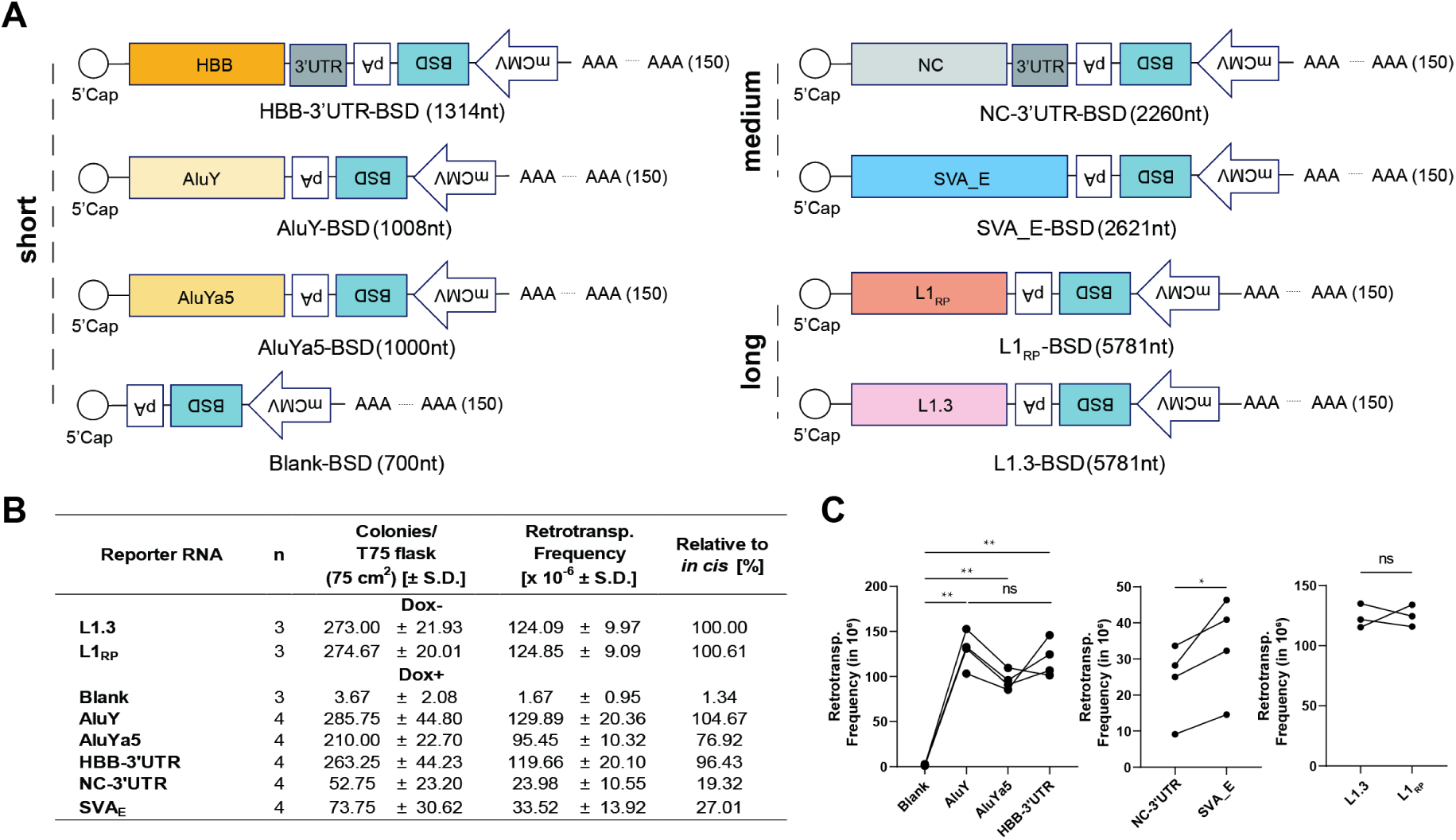
RNA-transfection-based reporter assays to compare *trans-*mobilization frequencies of non-autonomous *Alu* and SVA retrotransposons with processed pseudogene formation rates. (A) Structures of the eight BSD-marked RNA species tested. Based on their lengths, the RNA species were categorized into three groups in order to compare retrotransposition frequencies within the same group: I) group ‘short’ (700 -1314 nts): HBB-3’UTR-BSD, AluY-BSD, AluYa5-BSD, Blank-BSD (harbours exclusively the BSD expression cassette); II) group ‘medium’ (2260-2621 nts): NC-3’UTR, SVA_E_-BSD; III) group ‘long’ (5781 nts): L1.3-BSD; L1_RP_-BSD. Lengths of the individual IVT-derived RNA species (including the 150-nt polyA tract) are indicated. Each of the eight RNA species is uniformly capped and ends with a 150nt polyA stretch. (B) Retrotransposition frequencies observed in 293T-TetO-L1_RP_ #1 cells. Frequencies are presented as arithmetic means ± S.D. of blast^R^ colony counts from *n* independent reporter assays per 10⁶ starting cells. L1.3 *in cis* retrotransposition frequency was set as 100%. (C) Retrotransposition frequencies are compared within the groups ‘short, ‘medium’ and ‘long’ in three different diagrams. Paired student t-test is applied (*: p<0.05; **: p<0.01; ns: no significance) to statistically analyze the data in (B).

**Figure S7:**
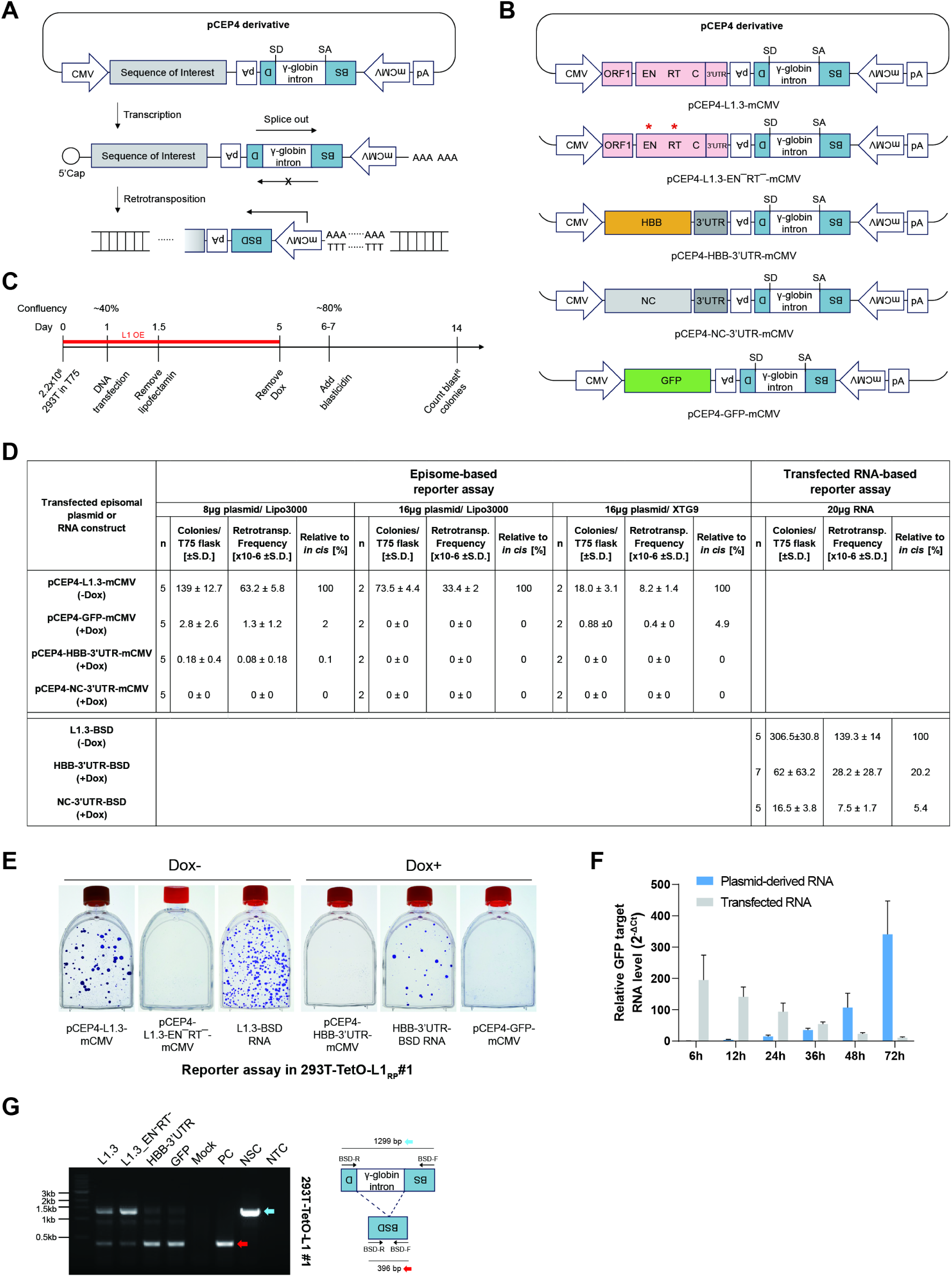
Comparing retrotransposition efficiencies obtained with episome-based and RNA-transfection-based reporter systems in 293T-TetO-L1_RP_ #1 cells. (A) Schematic of the principle of the episome-based retrotransposition reporter assay. The sequence of interest was tagged with the BSD indicator cassette containing an antisense copy of the BSD gene disrupted by intron 2 of the ɣ-globin gene in sense orientation. Splice donor (SD) and splice acceptor (SA) sites of the intron are indicated. The BSD gene is flanked by the mCMV promoter and a polyadenylation signal (pA). Transcripts originating from the CMV promoter driving sequence-of-interest-BSD expression can splice the intron but contain an antisense copy of the BSD gene. Blast^R^ colonies arise only if this transcript is reverse transcribed, integrated into chromosomal DNA, and expressed from its own promoter, mCMV. (B) Structures of the episomal, pCEP4-derived retrotransposition reporter constructs used. The organization of mRNAs expressed from the transfected plasmids pCEP4-L1.3-mCMV, pCEP4-HBB-3’UTR-mCMV, pCEP4-NC-3’UTR-mCMV, and pCEP4-GFP-mCMV correspond to the organization of the L1.3-BSD-, HBB-3’UTR-BSD-, NC-3’UTR-BSD- and GFP-BSD RNAs presented in Figure 2A. The minimal CMV (mCMV) promoter-driven BSD gene interrupted by the γ-globin intron was inserted in opposite orientation at the 3’ end of L1.3-, HBB-3’UTR-, and GFP-coding regions at the same position as described for the non-interrupted BSD gene in IVT constructs expressing the corresponding RNAs for transfection (Fig. 2A). The plasmid pCEP4-L1.3-EN^-^RT^-^ encodes a non-functional L1.3-EN^-^RT^-^ double mutant and served as negative control for retrotransposition. SD, splice donor; SA, splice acceptor; (C) Experimental workflow of the episome-transfection-based reporter assay in 293T-TetO-L1_RP_ #1 cells. 2.2 x 10^6^ cells were transfected with 8 µg or 16 µg plasmid DNA in T75 flasks. (D) Retrotransposition frequencies obtained from episome-based and RNA transfection-based reporter assays in 293T-TetO-L1_RP_ #1 cells. Since optimized transfection conditions for episome-based retrotransposition reporter assays in 293T-TetO-L1_RP_ #1 cells have not been established yet, three conditions were compared: i) 8 µg plasmid DNA + 24 µL transfection reagent Lipofectamine 3000 (Invitrogen) (8 µg plasmid/Lipo3000), ii) 16 µg plasmid DNA + 24 µL Lipofectamine 3000 (16 µg plasmid/Lipo3000), and iii) 16 µg plasmid DNA + 48 µL transfection reagent X-tremeGENE 9 (Roche) (16 µg plasmid/XTG9). Highest retrotransposition rates *in cis* and *trans* obtained with episomal reporter constructs were observed under condition ‘8 µg plasmid/Lipo3000’. Transfected RNA-based reporter assays were performed with 20 µg RNA each as described in the Methods section. *n* indicates the number of replicates of independent transfection experiments with subsequent retrotransposition reporter assays for each episomal plasmid or RNA species, respectively. Presented are arithmetic means ± standard deviations (SD) and numbers of counted Blast^R^ colonies per T75 flask and resulting retrotransposition rates per 10^6^ plated cells. L1.3 *in cis* retrotransposition frequency under each transfection condition was set as 100%. (E) Crystal violet stained blast^R^ 293T-TetO-L1_RP_ #1 colonies resulting from episome-based and RNA transfection-based reporter assays performed in parallel. Presented T75 plates with stained colonies result from reporter assays performed after transfection with 16 µg plasmid (using Lipo3000 reagent) and from transfection of 20 µg L1.3-BSD or HBB-3’UTR-BSD mRNA, respectively, into 2.2 × 10^6^ cells each. (F) Relative quantification of intracellular GFP target RNA levels at 6 to 72 h post-transfection by qRT-PCR using primers BSD-F and BSD-R (Fig. S7G, right panel). GFP-BSD RNA and pCEP4-GFP-mCMV DNA were separately transfected into 293T-TetO-L1_RP_ #1 cells. In the case of RNA transfection, the quantified intracellular target RNA corresponds to the transfected GFP-BSD RNA species. The quantified target mRNA resulting from episome transfection is a consequence of episome transcription and subsequent maturation/splicing of the primary transcript. Relative GFP target RNA levels at different timepoints post-transfection are presented as arithmetic mean ± SEM (n=6 for RNA-24h group and n=9 for others). The intracellular GFP RNA levels resulting from episome- or RNA transfection, respectively, were normalized relative to the endogenous human tubulin (TUBB) RNA level. Relative intracellular RNA levels in % were calculated by 2^-ΔCt^. (G) Diagnostic PCR to verify correct splicing of the BSD-marked RNA expressed from transfected episomal reporter plasmids. Trizol-extracted total cellular RNA was isolated from 293T-TetO-L1_RP_ #1 cells transfected with pCEP4-L1.3-mCMV, pCEP4-L1.3-EN^-^RT^-^-mCMV, pCEP4-HBB-3’UTR-mCMV, and pCEP4-GFP-mCMV (Fig. S7A), and reverse transcribed into cDNA. The cDNA preparations were used as template for PCR with the primer pair BSD-F and BSD-R binding the exonic sequences of the BSD gene. The PCR allows distinction of the properly spliced and reverse transcribed form of the BSD cassette (red arrow, 396-bp PCR product) from the original unspliced form (blue arrow, 1299-bp PCR product) present in primary transcripts of the episomal reporter construct. Generating both PCR products with cDNA preparations from cells transfected with pCEP4-L1.3-mCMV or pCEP4-L1.3-EN^−^RT^−^-mCMV indicates that both unspliced and spliced BSD-marked transcripts expressed from the episomal plasmids are present in these cells. In contrast, in the case of pCEP4-HBB-3’UTR-mCMV- and pCEP4-GFP-mCMV-transfected cells, the obtained 396-bp PCR product indicates that only properly spliced BSD-marked RNAs are present. NSC (unspliced control), to detect exclusive unspliced BSD sequences, pCEP4-HBB-3’UTR-mCMV plasmid DNA was mixed with cDNA generated from RNA isolated from untransfected cells and used as template for PCR; NTC, no template PCR control; PC (positive control), cDNA from HBB-3’UTR-BSD RNA-transfected cells was generated and used for PCR.

**Fig. S8:**
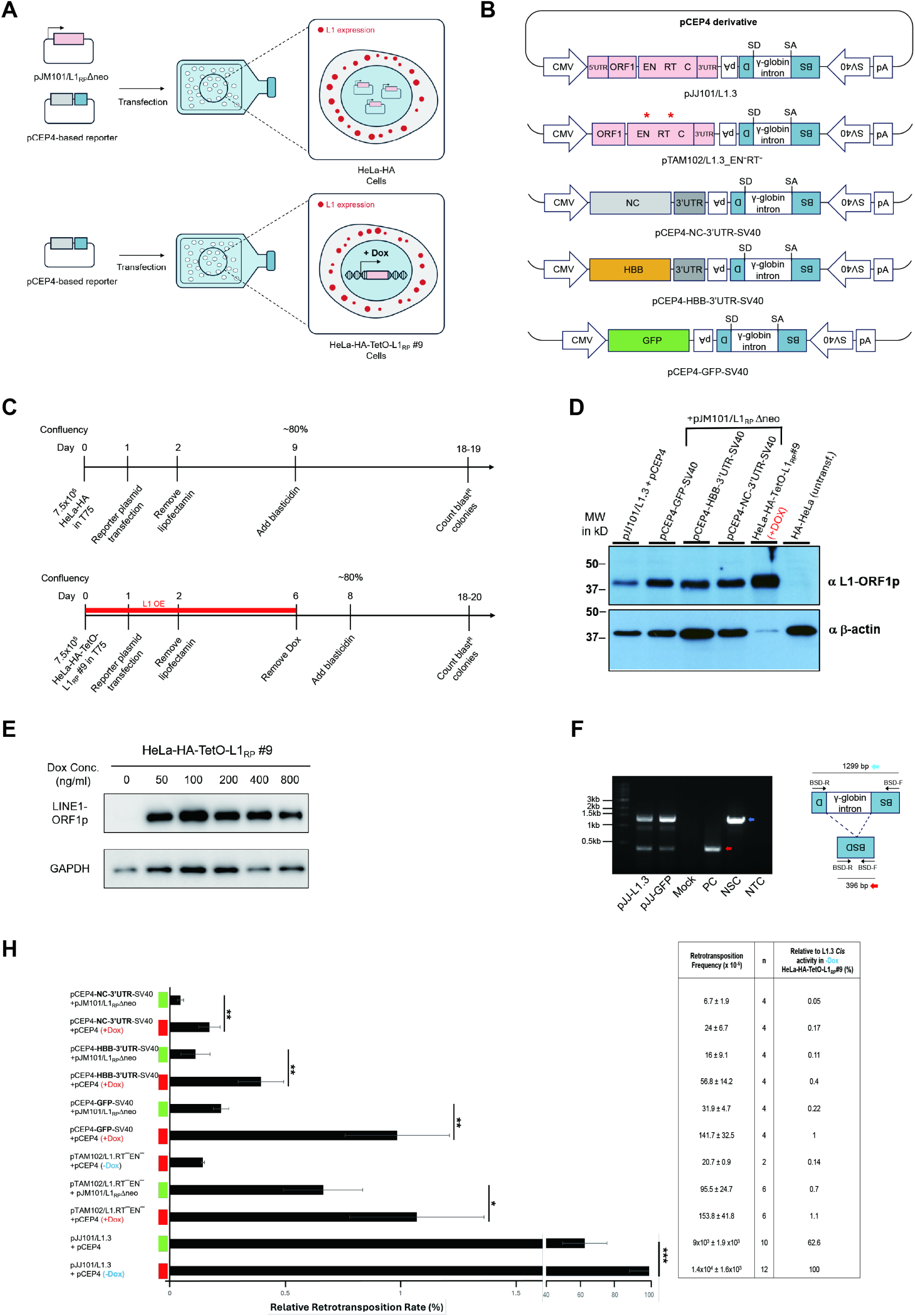
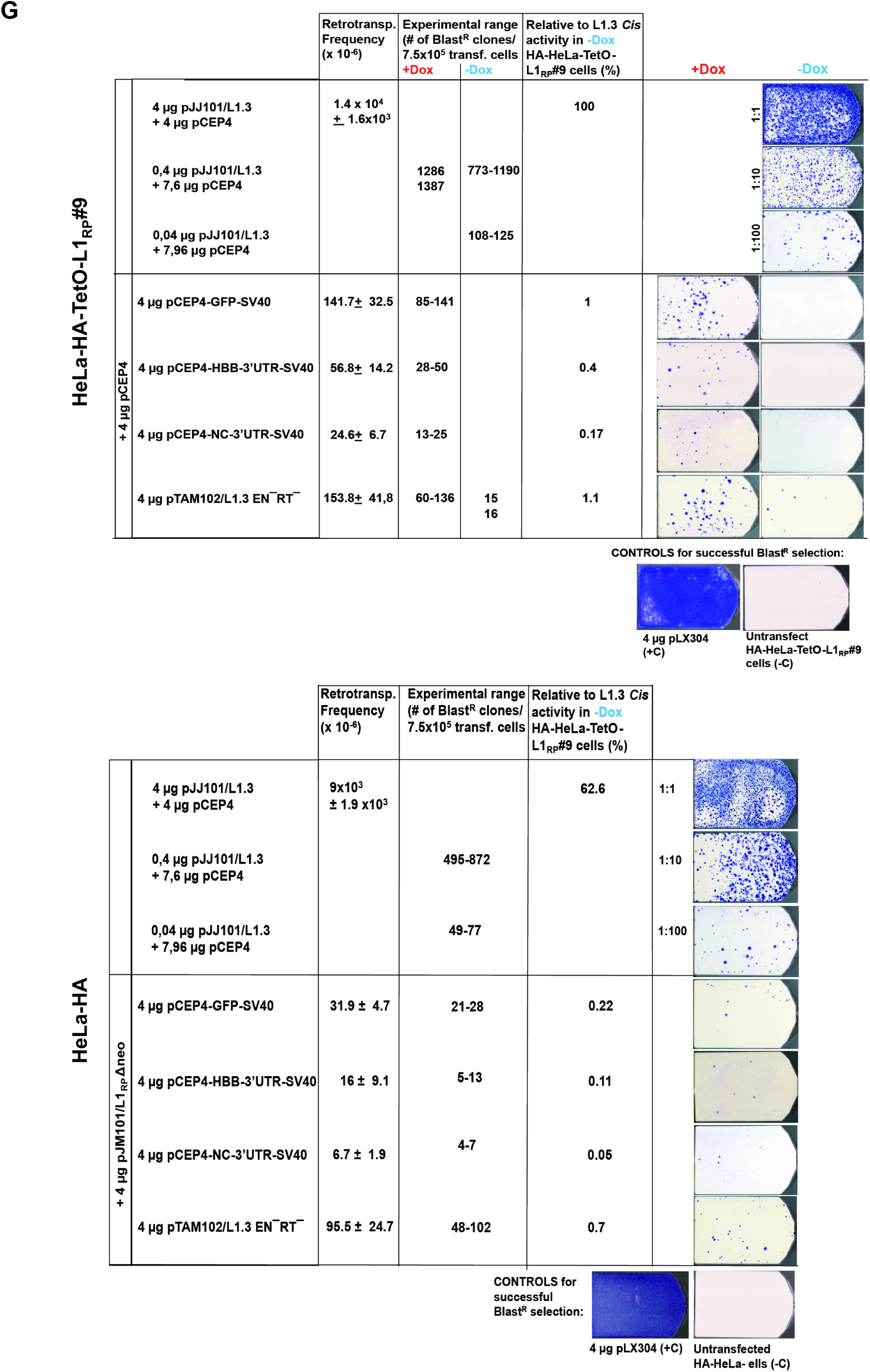
Episome-based retrotransposition reporter assays in cultured cells indicate a significant increase in L1-mediated retrotransposition events *in cis* and t*rans* in HeLa-HA-TetO-L1_RP_ #9 cells relative to HeLa-HA cells. (A) Schematic of the traditional dual-plasmid transfection-based reporter assay performed in HeLa-HA cells (upper panel) and the episomal reporter assay in Dox-inducible HeLa-HA-TetO-L1_RP_ #9 cells (lower panel).**Upper panel:** The functional L1 protein donor plasmid pJM101/L1_RP_Δneo is cotransfected with a pCEP4-derived retrotransposition reporter construct expressing the BSD-marked RNA (mRNA, Alu or SVA RNA) that is intended to be *trans-*mobilized by the L1_RP_-encoded protein machinery into HeLa-HA cells that do not express detectable amounts of L1 proteins. **Lower panel:** The pCEP4-derived retrotransposition reporter construct expressing the BSD-marked RNA is transfected into HeLa-HA-TetO-L1_RP_ #9 cells expressing a transgenic, functional L1_RP_ element upon Dox induction resulting in *trans-*mobilization of the RNA expressed from the tranfected episomal plasmid. **(B) Organization of the episomal retrotransposition reporter constructs used in both HeLa-HA cells and transgenic HeLa-HA-TetO-L1_RP_ #9 cells.** Structures of reporter constructs pTAM102/L1.3_RT^−^EN^−^, pCEP4-GFP-SV40, pCEP4-HBB-3’UTR-SV40, and pCEP4-NC-3’UTR-SV40 differ from the corresponding constructs presented in Fig. S7 exclusively by the replacement of the mCMV promoter driving spliced BSD gene expression with the SV40 promoter reported to be highly active in HA-HeLa cells. **(C) Experimental workflow** of the dual-plasmid-based retrotransposition reporter assay in HeLa-HA cells (upper panel) and of the plasmid-based reporter assay in Dox-inducible HeLa-HA-TetO-L1_RP_ #9 cells (lower panel). L1 OE, Dox-induced L1 overexpression. **(D) Immunoblot analysis of L1-ORF1p (∼40 kDa) expression in HeLa-HA cells after cotransfection of the L1 protein donor plasmid pJM101/L1_RP_ Δneo with retrotransposition reporter plasmids pCEP4-GFP-SV40, pCEP4-HBB-3’UTR-SV40, pCEP4-NC-3’UTR-SV40, and pJJ101/L1.3 with pCEP4.** Cell lysates from untransfected HeLa cells served as negative control for L1 expression. 1 µg of cell lysate isolated from Dox-induced HeLa-HA-TetO-L1_RP_ #9 cells was loaded as positive control for L1 expression. The remaining five lanes were loaded with 20 µg cell lysate each. β-actin (∼42 kDa) expression served as loading control. **(E) Immunoblot analysis of Dox-induced** L1_RP_-ORF1p expression in HeLa-HA-TetO-L1_RP_ #9 cells. Cells were treated with the indicated concentrations of Dox and lysed 24-hours post-induction to analyze L1 ORF1p expression. **(F) Diagnostic PCR to verify correct splicing of the BSD-marked RNA expressed from the transfected episomal reporter plasmids pJJ101/L1.3 and pCEP4-GFP-SV40.** Total RNA was isolated from HeLa-HA-TetO-L1_RP_ #9 cells transfected with pJJ101/L1.3 and pCEP4-GFP-SV40 (Fig. S8A) and reverse transcribed into cDNA. cDNA preparations were used as template for PCR with the primer pair BSD-F and BSD-R. The generation of 1299-bp and 396-bp PCR products with cDNA preparations from cells transfected with pJJ101/L1.3 or pCEP4-GFP-SV40 indicates that both unspliced and spliced BSD-marked transcripts expressed from the episomal plasmids are present in these cells. NSC (unspliced control), to detect exclusively unspliced BSD sequences, pCEP4-HBB-3’UTR-mCMV plasmid DNA was mixed with cDNA generated from RNA isolated from untransfected cells and used as template for PCR; NTC, no template PCR control; PC (positive control), cDNA from HBB-3’UTR-BSD-transfected cells was generated and used for PCR. **(G) Retrotransposition frequencies of selected RNAs expressed from the same transiently transfected episomal reporter constructs in HeLa-HA cells and in Dox-induced HeLa-HA-TetO-L1_RP_ #9 cells** To determine L1.3 *in cis* retrotransposition frequencies in both cell lines, 4 µg, 0.4 µg and 0.004 µg pJJ101/L1.3 were filled up to a total plasmid mass of 8 µg each with the filler plasmid pCEP4. Both plasmids were cotransfected in both cell lines to perform retrotransposition reporter assays on T75 flasks to generate countable numbers of blast^R^ colonies. To perform reporter assays in HeLa-HA-TetO-L1_RP_ #9 cells, 4 µg of each of the retrotransposition reporter plasmids pCEP4-GFP-SV40, pCEP4-HBB-3’UTR-SV40, pCEP4-NC-3’UTR-SV40 or pTAM102/L1.3_EN^-^RT^-^ were co-transfected with 4 µg of pCEP4 filler DNA (upper panel). To perform dual-plasmid transfection reporter assay in HeLa-HA cells, 4 µg of the same four reporter plasmids were each co-transfected with 4 µg L1 protein donor construct pJM101/L1_RP_Δneo (lower panel). Presented are the experimental ranges of numbers of Blast^R^ colonies per 7.5x 10^5^ plated cells that arose after each co-transfection experiment in presence or absence of dox (upper panel) and after co-transfection with the L1_RP_ protein donor pJM101/L1_RP_Δneo (lower panel). Resulting retrotransposition frequencies per 10^6^ transfected cells and retrotransposition rates relative to the cis activity of L1.3 in HA-HeLa-TetO-L1_RP_ #9 cells in the absence of Dox (-Dox) are presented in the respective right column **(H) Significant increase of L1-mediated retrotransposition *in cis* and t*rans* in dox-induced, L1 expressing HA-HeLa-TetO-L1_RP_ #9 cells relative to HA-HeLa cells transiently expressing an L1_RP_ protein donor plasmid.** Co-transfections into HeLa-HA cells and into HeLa-HA-TetO-L1_RP_ #9 cells are indicated by green and red rectangles, respectively. *N* indicates the number of independent co-transfection experiments with the respective two plasmids that were carried out in parallel. Retrotransposition frequencies per 10^6^ cells are listed in the table and retrotransposition rates relative to L1.3 in HeLa-HA-TetO-L1_RP_ #9 cells in the absence of Dox are presented as bar diagram. L1.3 retrotransposition in HeLa-HA-TetO-L1_RP_ #9 cells in the absence of Dox was set as 100%. The significance of differences between retrotransposition rates obtained after transfection of each episomal reporter construct into HA-HeLa cells and transgenic **HA-HeLa-TetO-L1_RP_ #9** cells was calculated by applying the Student’s t-test (*p ≤ 0.05, **p ≤ 0.01, ***p ≤ 0.001).

**Figure S9.**
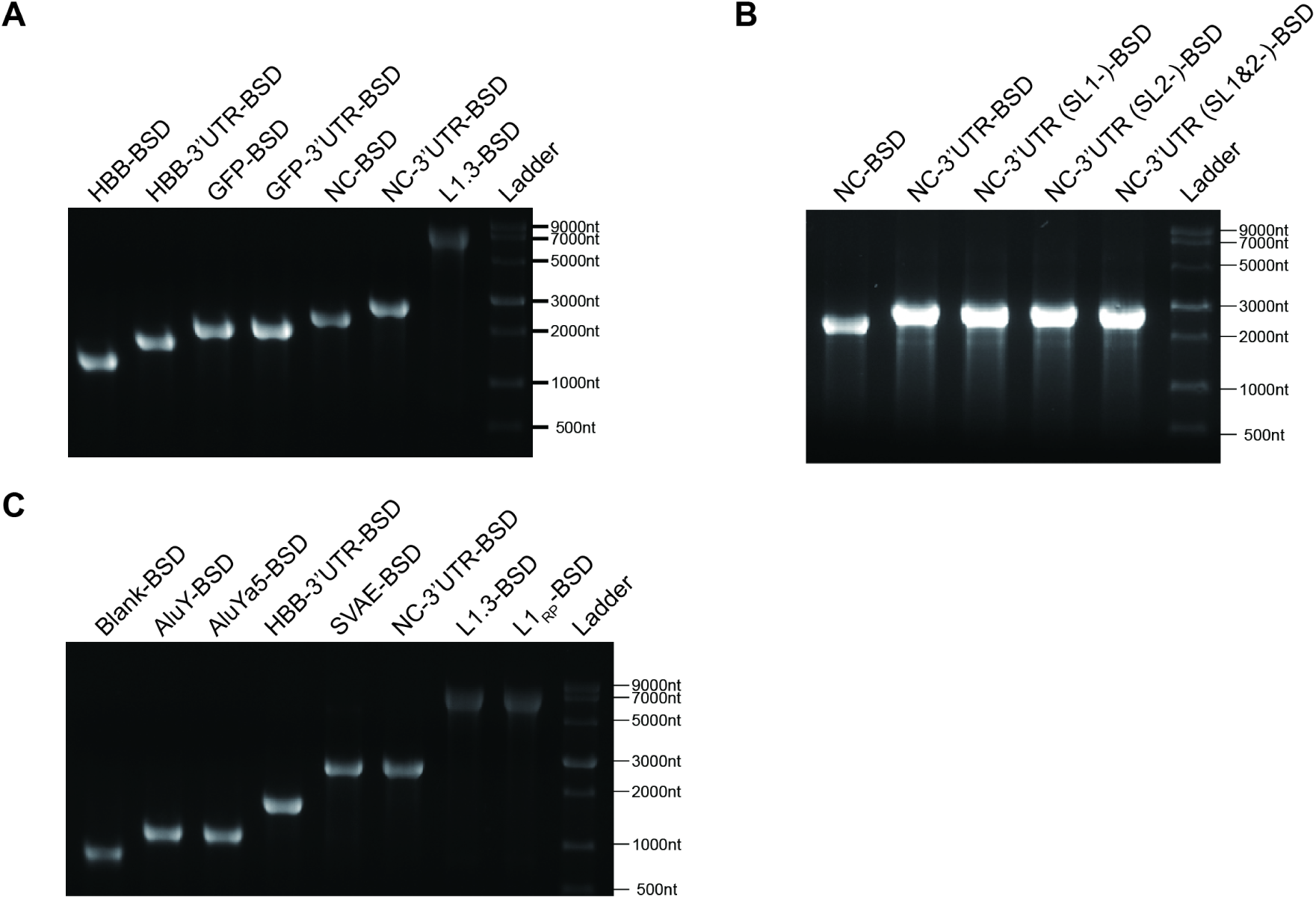
Agarose gel electrophoresis verification of the IVT-derived RNAs used in this study. All RNAs were separated on a 1.5% TBE native agarose gel. The structures of the BSD-marked RNA preparations loaded on agarose gels of Figures S9A, B and C are presented in Figures 2A, 2E and S6A, respectively.

**Table S1.**
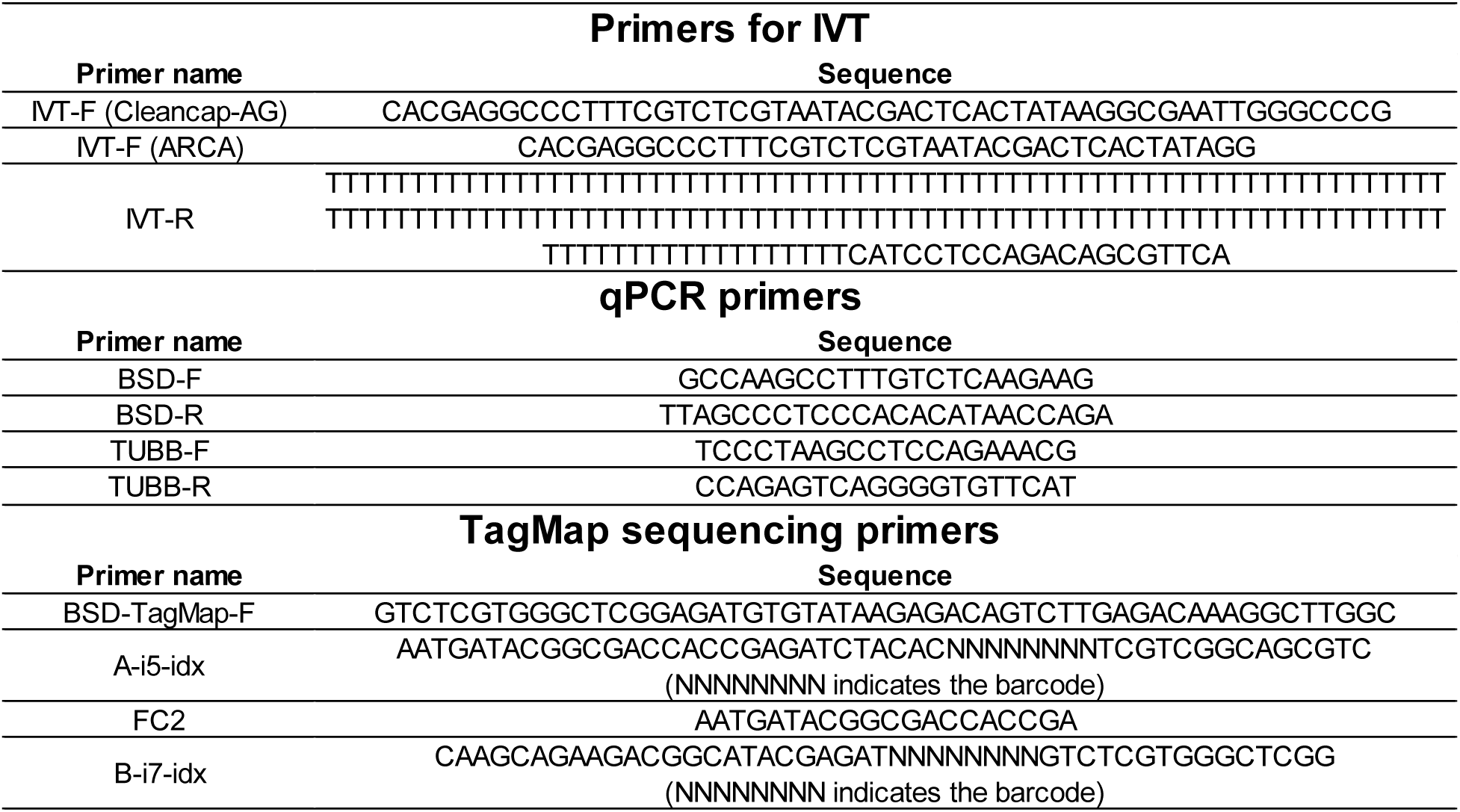
Oligonucleotides used in this study.

