## Supplementary material for "Novel reporter assay for LINE-1-mediated *trans*-mobilization of exogenous polyadenylated RNAs": Integrations captured by Nanopore

**Description:**

This document contains all integration-containing sequences identified by Oxford Nanopore long-read sequencing and corresponding to the figures shown in the manuscript. For user convenience, the sequences provided here represent partial segments of the original raw reads, comprising the 100 bp genomic regions flanking the integration sites together with the integrated sequences. The TSD is highlighted in yellow, and the polyA tract is shown in red. The complete raw sequencing data (FASTQ format) is available at the NCBI Sequence Read Archive (SRA) under the BioProject and SRA accession numbers listed below.

**Bioproject:** [PRJNA1389816](https://www.ncbi.nlm.nih.gov/bioproject/PRJNA1389816/)

| **SRA link** | **Description** | **Integrations in Figures** |
| --- | --- | --- |
| [SRR36478035](https://dataview.ncbi.nlm.nih.gov/object/SRR36478035) | ONT WGS of Homo sapiens HEK293T cells:  Second Batch, L1 construct | Figure 3B |
| [SRR36478034](https://dataview.ncbi.nlm.nih.gov/object/SRR36478034) | ONT WGS of Homo sapiens HEK293T cells:  Second Batch, HBB-3UTR construct | Figure 3D, Figure S4B |
| [SRR36478033](https://dataview.ncbi.nlm.nih.gov/object/SRR36478033) | ONT WGS of Homo sapiens hiPSC-SB4 cells:  Third Batch, L1 construct | Figure 5C |
| [SRR36478037](https://dataview.ncbi.nlm.nih.gov/object/SRR36478037) | ONT WGS of Homo sapiens HEK293T cells:  First Batch, NC construct | Figure 3C, Figure S4A |
| [SRR36478036](https://dataview.ncbi.nlm.nih.gov/object/SRR36478036) | ONT WGS of Homo sapiens HEK293T cells:  First Batch, NC-3UTR construct | Figure S4C, Figure S4D |

**Figure 3B**

**Raw data source:** [SRR36478035](https://www.ncbi.nlm.nih.gov/sra/?term=SRR36478035)

**Read ID: 263610c6-5529-4890-adc5-b3a1dc03fcba**

AAGACACTGCACCCAGAGGCTAGGGAACTGAAGGTGGCAGAAAAAGAAGTGGTCTACAAACACAAGCAAATGATTGTAAGGCTTTTGGATCACACAGCTTAGAAAATGGTGTTATCCAAAAGCAATGGCAACAAAAGACAAAATTGACAAATGGGATCTAATTAAACTAAAGAGCTTCTGCACAGCAAAAGAAACTACCATCAGAGTGAACAGGCAACCTACAACATGGGAGAAAATTTTCGCAACCTACTCATCTGACAAAGGGCTAATATCCAGAATCTACAATGAACTTAAACAAATTTACAAGAAAAAAACAAACAACCCCATCAAAAAGTGGGCGAAGGACATGAACAGACACTTCTCAAAAGAAGACATTTATGCAGCCAAAAAACACATGAAGAAATGCTCATCATCACTGGCCATCAGAGAAATGCAAATCAAAACCACTATGAGATATCATCTCACACCAGTTAGAATGGCAATCATTAAAAAGTCAGGAAACAACAGGTGCTGGAGAGGATGCGGAGAAATAGGAACACTTTTACACTGTTGGTGGGACTGTAAACTAGTTCAACCATTGTGGAAGTCAGTGTGGCGATTCCTCAGGGATCTAGAACTAGAAATACCATTTGACCCAGCCATCCCATTACTGGGTATATACCCAAATGAGTATAAATCATGCTGCTATAAAGACACATGCACACGTATGTTTATTGCGGCACTATTCACAATAGCAAAGACTTGGAACCAACCCAAATGTCCAACAATGATAGACTGGATTAAGAAAATGTGGCACATATACACCATGGAATACTATGCAGCCATAAAAAATGATGAGTTCATATCCTTTGTAGGGACATGGATGAAATTGGAAACCATCATTCTCAGTAAACTATCGCAAGAACAAAAAACCAAACACCGCATATTCTCACTCATAGGTGGGAATTGAACAATGAGATCACATGGACACAGGAAGGGGAATATCACACTCTGGGGACTGTGGTGGGGTCGGGGGAGGGGGGAGGGATAGCATTGGGAGATATACCTAATGCTAGATGACACATTAGTGGGTGCAGCGCACCAGCATGGCACATGTATACGGGCCCGATCCGAACAAACGACCCAACACCCGTGCGTTTTATTCTGTCTTTTTATTGCCAATCCCCTAGCCCTCCCACACATAACCAGAGGGCAGCAATTCACGAATCCCAACTGCCGTCGGCTGTCCATCACTGTCCTTCACTATGGCTTTGATCCCAGGATGCAGATCGAGAAGCACCTGTCGGCACCGTCCGCAGGGGCTCAAGATGCCCCTGTTCTCATTTCCGATCGCGACGATACAAGTCAGGTTGCCAGCTGCCGCAGCAGCAGCAGTGCCCAGCACCACGAGTTCTGCACAAGGTCCCCCAGTAAAATGATATACATTGACACCAGTGAAGATGCGGCCGTCGCTAGAGAGAGCTGCGCTGGCGACGCTGTAGTCTTCAGAGATGGGGATGCTGTTGATTGTAGCCGTTGCTCTTTCAATGAGGGTGGATTCTTCTTGAGACAAAGGCTTGGCCATGGTGGCAAGCTTAGCTCTGCTTATATAGGCCTCCCACCGTACACGCCTACCACTAGTGAACGCTGTCTGGAGGATGAAAAAAAAAAAAAAAAAAAAAAAGAAAATGGTGTTATCACTTTCTGAGCTAAGGGCTAGGATAAATTAATTTATATAGGAAATAATGAATTCATTTTAGGCACATTATGCCCGAAGTAATGCTGAGATGCCCAAGAGC
**Figure 3C**

**Raw data source:** [**SRR36478037**](https://www.ncbi.nlm.nih.gov/sra/?term=SRR36478037)

**Read ID: 0c2e0480-c7a9-43a9-953f-1de45abd7332**

TATTACTTACATGAGAAGAACTAGGAATACCCTGTTTTtAAAGAGTTATCATCAGTTAATGAATTACTTGTACTCGATAGAAGTCTTTTAGTGATGCATTagaaataacattaaaagggcgaattgggcccaacgacatgctcctctctgagactaaaggtttataccttcccaggtgactaaaccaaccaactttcgatctcttgtagatctgttctctaaacgaacaaactaaaatgtctgataatggaccccaaaatcagcgaaatgcaccccgcattacgtttggtggaccctcagattcaactggcagtaaccagaatggagaacgcagtggggcgcgatcaaaacaacgtcggccccaaggtttacccaataatactgcgtcttggttcaccgctctcactcaacatggcaagaaaaccttaaattcctgaggacaaggcgttccaattaacaccaatagcagtccagatgaccaaattggctactaccgaagagctaccagacgaattcgtggtggtgacggtaaaatgaaagatctcagtccaagatggtatttctactacctaggaactgggccagaagctggacttccctatggtgctaacaaagacggcatcatatgggttgcaactgagggagccttgaatacaccaaaagatcacattggcacccgcaatcctgctaacaatgctgcaatcgtgctacaacttcctcaaggaacaacattgccaaaaggcttctacgcagaagggagcagaggcggcagtcaagcctcttctcgttcctcatcacgtagtcgcaacagttcaagaaattcaactccaggcagcagtaggggaacttctcctgctagaatggctggcaatggcggtgatgctgctcttgctttgctgctgcttgacagattgaaccagcttgagagcaaaatgtctcataaaggccaacaacaacagagccaactgttcactaagaaatctgctgctgaggcttctaagaagcctcggcaaaaacgtactgccactaaagcatacaatgtaacacaagctttcggcagacgtggtccagaacaaaccccaaggaaattttggggaccaggaactaatcagacaaggaactgattacaaacattggccgcaaattgcacaatttgcccccagcgcttcagcgttcttcggaatgtcacgcattggcatggaagtcacaccttcgggaacgtggttgacctacacaggtgccatcaaattggatgacaaagatccaaatttcaaagatcaagtcattttgctgaataagcatattgacgcatacaaaacattcccaccaacagagcctaaaaaggacaaaaagaagaaggctgatgaaactcaagccttaccgcagagacagaagaaacagcaaactgtgactcttcttcctgctgcagatttggatgatttctccaaacaattagaacaatccatgagcagtgctgactcaactcaggcctaacccgggcccgtccgaacaaacgacccaacacccatgcattttattctctttactgccgatccccttagccctcccacacataaccagagggcagcaattcacgaatcccaactgccgtcggctgtccatcactgtccttcactatggctttgatcccaggatgcagatcgagaagcacctgtcggcaccgtccgcaggggctcaagatgcccctgttctcatttccgatgacgacgatacaagtcaggttgccagctgccgcagcagcagcagtgcccagcaccacgagttctgcacaaggtcccccagtaaaatgatatacattgacaccagtgaagatgcggccgtcgctagagagagctgcgctggcgacgctgtagtcttcagagatggggatgctgttgattgtagccgttgctcttttcaatgagggtggattcttcttgagacaaaggcttggccatggtggcaagcttagctctgcttatataggcctcccaccgtacacgcctaccactagtgaacactatctgtggagtaaaaaaaaaaaaaaaaaaaaaaaaaaaaaaaaaaaaaaAGAAATAACATTAAAAAACACAAAGCAAACCAACCTTAGTACTAAAGAAAAATGCATATTTCAGGTAATTATATCTAAAGGGCCCTTTAAAGAAAAATGAGTAACATTCTTAAACG

**Figure 3D**

**Raw data source:** [**SRR36478034**](https://www.ncbi.nlm.nih.gov/sra/?term=SRR36478034)

**Read ID: edca3524-a774-4981-8ddb-adae7b9a0232, 74575af2-ee39-467e-89ad-398756f14c63**

ATGCACCGTGAATTTCCTGTTCAGTTCCTGCAGACAGGACGCGTGTATAACTGTTGCATTGCTTCTTTAGATACCGAAGACAAACTCGTGTGACATTTACAAAAAAGAATAATTTGGGGCGAATTGGGCCCGACGTCGCATGCTCCTCTAGAGCCACCATGGTGCATCTGACTCCTGAGGAGAAGTCTGCCGTTACTGCCCTGTGGGGCAAGGTGAACGTGGATGAAGTTGGTGGTGAGGCCCTGGGCAGGCTGCTGGTGGTCTACCCTTGGACCCAGAGGTTCTTGAGTCCTTTGGGGATCTGTCCACTCCTGATGCTGTTATGGGCAACCCTAAGGTGAAGGCTCATGGCAAGAAAGTGCTCGGTGCCTTTAGTGATGGCCTGGCTCACCTGGACAACCTCAAGGGCACCTTTGCCACACTGAGTGAGCTGCACTGTGACAAGCTGCACGTGGATCCTGAGACTTCAGGCTCCTGGGCAACGTGCTGGTCTGTGTGCTGGCCCATCACTCTGGCAAAGAATTCACCCCACCAGTGCAGGCTGCCTATCAGAAAGTGGTGGCTGGTGTGGCTAATGCCCTGGCCCACAAGTATCACTAAACTCATGCAGACCACACAAGGCAGATGGGCTATATAAACGTTTTCGCTTTTCCGTTTACGATATATAGTCTACTCTTGTGCAGAATGAATTCTCGTAACTACATAGCACAAGTAGATGTAGTTAACTTTAATCTCACATAGCAATCTTTTAATCAGTGTGTAACATTAGGGAGGACTTGAAAGAGCCACCACATTTTCACCAAGGGCCAGTTGCAGAATACGATCGAGTGTACAGTGAACAATGCTAGGGAGAGCTGCCTATATGGAAGAGCCCTATTGTGTAAAATTAATTTTAGTAGTGCTATCCCCATGTGATTTTAATAGCTTCTTAGGAGAATGACCCGGGCCCAATGGAACAAAACAGCCCAACACCCGTGCGTTTTATTCTGTCTTTATTGCCGATCCCCTTTTAGCCCTCCCACACATAACCAGAGGGCAGCAATTCACGAATCCCAACTGCCGTCGGCTGTCCATCACTGTCCTTCACTATGGCTTTGATCCCAGGATGCAGATCGAGAAGCACCTGTTGGCACCGTCCGCAGGGGCTCAAGATGCCCCTGTTCTCATTTCCGATCGCGACGATACAAGTCAGGTTGCCAGCTGCCGCAGCAGCAGCAGTGCCCAGCACCACGAGTTCTGCACAAGGTCCCCCAGTAAAATGATATACATTGACACCAGTGAAGATGCGGCCGTCGCTGAGAGCTGCGCTGGCGACGCTGTAGTCTTCAGAGATGGGGATGCTGTTGATTGTAGCCGTTGCTCTTTCAATGAGGTGGATTCTTTCTTGAGACAAAGGCTTGGCCATCGTGGCCCAAGCTTAGCTCTGCTTATATAGGCCTCCCACCGTACACGCCTACCACTAGTGAACACTATCTGGAGGATGAAAAAAAAAAAAAAAAAAAGAATAATTTACAGAGAACTAATCAACAAGATAAAACTGCAACAACAAAAATGTGAATCAAATTTAAAGGGAGTTACAGAAGAAAGAGCTGGCTGTGGGAATACAGGGAA

**Figure S4A**

**Raw data source:** [**SRR36478037**](https://www.ncbi.nlm.nih.gov/sra/?term=SRR36478037)

**ReadID: c7ec1f2d-b6bf-47e3-a43d-d5a0ce632b2e**

TGAACCACCATGCCCTGCCTATTTTGCTTTGTTCATTCAACAAGTGTCCCAGAGCTTCCATTTCAATATGTGTGTActTACCTATTCTCAGTAACTATATAAGAGTCTGTAGTAggggcgaattgggcccaacgtcgcatgctcctctagaataaaggtttataccttcccaggtaacaaaccaaccaactttcgatctcttgtagatctgttctctaaacgaacaaactaaaatgtctgataatggaccccaaaatcagcgaaatgcacccgcattacgtttggtggaccctcagattcaactggcagtaaccagaatggagaacgcagtggggcgcgatcaaaacaacgtcggccccaaggtttacccaataatactgcgtcttggttcaccgctctcactcaacatggcaaggaagacctaaattccctcgaggacaaggcgttccaattaacaccaatagcagtccagatgaccaaattggctactaccgaagagctaccagacgaattcgtggtggtgacggtaaaatgaaagatctcagtccaagatggtatttctactacctaggaactgggccagaagcttggacttccctatggtgctaacaaagacggcatcatatgggttgcaactgagggagccttgaatacaccaaaagatcacattggcacccgcaatcctgctaacaatgctgcaatcgtgctacaacttcctcaaggaacaacattgccaaaaggcttctacgcagaagggagcagaggcggcagtcaagcctcttctcgttcctcatcacgtagtcgcaacagttagagaaagagattcaactccaggcagcagtaggggaacttctcctgctagaatggctggcaatggcggtgatgctgctcttgctttgctgctgcttgacagattgaaccagcttgagagcaaaatgtctggtaaaggccaacaacaacaaggccaaactgtcactaagaaatctgctgctgaggcttctaagaagcctcagcaaacgtactgccactaaagcatacaatgtaacacaagctttcggcagacgtggtccagaacaaacccaaggaaattttggggaccagaactaatcagacaagggacttgattacaaacattggccgcaaattgcacaatttgcccccagcttcagcgttcttcggaatgtcgcgcattggcatggaagtcacaccttcgggaacgtggttgacctacacaggtgccatcaaattggatgacaaagatccaaatttcaaagatcaagtcattttgctgaataagcatattgacgcatacaaaacattcccaccaacagagcctaaaaaggacaaaaagaagaaggctgatgaaactcaagccttaccgcaagacagaagaaacagcaaactgtgactcttcttcctgctgcagatttggatcatttctcaaacaattgcaacaatccatgagcagtgctgactcaactcaggcctaacccgggcccgatggagccaaacagcccaacacccatacgtttgtctctctctttctgccaatcccctagccctcccacacataaccagagggcagcaattcacgaatcccaactgccgtcggctgtccatcactgtccttcactatggctttgatcccaggatgcagatcgagaagcacctgtcggcaccgtccgcaggagctcaagatgcccctgttctcatttccgatcgcgacgatacaagtcaggttgccagctgccgcagcagcagcagtgcccagcaccacgagttctgcacaaggtcccccagtaaaatgatatacattgacaccagtgaagatgcggccgtcgctagagagagctgcgctggcgacgctgtagtcttcagagatggggatgctgttgattgtagccgttgctctttcaatgagggtggattcttcttgagacaaaggcttggccatggtggcaagcttcagctctgcttatataggcctcccaccgtacacgcctaccactagtgaacgctgtctggaggatgaaaaaaaaaaaaaaaaaaaaaaaaaaaaaaaaaaaaaaaaaaaaaaaaagagtctgtagtaAGGACATTACCCATTTATTCAGCCATTCCTCTATGGCTGGGCATTCAGGCAAGTTCCAAGTTTTTCTTACTACAAAAAAGGCTGAAATAAACATACACAT

**Figure S4B**

**Raw data source:** [**SRR36478034**](https://www.ncbi.nlm.nih.gov/sra/?term=SRR36478034)

**ReadID: 248469b4-6196-4c85-9f04-bd89b6b152b7**

CTGAAATCCACCCCTCCCCCTCCCAAAAACATTCTCAGTTATTTCCCAGAGGAGCAGCCAAAAAGAAAAACAAAAACAAAAACTTACCAAGGGAAAGAACAAAGAACAAAGAATAGGGGGGCGAATTGAGCCACGTCGCATGCTCCTCTAGAGCCACCATGGTGCATCTGACTCCTGAGGAGAAGTCTGCCGTTACTGCCCTGTGGGGCAAGGTGAACGTGGATGAAGTTGGTGGTGAGGCCCTGGGCAGGCTGCTGGTGGTCTACCCTTGGACCCAGACTCCATCCTTTGCAGATGTCCACTCCTGATGCTGTTATGGGCAACCCTAAGGTGAAGGCTTAAGTGGCAAGAAAGTGCTCGGTGCCTTTAGTGATGGCCTGGCTCACCTGGACAACCTCAAGGGCACCTTTGCCACACTGAGTGAGCTGCACTGTGACAAGCTGCACGTGGATCCTAGAACTTCAGGCTCCTGGGCAACGTGCTGGTCTGTGTGCTGGCCCATCACTTTGGCAAAGAATTCACCCCACCAGTGCAGGCTGCCTATCAGAAAGTGGTGGCTGGTGTGGCTAATGCCCTGGCCCACAAGTATCACTAAACTCATGCAGACCACACAAGGCAGATGGGCTATATAAACGTTTTCGCTTTTCCGTTTACGATATATAGTCTACTCTTGTGCAGAATGAATTCTCGTAACTACATAGCACAAGTAGATGTAGTTAACTTTAATCTCACATAGCAATCTTTAATCAGTGTGTAACATTAGGGAGGACTTGAAAGAGCCACCACATTTTCACCGAGGCCACGCGGAGTACGATCGAGTGTACAGTGAACAATGCTAGGGAGAGCTGCCTATATGGAAGAGCCCTAATGTGTAAAATTAATTTTAGTAGTGCTATCCCCATGTGATTTTAATAGCTTCTTTAGGAGAATGACCCCGGCCCGATCCAAACAAACGACCCAACACCCGTGCGTTTATTCTGTTCTTTTTATTGCCGATCCCCTAGCCCTCCCACACATAACCAGAGGGCAGCAATTCACGAATCCCAACTGCCGTCGGCTGTCCATCACTGTCCTTCACTATGGCTTTGATCCCAGGATGCAGGAATAGACACCTGTCGGCACCGTCCGCAGGGCTCAAGATGCCCCTGTTCTCATTTCCGATCGCGACGATACAAGTCAGGTTGCCAGCTGCCGCAGCAGCAGCAGTGCCCAGCACCACGAGTTCTGCACAAGGTCCCCCAGTAAAATGATATACATTGACACCAGTGAAGATGCGGCTGAGAGCTGCGCTGGCGACGCTGTAGTCTTCAGAGATGGGGATGCTGTTGATTGTAGCCGTTGCTCTTTCAATGAGGGTGGATTCTTCTTGAGACAAAGGCTTCGGCCATGGTGGCAAGCTACAAGCTCCTGCTTGCTATAGGCCTCCCACCGTACACGCCTACCACTAGTGAACGCTGTCTGGAGGATGAAAAAAAAAAAAAAAAAAAAAAGAACAAAGAATAAACCACATGAGTACTTTCACTGGATCTTGAATTTTAGCAACAGTTACTTTACTCTCTCAAGATCCTCCAAAACAAAGCCTCAACTCGTATCAGCTCCATC

**Figure S4C**

**Raw data source:** [**SRR36478036**](https://www.ncbi.nlm.nih.gov/sra/?term=SRR36478036)

**ReadID: e6898de7-f487-41f3-aa23-70fe14761513**

TAACTGCTTCGAACTCCTTTCAAAGCGTTATCTATTACGTGGGAAAATCCATGGAAGGTATTAAAAGAGCAGGTTAATTAACAAGCAATCCTATTACGTTAAAAATATGAGGATGGGGGCAAATTGGGCCCAACGTCGCATGCTCCTCTAGAATTAAAGGTTTATTGTATTCCTTCCCAGGTGACCAACCAACCAACTTTGAATCTATTTTAATATATTTCTCTAAACGAACAAACTAAAATGTCTGATAATGGACCCCAAAATCAGCGATCCACCCGCATAGAGTGGTGGACCCTCAGATTCAACTGGCAGTAACCAGAATGAAAACACAATCAGGCGCAATCAAAACAACGTACGACCCAGAGGTTTGCAATAATCTGCGTCTTGGTTCACCGCTCTCACTCAACATGGCAAGGAAAGCCTTCATTCCTGAGGACAAGGCGTTCCAATTAACACCAATAGCAGTCCAGATGACCAAATTGGCTACTACAGAAGAGCTACAGACGAATTCGTGGTGGTGACGGTAAAATCAGAAGCTTCAGTCCAAGATGGTATTTCTACTACCTAGGAACTGGGCCAGAAGCTGGACTTCCCTATGGTGCTAACAAAGACGGCATCATATGGGTTGCAACTGAGGGAGCCTTGAATACACCAAAAGATCACATTGGCACCCGCAATACTATAACAATTGTACAATGATCCTCAGACTTCCTCAAGGAACAGCATTGCCAAAGGCTCTACGCAGAAGGGAGCAGAGGCGGCAGTGAGAACCTCCTCTCGTTCCTCATCACGTAGTCGCAACAGTTCAAGAAATTCAACTCCAGCAGCAGTGGGGAACTTCTCCTGCTAGAATGGCTGGCAATGGCGGTGATGCTGCTCTTGCTTTGCTGCTGCTTGACAGATTGAACCAGCTTGAGAGCAAAATGTCTGGTAAAGGCCAACAACAACAAGGCCAAACTGTCACTAAGAAATCTGCTGCTGAGGCTTCTTAAGAAGCCTCGGCAAAAACGTATGCCACTGACATACAATGTAACACAAGCTTTCGGCAGACGTGGTCCAGAACAACCCAAGGAAATTTTGGGGACCAGGAACTAATCAGACAAGGAACTGATTCAGAACATTGCAGGGCCGCAACCCACAATTTGCCAGCGGCTAAACTGGTTTTTTCTCCGGAATGTCGCGCATTGGCATGGAAGTCACACCTTCGGGAACGTGGTTGACCTACACAGGTGCCATCAAATTCAATAGCAAAGACTCCAAATTTCAAAGATCAAGTCATTTGAGATAGCATATTGACGAGTACATAAAACATTCCCACCAACAGAGCCTAAAAAGGACAAAAAGAAGAAGGCTGATGAAACTCAAGCCTTACCGCAGAGACAGAAGAAACAGCAAACTGTGACTCTTCTTCCTGCTGCAGATTTGGATGATTTCTCCAAACAATTGCAACAATCCATGAGCAGTGCTGACTAAACTAAGGCCTAAACTCATGCAGACCACACAAGGCAGATGGGCTATATAAACGTTTTCGCTTTTCCGTTTACGATATAAGTACTCTTGTGCAGAATGAATTCTCGTAACTACATAGCACAAGTAGATGTAGTTAACTTTAATCTCACATAGCAATCTTTAATCAGTGTGTAACATTAGGGAGAACTGAAAAAGGCCACCACATTTAGCCGAGGACCATCCGGAGTCCGATCGAGTGTACAGTGAACAATGCTAGGGAGAGCTGCCTATATGGAAGAGCCCTAATGTGTAAAATTCATTTTTAGTAGTGCTATCCCCATGTGATTTTAATAGCTTCTAGGAGAATAACCCAGCCCAATTAAACAACGACCCAACACCCGTGCGTTTATTCTGTCTTTTTATTGCCGATCCCTAGCCCTCCCACACATAACCAGAGGGCAGCAATTCACCAATCCCAACTGCCGTCGGCTGTCCATCACTGTCCTTCACTATGGCTTTGATCCCCAGGATGCAGAATGAGAGAAGCACCTCGGCACCCAGGTCCGCAGGGGCTGAGAATGCCCTGCTTCTCATTTCCGATGGCGACGATACAAGTCAGGTTGCCAGCTGCCGCAGCAGCAGCAGTGCCCAGCACCACAGCTCTGCACAAGGTCCCCCAGTAAAATGATATACATTGACACCAGTGAAGATGCGGCCGTCGCTAGAGAGAGCTGCGCTGGCGACGCTGTAGTCTTCAGAGATGGGGATGCTGTTGATTGTAGCCGTTGCTCTTTCAATGAGGGTGACGGATTCTTCTTGAGACAAAGGCTTGGCCATGGTGGTAAGCTTAGCTCTGTTTTTATCAGCCTCCCACCGTACACAAGGCCTACCACTAGTGAACGCTGTCTGGAGGATGAAAAAAAAAAAAAAAAAAAAAAAAAAAAAAAAAAAAAAAAAAAAAAAAAAAAAAAAAAAAAAAAATATGAGATCAATCCGTGTGAAACTGCCAGTATTGGGCCATCTCTGCTTTCAAAAATGACAATGCAGTCTGTAGCTCGAACCTGACATTGATCTAAAGCCGCTGATG

**Figure S4D**

**Raw data source:** [**SRR36478036**](https://www.ncbi.nlm.nih.gov/sra/?term=SRR36478036)

**ReadID: 3d7b6e22-e4da-4bc3-ad71-f99f0af295e2**

GAGGCAGGAGAATGGCATGAACCCAGGAGGCGGAGCTTGCAGTGAACAGAGATCagCCACTGCACTCCTGCCTGGGCGACAGAGCAAGACTCCATCTCAGAAAAAAAAAAAAAAAAtcaacagacaatttgagacaaaggcttggccatggtggcaagcttagctctgcttatataggcctcccaccgtacacgcctaccactagtgaacgctgtctggaggatgaaaaaaaaaaaaaaaaaaaaaaaaaaaaaaaaaaaaaaaaaaaaaaaaaaaaaaATAGAACAGTAcgTACCAGGCATTGGAGGCgGTAGGAAATGAGGAGTGGCCTTATGTCTTATGGGTACAGACTTTTACTTTGgtATGATGAAAAAATTTC

**Figure 5C**

**Raw data source:** [**SRR36478033**](https://www.ncbi.nlm.nih.gov/sra/?term=SRR36478033)

**ReadID: 4e8c694e-2640-4af3-a23b-e78ea1524914**

AATCACTTAGGTAGTGCCTTCTATGGCATTTAATATGCTAATTATAAATGATTCTCGTACACTATGATTCAACTTAATTAGGCAAAAATTTTTAAACTTTAAAAATTGTGTTCTCACTTTTACACTGTTGGTGGGACTGTAAACTAGTTCAACCATTGTGGAAGTCAGTGTGGCGATTCCTCAGGGATCTAGAACTAGAAATACCATTTGACCCAGCCATCCCATTACTGGGTATATACCCAAATGAGTATAAATCATGCTGCTATAAAGACACATGCACACGTATGTTTATTGCGGCACTATTCACAATAGCAAAGACTTGGAACCAACCCAAATGTCCAACAATGATAGACTGGATTAAGAAAATGTGGCACATATACACCATGGAATACTATGCAGCCATAAAAAATGATGAGTTCATATCCTTTGTAGGGACATGGATGAAATTGGAAACCATCATTCTCAGTAAACTATCGCAAGAACAAAAAACCAAACACCGCATATTCTCACTCATAGGTGGGAATTGAACAATGAGATCACATGGACACAGGAAGGGGAATATCACACTCTGGGGACTGTGGTGGGGTCGGGGAAGGGGGGAGGGATAGCATTGGGAGATATACCTAATGCTAGATGACACATTAGTGGGTGCAGCGCACCAGCATGGCACATGTATACGGGCCCGATCCGAACAAACGACCCCAACACCCGTGCGTTTTATTCTGTCTTTCTGCCGATCCCCTAGCCCTCCCACACATAACCAGAGGGCAGCAATTCACGAATCCCAACTGCCGTCGGCTGTCCATCACTGTCCTTCACTATGGCTTTGATCCCAGGATGCAGATCGAGAAGCACCTGTCGGCACCGTACGCAGGGGCTCAAGATGCCCCTGTTCTCATTTCCGATCGCGACGATACAAGTCAGGTTCCAGCTGCCGCAGCAGCAGCAGTGCCCAGCACCACGAGTTCTGCACAAGGTCCCCCAGTAAAATGATATACATTGACACCAGTGAAGATGCGGCCGTCGCTAGAGAGCTGCGCTGGCGACGCTGTAGTCTTCAGAGATGGGGATGCTGTTGATTGTAGCCGTTGCTCTTTCAATGAGGGGTGGATTCTTCTTGAGACAAAGGCTTGGCCATGGTGGCAAGCTTAGCTCTGCTTATATAGGCCTCCCACCGTACACGCCTACCACTAGTGAACGCTGTCTGGAGGATGAAAAAAAAAAAAAAAAAAAAAAAAAAAAAAAAAAAAAAAAAATTGTGTTCTCAAGGTAATTAAATCCCACTTAAAATCATGTACAATGATTCTAACTTTTACTAACCTTTTTTTCTCCTGATTTTTCATAATCAGTGGGTTTTTGAAAATA
